# Engineering a self-regulating butyrate-producing consortium for diagnostics and therapy

**DOI:** 10.64898/2026.12.23.776386

**Authors:** Valeriia Kravchik, Nikita Sarvin, Mouna Habib, Yasmin Younis, Evgeniy Reznik, Tal Gefen, Naama Geva-Zatorsky, Ramez Daniel

## Abstract

Synthetic biology can distribute sensing, computation, and actuation across microbial consortia, reducing the metabolic burden imposed on single-cell living therapeutics. In open-loop consortia, however, therapeutic output remains strongly coupled to community dynamics: the delivered dose depends on strain abundance, declines when burdened producer cells are outcompeted, and may accumulate through basal expression even without induction. Here, we present a self-regulating, two-strain *Escherichia coli* consortium that closes a cross-strain negative-feedback loop around the secreted therapeutic, enabling the delivered molecule to regulate its own synthesis. A controller strain detects heme, an indicator of intestinal bleeding, and releases a quorum-sensing signal that activates production of butyrate, an anti-inflammatory metabolite depleted in inflammatory bowel disease, in a receiver strain. Engineering the receiver in probiotic *E. coli* Nissle 1917 required placing a seven-gene butyrate-biosynthesis pathway, supported by four genomic metabolic knockouts, under a single quorum-sensing promoter library and balancing the expression of individual enzymes to optimize production. Guided by kinetic modeling and validated *in vitro* by LC–MS against an open-loop control, the closed-loop consortium demonstrated three key advantages. First, at matched consortium compositions, it maintained uninduced butyrate concentrations at or below the 0.25 mM limit of quantification, compared with 1.1–2.5 mM leakage from the open-loop system. Second, whereas open-loop butyrate titers declined by up to 80% after 48 h, the closed-loop consortium remained functional for at least 72 h. Third, feedback drove earlier saturation and constrained induced production, reducing butyrate output by 6.3–7.3-fold at 48 h while maintaining the ON/OFF ratio, thereby limiting overproduction without sacrificing inducibility. These findings establish distributed negative feedback as a generalizable design principle for the autonomous regulation of diffusible outputs in biomedical and biotechnological microbial systems.

## Introduction

Synthetic gene circuits that place sensing, computation, and actuation inside a single cell become limited, as their complexity grows, by cellular burden, competition for shared transcriptional and translational resources, unintended interactions among genetic components, and reduced evolutionary stability [1, 2, 3]. The field is therefore moving from single-cell engineering toward multicellular systems, in which complex tasks are distributed among specialized populations dedicated to sensing, information processing, or actuation, improving modularity and lowering the load carried by each strain [4, 5, 6, 7, 8]. In living therapeutics, this division of labor is harnessed to engineer a consortium that detects an inflammatory biomarker and confines therapeutic release to the affected site. Typically, this is implemented in an open-loop architecture, where a sensing (sender) strain detects the biomarker and relays a quorum-sensing signal to a receiving (actuator) strain that produces the therapeutic. However, in an open-loop consortium, the therapeutic output is especially sensitive to community dynamics, because the behavior of a consortium depends on its composition, intercellular communication, and the relative growth of its members as much as on the circuits they carry [9, 10]. Three consequences follow, each of which constrains therapeutic efficacy and safety directly. First, a therapeutic circuit is defined as much by its uninduced baseline as by its induced response; in a replicating population, basal leakage is not a static offset but a continuous flux generated by every cell. Consequently, in the absence of a biomarker that represents disease, the consortium releases its product continuously–delivering the therapeutic at off-target sites and driving accumulation to a level determined by total cell density instead of disease state. Second, intercellular signal transmission between the members is bilinear: the sender strain synthesizes the signaling molecule and the receiver strain detects it, so the transmitted signal, including basal leakage from the sender strain, scales as the product of the two population densities, *N*_1_ × *N*_2_. Third, strain composition is inherently unstable. A biosynthetic pathway imposes a fitness cost borne by one member alone, allowing the unburdened partner to outgrow and dominate the population, causing therapeutic output to drift [3]. Because none of these perturbations is corrected internally, the resulting errors accumulate over the multi-day timescales across which a living therapeutic is expected to operate.

Inflammatory bowel disease (IBD), which comprises Crohn’s disease and ulcerative colitis, is a chronic relapsing inflammation of the gastrointestinal tract in which the gut microbiota loses functions that normally sustain the epithelium and regulate mucosal immunity [11, 12]. Engineered living therapeutics approach this functional loss as a systems control problem, deploying bacteria that act as autonomous theranostic nodes: they sense physiologically relevant disease markers, compute a response, and synthesize the depleted metabolite directly at the site of inflammation [13, 14, 15, 16, 17]. Among the depleted metabolites targeted by prior synthetic biology and metabolic engineering efforts [13, 14], butyrate stands out as a key therapeutic molecule for which both components of a living therapeutic already exist. Specifically, probiotic *E. coli* Nissle 1917 has been engineered to synthesize butyrate alongside a transcriptional sensor characterized in a derivative of the same producing strain [13]. However, this sensor drove only a fluorescent reporter, and coupling its output back to the biosynthetic pathway remained only a proposal. Similar feedback has since been closed within a single cell, using an intracellular sensor to place a single biosynthetic gene under the control of its own product [18]. Here, we close this loop across two strains for a therapeutic that must be secreted to act, where the delivered dose is governed by community dynamics instead of the circuit alone. A four-carbon short-chain fatty acid produced by microbial fermentation of dietary fiber, it is the major energy source of colonic epithelial cells and a central regulator of barrier integrity, mucosal immunity, and epithelial differentiation [19, 20]. Its concentration is high in the healthy colon, typically 10 to 30 mM, falls during active IBD, and returns toward healthy levels in remission [21], a depletion that tracks the loss of prominent producers such as *Roseburia hominis* and *Faecalibacterium prausnitzii* [22]. Therapeutic supplementation of butyrate is primarily a delivery problem and only secondarily a biosynthetic one: orally administered free butyrate is absorbed in the proximal gastrointestinal tract and reaches the distal colon inefficiently [23, 24, 25], making *in situ* synthesis at the inflamed mucosa a rational strategy [26]. Producing it locally, however, is metabolically expensive for the engineered strain, because the pathway draws on acetyl-CoA and reducing equivalents required for cellular growth; consequently, the producing strain is selected against within a mixed community, coupling metabolic burden directly to compositional instability.

Beyond the challenge of sustaining production, *in situ* butyrate delivery also requires strict dosage control, as its effects on epithelial and immune cells are highly dose-dependent and non-monotonic. In Caco-2 monolayers, 2 mM butyrate improves intestinal barrier function, whereas 8 mM reduces transepithelial electrical resistance [27], and butyrate has therefore been described as a “double-edged” metabolite whose beneficial effects are restricted to an appropriate concentration range [28]. This principle was recently demonstrated in an engineered yeast platform for IBD treatment, where among a panel of strains producing different amounts of butyrate, the strain with the second-highest production achieved the greatest therapeutic benefit [29]. Effective delivery therefore requires maintaining synthesis within a defined therapeutic window instead of maximizing it. Achieving this imposes three design requirements that are difficult to satisfy in an open-loop consortium. First, uninduced basal output must remain negligible relative to therapeutically active concentrations. Second, delivery must be sustained over multiple days of operation without collapsing from compositional drift. Third, the rate of synthesis must be set by the accumulated butyrate concentration instead of by pathway capacity.

We engineered a two-strain theranostic consortium that meets these three requirements by closing a negative feedback loop around the delivered therapeutic. As a clinically validated input, mucosal ulceration releases blood into the gut lumen, where fecal hemoglobin marks endoscopically active disease [30, 31] and its heme is detected by the bacterial regulator HrtR [32, 33]. In the open-loop configuration, a heme-responsive sender strain converts this input into the quorum-sensing signal 3OHC14:1-HSL (CHL), which activates a receiver strain–engineered in the probiotic *Escherichia coli* Nissle 1917 with a balanced seven-gene pathway and four genomic knockouts under the CHL-sensitive *P*_cin_ promoter–to synthesize butyrate. To close the loop, the controller strain–a sender cell that also senses extracellular butyrate–expresses a lactonase that degrades CHL, attenuating the intercellular signal as the product accumulates. While negative feedback has been used to shape single-cell circuit dynamics [34], regulate intracellular species [35], and control consortium composition or growth [36, 37, 38, 39], our design closes the loop directly on a secreted therapeutic across two strains. Through kinetic modeling and *in vitro* comparison against an open-loop control constructed from the same strains, we demonstrate that this consortium satisfies all three requirements, maintaining self-regulated butyrate synthesis even as community composition shifts.

## Results

Forcing a single cell to carry both a heavy biosynthetic pathway and a complex regulatory circuit exhausts its expression budget. While distributing these functions across a two-strain consortium relieves this burden [7, 9] (Fig. 1a), it sacrifices autonomous control. An open-loop producer synthesizes at maximum capacity, insensitive to environmental requirements (Fig. 1b). Writing *B* for the butyrate concentration, the dynamics of such an unregulated receiver are governed by a constant synthesis rate opposed by degradation and dilution, 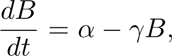 where *α* and *γ* are the production and removal rates. The steady-state concentration stabilizes at *α/γ*, an operating point dictated entirely by intrinsic kinetics and not the environmental demand. For butyrate, this lack of feedback is particularly consequential: because its therapeutic and toxic concentrations are separated by less than an order of magnitude [27, 40], production must be actively limited.

**Figure 1:**
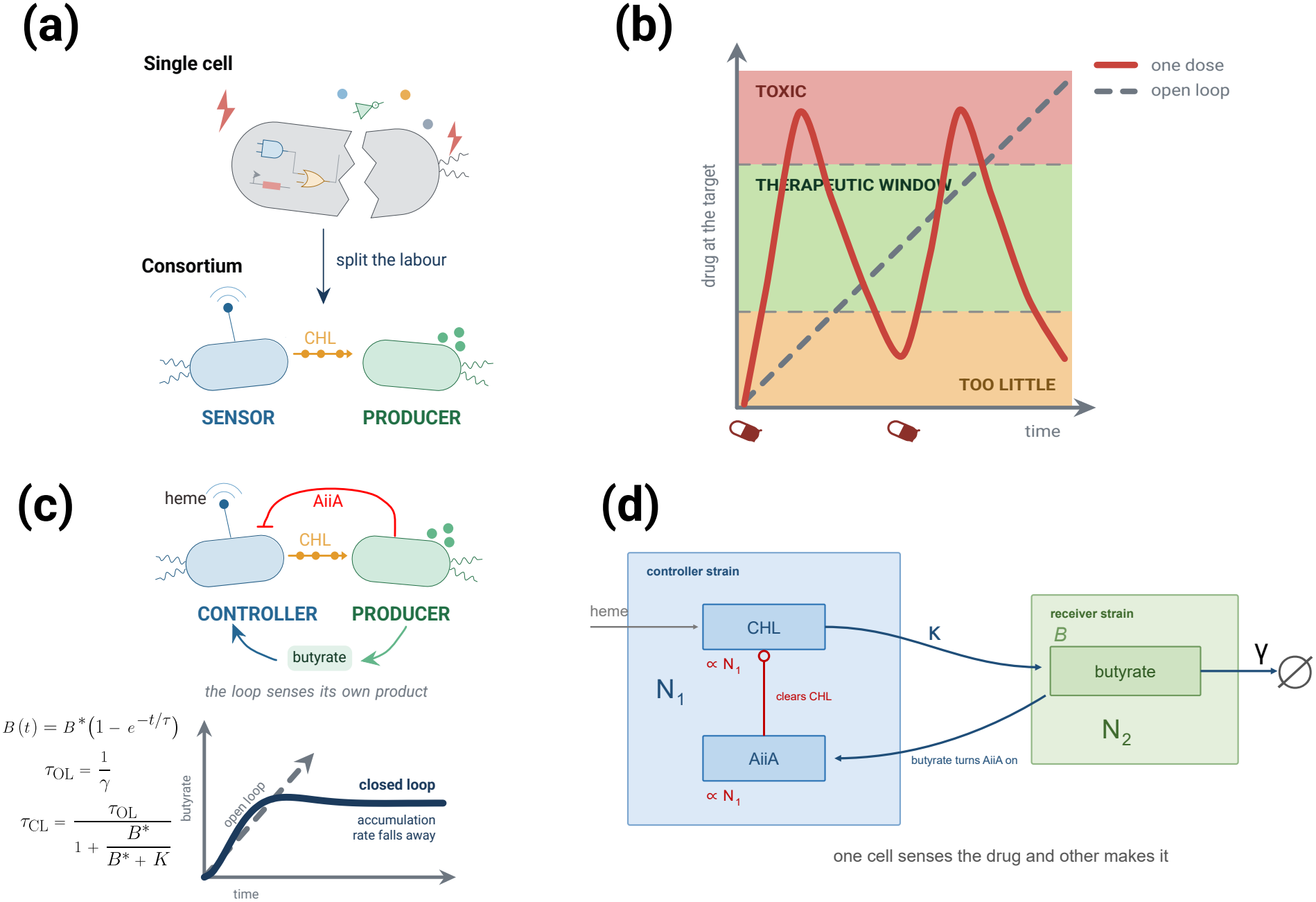
Conceptual framework for closed-loop butyrate delivery by a two-strain consortium. **(a)** Division of labor. A single chassis carrying both the sensing module and the butyrate pathway is limited by metabolic burden; the two functions are separated into a sensor strain and a receiver strain, coupled by the diffusible signal CHL. **(b)** Dosing problem. Drug concentration at the target for a single bolus (red) and for an open-loop receiver (gray, dashed), relative to the therapeutic window (green). **(c)** Closed-loop architecture. Butyrate made by the receiver is sensed by the controller, which degrades its own output signal. Below, the accumulation profiles for the open loop (dashed) and the closed loop (solid), with the time constants that separate them: feedback multiplies the removal rate, so in the reduced model *τ*_CL_ = *τ*_OL_*/*(1 + *B*^∗^*/*(*B*^∗^ + *K*)). Because the threshold shifts inversely with controller density, *K/N*_1_, the acceleration is set by the composition, 1 + *N*_1_*B*^∗^*/*(*N*_1_*B*^∗^ + *K*). *B*^∗^ is steady-state butyrate concentration. **(d)** The same loop as a reaction scheme. The controller (*N*_1_) makes the CHL signal in response to the biomarker and, through the butyrate sensor, the AiiA lactonase that clears CHL; the receiver (*N*_2_) reads the input through *P*_cin_ and makes butyrate (*B*). Signal and enzyme are both made by the controller, so each is proportional to *N*_1_ (red). All panels are schematic; no measured data are shown.

To address this, we engineered a closed-loop consortium where the product dictates its own synthesis (Fig. 1c) by distributing a negative feedback loop across the two strains (Fig. 1d). In a single-strain system, negative feedback introduces a repressive term that scales production, *α* → *α/*(1 + *B/K*), where *K* is the threshold concentration yielding half-maximal synthesis, progressively attenuating synthesis as output exceeds *K*. However, distributing this architecture across a consortium inherently couples system kinetics to population dynamics. In our design, controller cells (density *N*_1_) synthesize the activating CHL signal and, upon sensing butyrate, produce AiiA lactonase to degrade it. Receiver cells (density *N*_2_) process this signal to synthesize butyrate (*B*). In an open-loop system, total production depends on both populations, *α* = *κN*_1_*N*_2_. This makes the system highly vulnerable to population drift, because any change in the density of either strain directly alters the final steady-state output [41, 42, 6, 10].

To decouple product accumulation from inter-strain competition, the distributed feedback loop restructures the circuit’s transfer function. A larger controller population yields more lactonase, withdrawing the activating drive at a lower butyrate level and shifting the suppression threshold inversely with controller density: *K* → *K/N*_1_. The closed-loop consortium is thus defined by the differential equation 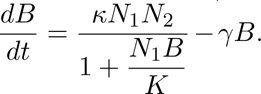 Consequently, controller density (*N*_1_) concurrently modulates both supply capacity and the suppression threshold (Fig. 1d). At steady state, these dependencies algebraically cancel: while open-loop output scales with the product of both densities, the closed-loop steady state depends on receiver density alone. In the model this isolates output from the controller strain. The derivation, its kinetics, its dynamic-range characteristics, and its agreement with the complete enzymatic treatment of the same loop are given in Supplementary Section S1 and Supplementary Figs. S1, S2 and S3.

Negative feedback also governs the response time and the uninduced basal output. Linearizing the closed-loop balance around the steady state *B*^∗^ shows that feedback increases the effective removal rate, shortening the time constant from *τ*_OL_ = 1*/γ* to *τ*_CL_ = *τ*_OL_*/*[1 + *B*^∗^*/*(*B*^∗^ + *K*)]. Because the suppression threshold scales inversely with controller density (*N*_1_), the corresponding acceleration factor for the consortium is 1 + *N*_1_*B*^∗^*/*(*N*_1_*B*^∗^ + *K*), set by culture composition (Fig. 1c). The same steady-state balance determines the uninduced baseline. In the open-loop system, a residual synthesis rate *α*_0_ accumulates to *α*_0_*/γ*, scaling linearly with both the basal leak rate and the density of leaking cells; under negative feedback, this baseline drops to 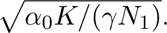 Basal suppression therefore strengthens with both the leak rate and controller density: it is negligible when the uninduced level is already well below *K/N*_1_, and strongest when high basal flux would otherwise accumulate linearly.

To physically realize this distributed control system, we first needed to construct and characterize the receiver module in isolation. We developed a first-generation receiver, BP Gen-1 (NOM006), in the probiotic chassis *E. coli* Nissle 1917 to establish the baseline metabolic cost of a complete heterologous butyrate pathway and to locate the optimal operating point for such a strain. The biosynthetic route we installed comprises seven genes (Fig. 2a) and converts acetyl-CoA to butyrate via the sequence AtoB → Hbd → Crt → Ter → AtoDA. This includes the four-gene AtoDAEB operon, which Nissle carries natively and which supplies both the thiolase AtoB and the terminal CoA-transferase AtoDA. To complete the pathway, we introduced three genes heterologously: Hbd (3-hydroxybutyryl-CoA dehydrogenase) and Crt (crotonase) from *Clostridium acetobutylicum*, alongside Ter (trans-2-enoyl-CoA reductase) from *Treponema denticola*. Crucially, we selected Ter to carry the crotonyl-CoA reduction step because this single NADH-dependent enzyme drives the reaction irreversibly. It requires no flavoprotein partner and is insensitive to oxygen, ensuring the pathway keeps running through the aerobic-to-anaerobic transition it will inevitably meet in the gut [13].

**Figure 2:**
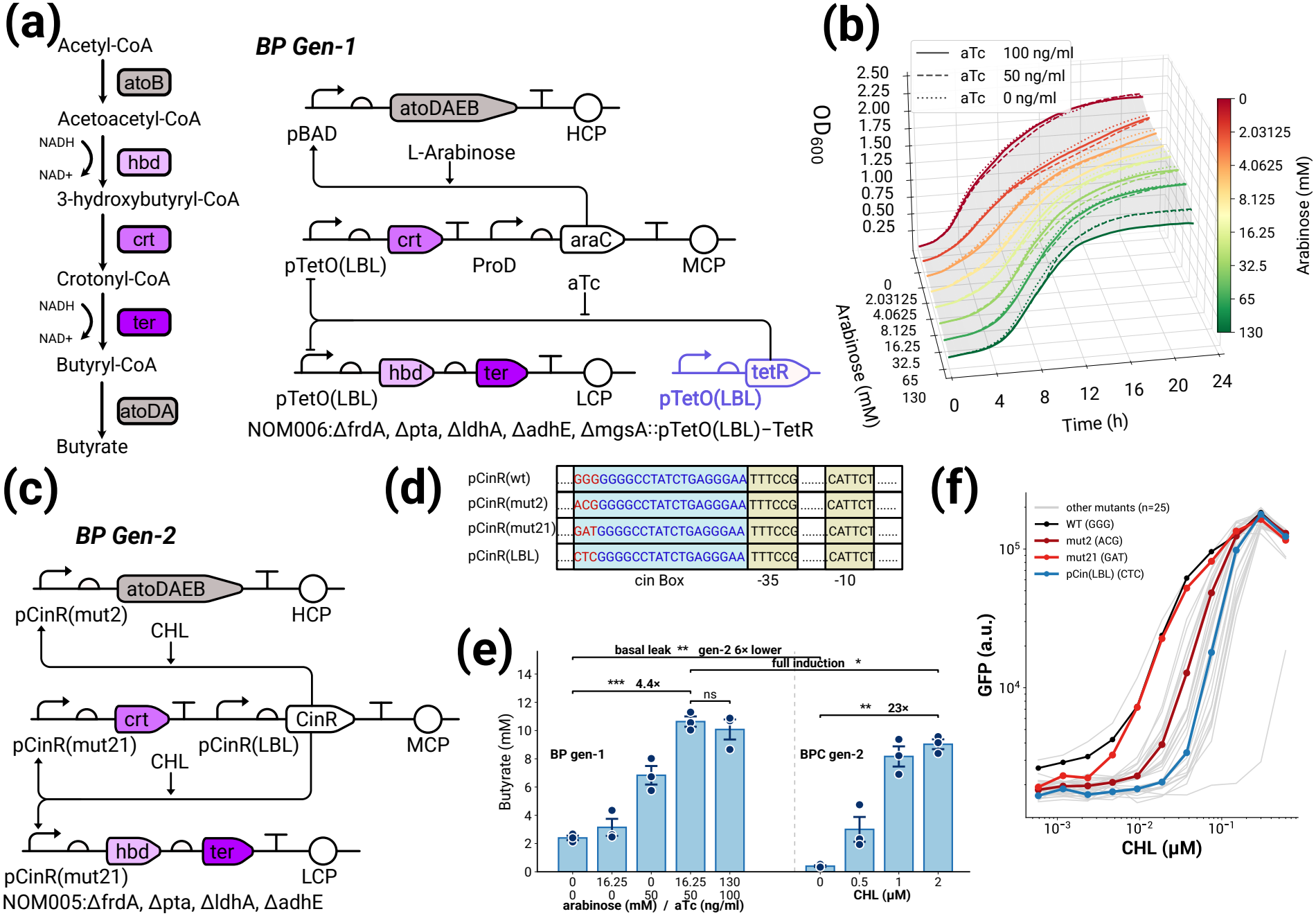
Design and butyrate output of two generations of the receiver strain. **(a)** BP Gen-1 (NOM006) pathway and circuit. Acetyl-CoA is converted to butyrate by AtoB, Hbd, Crt, Ter and AtoDA; Hbd and Crt (*C. acetobutylicum*) and Ter (*T. denticola*) are heterologous. Genome: ΔFrdA, ΔLdhA, ΔAdhE, ΔPta, ΔMgsA::pTetO(LBL)–TetR. The three transcription units are carried on high-, medium- and low-copy plasmids (HCP/MCP/LCP) and are induced by L-arabinose (pBAD) and aTc (pTetO). **(b)** Growth across the induction plane. OD_600_ over 24 h at eight arabinose concentrations (0–130 mM) and three aTc concentrations (0, 50, 100 ng mL^−1^), in 2% glycerol. **(c)** BP Gen-2 (NOM005) circuit. Pathway and copy-number layout as in (a); the control layer is driven by the single input CHL through CinR. **(d)** pCin promoter library. Wild-type and three mutant *cin*-box sequences, with the −35 and −10 elements indicated. **(e)** Endpoint butyrate by LC–MS. Gen-1 at 24 h across the arabinose/aTc factorial (left) and Gen-2 at 23 h across CHL (right). Bars are mean ± SEM with individual replicates overlaid, *n* = 3; ^∗^*p <* 0.05, ^∗∗^*p <* 0.01, ^∗∗∗^*p <* 0.001, ns not significant (Welch *t*-test). **(f)** CHL dose–response of the full pCin library on a low-copy GFP reporter, 29 variants over twelve CHL doses. Gray, the 25 variants not deployed; colored, the wild-type *cin* box and the three variants carried by BP Gen-2.

To maximize carbon flux through this pathway and ensure stable genetic regulation, we systematically engineered the wild-type *E. coli* Nissle 1917 chassis (EcN). First, we used the CRISPR/Cas9 strategy of Bai and Mansell [13] to delete four competing fermentation routes, one round at a time: ΔFrdA closes the succinate branch and yields NOM001, then ΔLdhA the lactate branch, ΔAdhE the ethanol branch, and ΔPta the phosphotransacetylase route to acetate. This four-knockout strain, designated NOM005, isolates butyrate as the dominant fermentative outlet; the colony-PCR screen of all five genome edits is shown in Supplementary Fig. S31. To accommodate the specific regulatory needs of our first-generation receiver, we further engineered NOM005 by integrating the TetR regulator into the genome at the methylglyoxal-synthase locus (ΔMgsA::pTetO(LBL)–TetR) to yield the final BP Gen-1 chassis, NOM006. This knock-in places TetR under negative autoregulation to stabilize the repressor pool against variations in copy-number and growth rate, so that the aTc input acts on a predictable amount of TetR.

To balance enzyme stoichiometry in place of indiscriminately maximizing single steps, we distributed the pathway across three plasmids with varying copy numbers. The high-copy plasmid carried the AtoDAEB operon under the L-arabinose-inducible pBAD promoter (AraC), while the medium- and low-copy plasmids carried Crt and Hbd–Ter, respectively, both under the aTc-inducible pTetO(LBL) promoter (TetR). While commanding BP Gen-1 with two independent inducers is too complex for an autonomous consortium, it made this first-generation strain an ideal diagnostic platform to map the system’s control surface.

By mapping growth across this two-dimensional induction plane, we quantified the metabolic cost of the pathway (Fig. 2b). These assays were performed in 2% glycerol, chosen as the carbon source to help relieve the intense NADH demand imposed by the enzymes. We found that growth is highest at low-to-intermediate arabinose and falls away as induction is pushed further, collapsing at the highest levels (Supplementary Fig. S4). Crucially, this indicates that the metabolic burden follows the intensity with which the pathway is driven; carrying the heterologous genes is by itself inexpensive. Guided by this dynamic, we deliberately selected a sub-maximal operating point (16.25 mM arabinose and 50 ng mL^−1^ aTc) that sits at the growth optimum of the landscape but safely below the toxicity threshold.

Ultimately, BP Gen-1 (NOM006) successfully established the pathway’s capacity, but it also highlighted two critical requirements for a consortium-ready receiver: tighter basal control and the need for a biologically synthesizable trigger in place of exogenous chemical inducers.

We therefore engineered BP Gen-2, the receiver strain used for the rest of this work. Because the redesign relies on a different input, we reverted to the base four-knockout NOM005 chassis, the genomic TetR knock-in being no longer required; the pathway and its distribution across the high-, medium- and low-copy plasmids are unchanged, and only the control layer differs (Fig. 2c). Two orthogonal inducers are replaced by one, the acyl-homoserine lactone 3OHC14:1-HSL (CHL), and two regulators by one, the LuxR-family activator CinR, whose CinR–CHL complex activates synthetic *P*_cin_ promoters through the *cin* box that serves as its operator (Fig. 2d). The circuit is therefore four transcription units on one activator, one of them CinR itself, which places the regulator under positive autoregulation. Because CHL diffuses freely, a partner cell can supply it through the synthase CinI: Gen-2 carries no inducer input of its own, and its only input is the one its partner makes.

Driving four units from one activator required the promoters themselves to carry the stoichiometry that two inducers had carried in Gen-1. We drew the three variants from a *P*_cin_ library previously developed by our group [43], made by mutating the three bases flanking the *cin* box (Supplementary Table S1) and characterized here on a low-copy GFP reporter across twelve CHL doses (Fig. 2f; Supplementary Fig. S5 and Supplementary Tables S1 and S3). Across the library those three bases move the threshold *K*_eff_ over an 18-fold range, from 0.050 to 0.883 *µ*M, and the steepness *n* from 1.63 to 4.15, while leaving the basal leak near 1% throughout, which is what lets a hierarchy be built without reintroducing the leak that limited Gen-1. The deployed variants sit at separated points on that surface: mut21 (GAT) is the most sensitive (*K*_eff_ = 0.05 *µ*M, *n* = 1.9) and drives Crt and Hbd–Ter; mut2 (ACG) is the steeper of the two output promoters (0.10 *µ*M, *n* = 2.6) and drives AtoDAEB, replacing the graded *p*_BAD_ control with a near-digital switch; and the latest-switching and steepest variant, *P*_cin_(LBL) (CTC; 0.13 *µ*M, *n* = 3.5), drives CinR. Supplementary Section S2 attributes the library’s dynamic range to three mechanisms: operator affinity (Supplementary Fig. S5 and Table S3), transcription-factor titration by decoy *cin* boxes (Supplementary Fig. S7), and the autoregulatory feedback at the CinR node (Supplementary Fig. S8).

Comparing the two generations at their respective operating points confirmed the necessity of this redesign (Fig. 2e; Supplementary Fig. S9). Endpoint titers for Gen-1 demonstrated that its operating point optimally balances yield with cellular health (Fig. 2e, left). In a 2 × 2 factorial assay at 24 h, the strain produced 2.40 ± 0.16, 3.14 ± 0.60, 6.83 ± 0.66, and 10.63 ± 0.37 mM of butyrate for the uninduced, arabinose-only, aTc-only, and fully induced conditions, respectively. A two-way ANOVA revealed that aTc induction drives the primary effect (*F* = 148.9, *p* = 1.9 × 10^−6^), while arabinose plays a smaller main role (*F* = 21.7, *p* = 1.6 × 10^−3^) with a significant interaction between the two (*p* = 0.014; the full statistics are in Supplementary Table S4). In fact, arabinose alone is statistically indistinguishable from the uninduced baseline (*p* = 0.34), whereas aTc alone already achieves 64% of the maximum output. Pushing both inputs to their absolute maximums (130 mM arabinose and 100 ng mL^−1^ aTc) yielded no additional benefit (10.08 vs. 10.63 mM, *p* = 0.54). Conversely, reducing arabinose from 130 to 16.25 mM significantly improved culture viability, yielding a 46% mean increase in OD. This lower arabinose concentration outperformed the maximal dose across all twelve tested aTc levels (*p* = 3.2×10^−10^). This confirms that over-induction incurs a severe biomass penalty, and preserving biomass is strictly required to maximize total butyrate output.

For Gen-2, instead of a binary ON/OFF state, CHL induction yields a continuously graded butyrate response: 0.40 ± 0.06, 3.00 ± 0.88, 8.17 ± 0.72, and 9.03 ± 0.35 mM at 0, 0.5, 1, and 2 *µ*M of CHL, respectively (Fig. 2e, right). A direct comparison between the two generations highlights the success of the consolidation: basal titer dropped sixfold from 2.40 to 0.40 mM (*p* = 0.0026), expanding the ON/OFF dynamic window from 4.4× to 22.7×. Crucially, eliminating this baseline leak did not sacrifice peak capacity: compared at a matched 24 h endpoint, Gen-1 and Gen-2 reached 10.63 and 9.61 mM, with no detectable difference between them (*p* = 0.16).

Finally, total butyrate yield depends on when the inducer is added. Inducing at OD_600_ 0.1 instead of at mid-log phase (OD_600_ 0.6–0.8) leaves the culture at a lower optical density at the end of the run, and nonetheless at roughly twice the butyrate: titers are level at a day, 9.61±0.46 against 9.03 ± 0.35 mM, and by 44–48 h reach 18.85 ± 0.54 mM in the early-induction cultures while holding at 9.71 ± 0.38 mM in the later-induction ones (Supplementary Figs. S10 and S11; Supplementary Section S3). Consequently, we adopted immediate induction for all subsequent consortium experiments, establishing the baseline against which the feedback dynamics should be evaluated.

Despite these optimizations, running the pathway remains metabolically expensive (Supplementary Fig. S4). Proteomic profiling of the activated Gen-2 strain against an empty-plasmid control (Supplementary Table S2) shifted 321 of the 1,580 testable protein groups, 228 down and 93 up (Fig. 3a). The pathway enzymes and CinR are detected essentially only in the activated strain, so the shift tracks circuit expression and not plasmid maintenance (Fig. 3b). From here follows a re-routing of carbon, with steps of the TCA cycle and *de novo* fatty-acid synthesis falling. Arginine biosynthesis and the arginine-binding protein ArtJ are induced – the arginine-dependent acid resistance system is the one that protects *E. coli* against weak organic acids, butyrate among them [44, 45] – alongside the envelope-stress proteins PspA [46, 47] and BhsA [48]. Flagellar assembly collapses while CsgD rises and the type-1 fimbrial operon appears only in the activated strain (Fig. 3c), the two halves of a switch that is inversely coordinated in *E. coli* [49, 50, 51]. This burden is what a division of labor is designed to absorb, and the reason for offloading sensing and regulation onto a separate controller cell that carries no part of the pathway (full analysis in Supplementary Sections S2 and S3). We built that cell from two sensors, one for each of its inputs.

**Figure 3:**
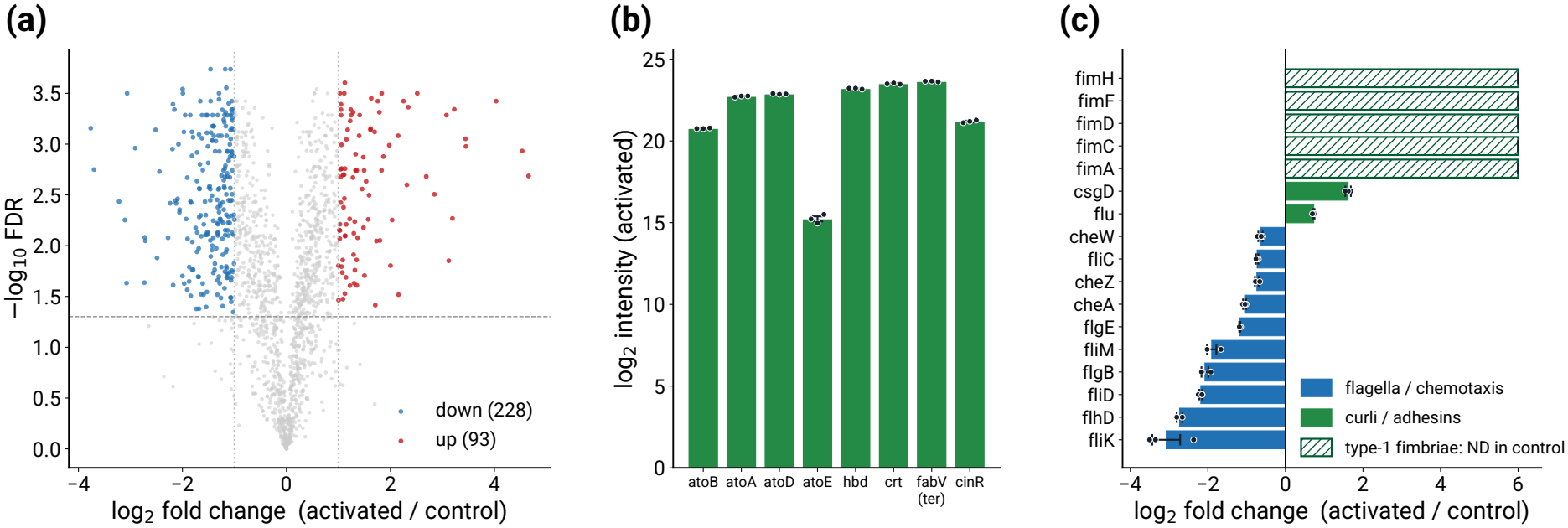
Proteomic burden of the activated receiver. **(a)** Proteome of the activated second-generation receiver against an empty-plasmid control (DIA-MS, *n* = 3; Welch *t*-test, Benjamini–Hochberg FDR). Red, increased in the activated strain (93); blue, decreased (228); gray, unchanged. Dashed line, FDR = 0.05; dotted lines, twofold change. **(b)** Butyrate-pathway enzymes and CinR by log_2_ intensity in the activated strain; each is absent or detected in at most one of three replicates of the control. Bars are the mean of the three replicates, points the replicates themselves, error bars the SEM. **(c)** Motility-to-sessility shift, as log_2_ fold change of activated versus control. Points are each activated replicate compared with the control mean. Error bars are the SEM of the fold change, which carries the spread of the activated and the control replicates together. Flagellar proteins and the chemotaxis proteins CheA, CheW and CheZ (blue) decrease; the curli regulator CsgD and the adhesins (green) increase. The type-1 fimbrial subunits (open, hatched) are absent from all three control replicates and present in the activated strain; their bars run to the axis limit.

The first of them reads heme, through a naturally occurring single-component sensing module. The transcriptional repressor HrtR binds the hrtO operator and holds *pL*(*hrtO*) in the OFF state. Binding of intracellular heme induces a conformational change in HrtR that inactivates its repressive function, derepressing transcription and switching the promoter to the ON state [32, 33]. Heme reaches the cytoplasm through the heterologous transporter ChuA, constitutively expressed from pJ23107, so the output follows the heme the cell takes up (Fig. 4a). Over 24 h the sensor responds from sub-micromolar to micromolar heme, with growth unchanged over that range (Fig. 4c; growth and GFP/OD kinetics in Supplementary Figs. S20 and S21).

**Figure 4:**
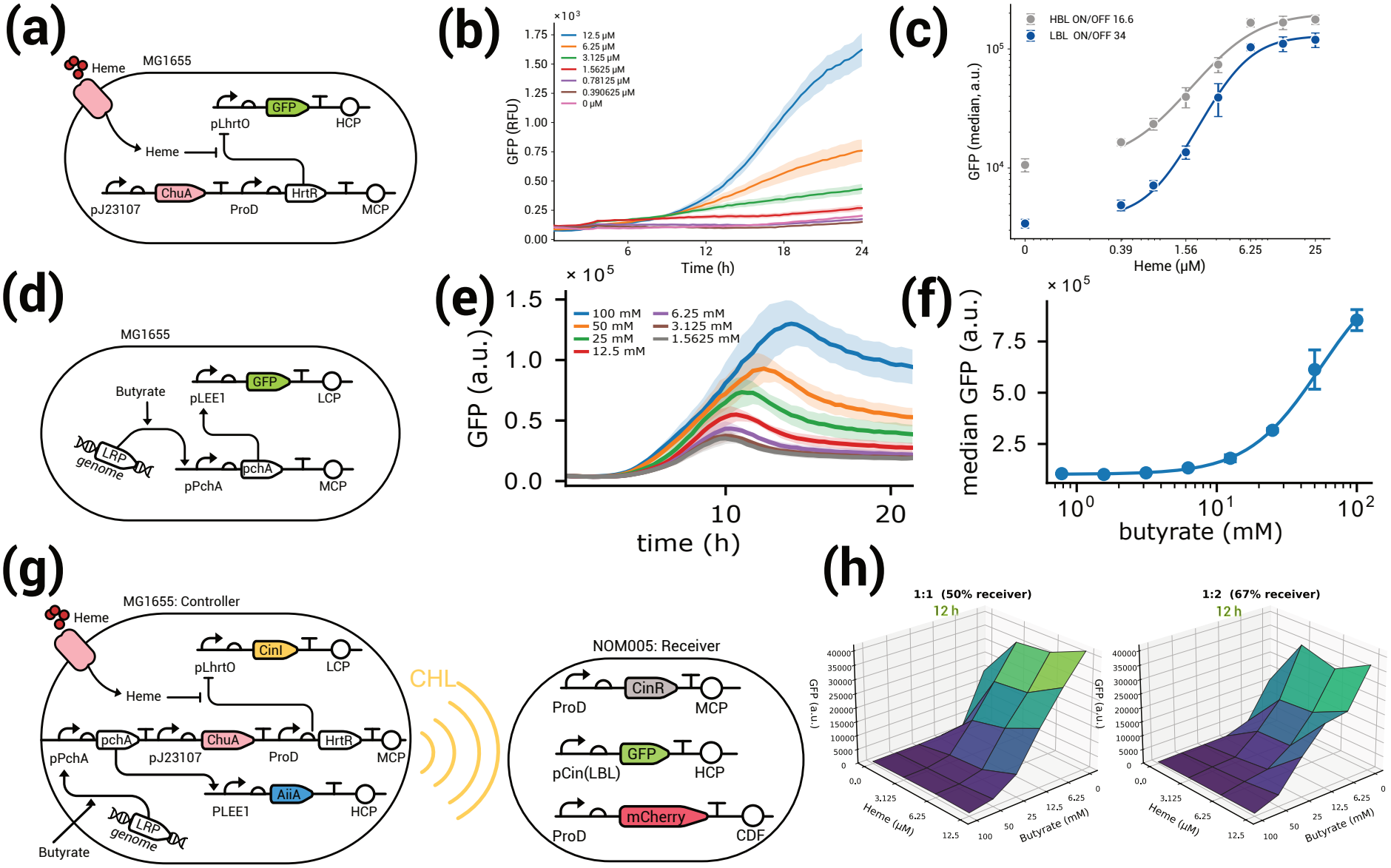
The two sensors the controller is built from, and the assembled consortium circuit with the controller. **(a)** Heme sensor circuit in MG1655. ChuA (pJ23107) imports heme and HrtR (ProD, MCP) represses *pL*(*hrtO*); heme binding derepresses GFP expression (HCP). **(b)** Dynamic time-response of the low-basal (LBL) sensor. GFP (RFU) recorded at 20-min intervals over 24 h at six heme concentrations (0.39–12.5 *µ*M) and 0 *µ*M. **(c)** Steady-state dose–response by flow cytometry. Median GFP for the high-basal (HBL) and low-basal (LBL) designs, fitted with the Hill equation. **(d)** Butyrate sensor circuit in MG1655. Butyrate-bound Lrp activates *P*_PchA_ to express PchA, which activates *P*_LEE1_: detection runs through two transcriptional steps and no repressor. **(e)** The same relay by plate reader, GFP against time at seven butyrate concentrations, 100 down to 1.5625 mM, for the medium-copy design. Lines are the mean over three colonies with an SEM band, and the series is ordered in dose at every time past 7 h. **(f)** Dose–response by flow cytometry at 4 h, median GFP over eight concentrations, 100 down to 0.78 mM. The response spans 8.1× across the series and has not saturated at the top of it, so its half-maximal concentration lies above 100 mM. Points are mean ± SEM over three colonies. **(g)** The consortium circuit with the controller. The controller reads heme through *pL*(*hrtO*) to make CHL, and reads butyrate through the Lrp relay to make AiiA, which clears that CHL; the receiver reads CHL through CinR/*P*_cin_ and makes the butyrate the controller senses. The sender differs only by the butyrate → AiiA branch. **(h)** Receiver GFP by flow cytometry over heme and butyrate together, at 12 h, at controller:receiver 1:1 and 1:2 on one shared scale; the 2:1 seeding is in Supplementary Fig. S12 and the other timepoints in Supplementary Figs. S17–S19. Both axes are 2-fold dose series, so each is linear in doublings and its ticks carry the concentrations; the zero well sits one doubling below the lowest dose. Panel B is four independent colonies; panel C is three wells of a single acquisition, with bars showing the standard deviation across those wells. The remaining data panels are *n* = 3 biological replicates, with error bars showing the SEM. Only functional transcription units are drawn; each strain additionally carries an empty plasmid, so that both carry four plasmids in total.

However, much of the dynamic range in our initial sensor design was compromised by high basal expression. To resolve this, we adopted the low-basal-leak (LBL) architecture of Mimee et al. [15], in which the RBS3 ribosome-binding site placed upstream of HrtR raises the repressor pool and keeps *pL*(*hrtO*) in the OFF state in the absence of heme. By adjusting this LBL design for our system and testing the single-cell response, we validated a substantial reduction in basal leakage, reproducing the same trajectory of improvement previously seen in our receiver strain optimization (Fig. 4c). In this refined design, basal fluorescence dropped threefold and the fitted basal fraction fell from 5.6 to 2.9% of maximal expression, driving the fitted dynamic range 1*/β* from 18× up to 34× (Supplementary Table S3). The half-maximal response stayed at the same external heme concentration, 4.3 ± 1.1 *µ*M for the high-basal and 4.7 ± 0.8 *µ*M for the low-basal design. Heme recognition was therefore unchanged, and the gain in dynamic range came from the reduction in basal expression. While the initial high-basal design exhibited problematic saturation and signal inversion above 3.125 *µ*M (Supplementary Fig. S21), the optimized low-basal variant maintains a smooth, monotonic response curve suitable for the controller node.

We next constructed the second part of the controller strain, the branch that closes the feedback loop. The butyrate sensor drives the expression of the AiiA lactonase, which degrades the CHL signal the cell produces. It derives from the native *E. coli* Lrp regulator [13]. Specifically, butyrate-bound Lrp activates *P*_PchA_ to express PchA, which subsequently activates *P*_LEE1_. Consequently, butyrate detection operates through a two-step transcriptional relay with no repressor (Fig. 4d), and in the controller that relay terminates in AiiA expression in place of the fluorescent reporter used to characterize it (Fig. 4g). Characterized with GFP instead of AiiA, this relay responds across the millimolar range in both bulk culture and single cells without saturating (Fig. 4e,f; growth and GFP/OD_600_ in Supplementary Fig. S22). Because the response never saturates at 4 h, its half-maximal concentration lies above 100 mM, the top of the tested series (Supplementary Table S5 and Supplementary Fig. S23), and so far above the butyrate titers achieved by the consortium that this branch functions as a continuously graded input and never a binary switch over the operational range. Crucially, the performance of this relay dictated our choice of chassis. Under matched conditions, the *P*_PchA_/*P*_LEE1_ cascade yielded only a 1.7-fold induction in *E. coli* Nissle 1917, compared to 2.8- and 5.0-fold configurations in MG1655. Because a feedback branch compressed to 1.7-fold cannot effectively modulate the system, we deployed the entire control layer in MG1655 while retaining the probiotic Nissle 1917 for the receiver–a division of labor that also meant a division of chassis (Supplementary Fig. S24). The two branches then meet in one strain, and with the receiver they complete the consortium circuit (Fig. 4g).

These two regulatory branches establish the primary inputs for our mathematical model (Supplementary Section S1). The heme branch determines the rate of CHL synthesis, setting the activation drive on the receiver. Conversely, the butyrate branch dictates how steeply the lactonase pool rises with sensed butyrate, governing the strength of the negative feedback. To balance the two branches against one another, we modulated plasmid copy numbers. AiiA was placed on a high-copy plasmid to compensate for the weaker transcriptional output of the butyrate branch and to ensure sufficient lactonase to clear the CHL pool. Conversely, CinI was placed on a low-copy plasmid because the heme branch is kinetically faster and stronger.

Titrating exogenous butyrate against the assembled consortium, the receiver reporting through GFP in place of the pathway, confirmed the intended feedback functionality (Fig. 4h): as butyrate concentrations increase, receiver output attenuates at both seeding ratios and at every heme concentration (the third seeding ratio, 2:1, behaves the same way and is given in Supplementary Fig. S12). Furthermore, driving both controller inputs simultaneously successfully decoupled their effects. Across a comprehensive heme × butyrate grid, receiver GFP saturated along the heme axis well below the maximum tested concentration, yet fell along the butyrate axis at every heme level and seeding ratio through 24 h, monotonically from 50 mM downward; the top two doses, 100 and 50 mM, are indistinguishable at the floor of the response. Thus, the heme input functions as a near-binary switch, while the butyrate input provides continuously graded suppression across its entire range (Supplementary Figs. S13–S19); the heme series of the circuit with the sender saturates in the same way (Supplementary Fig. S25).

Flow cytometry shows the composition is dynamic. Seeded at 1:1, the receiver fraction falls to about 10% within a day, identically across the extremes of the heme × butyrate grid – drive ON or OFF, butyrate saturating or absent. Over 48 h the receiver’s forward and side scatter rise while the controller’s hold; both strains carry four plasmids, so the asymmetry follows expression, with plasmid maintenance playing no part. The controller modulates the receiver throughout (Supplementary Figs. S26–S29). Open loop, output is proportional to the receiver density and rises with the controller’s until the promoter saturates, a dependence measured directly in a two-strain reporter consortium built on a different quorum-sensing pair (Supplementary Fig. S30). Closed loop the controller makes both the CHL and the lactonase that clears it (Supplementary Section S1).

In the final system the receiver carries the butyrate pathway in place of GFP and is again the Gen-2 receiver. Two consortium designs were tested, differing by the butyrate → AiiA branch alone. In the open-loop configuration the sender senses heme and makes CHL, and the receiver senses that CHL and makes butyrate (Fig. 5a). Butyrate accumulates at a near-constant mean rate over the first 48 h, at rates that rise with the seeded receiver fraction and reach 0.203 ± 0.014 mM h^−1^ at a 1:2 sender-to-receiver ratio under heme induction (Fig. 5b).

**Figure 5:**
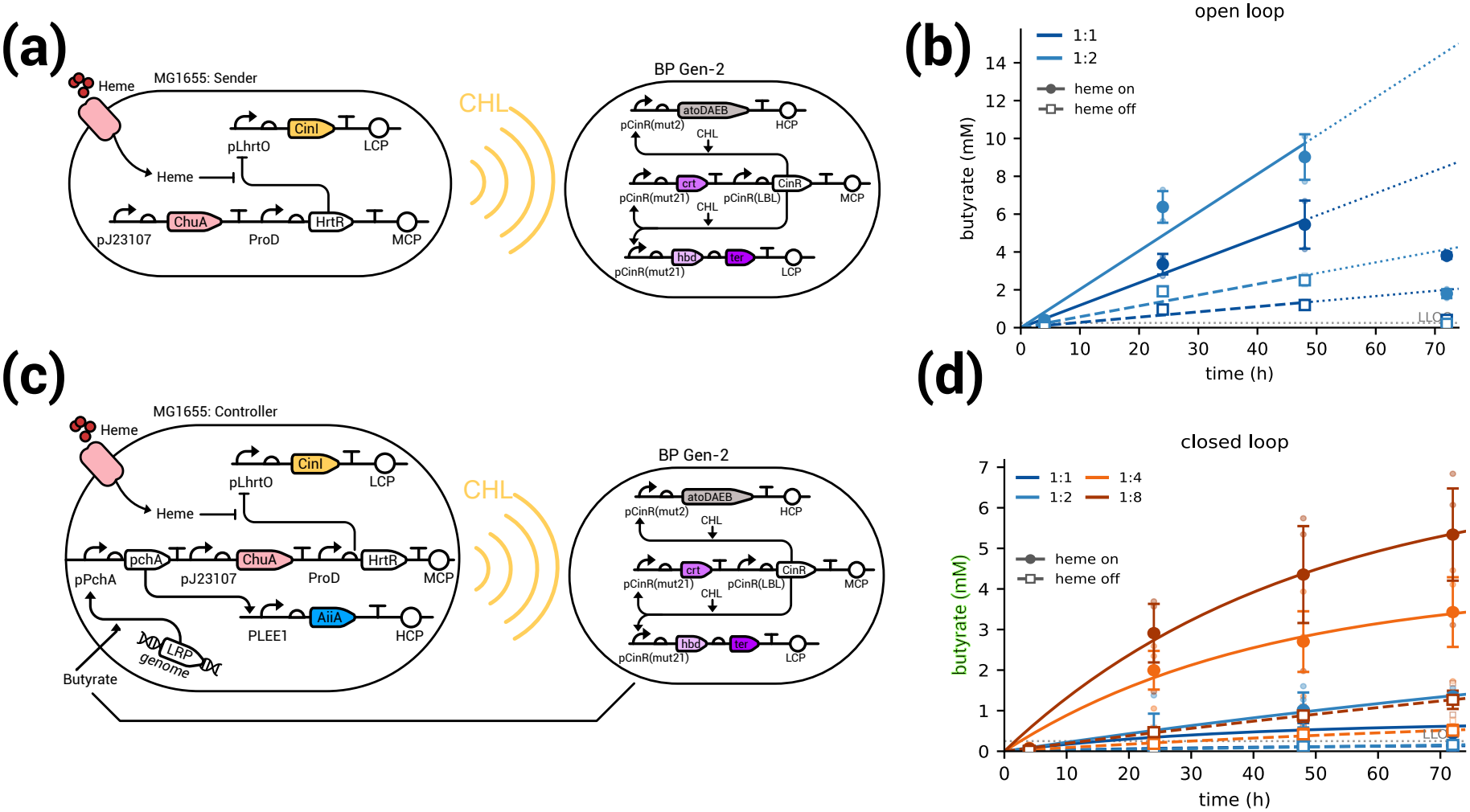
Butyrate accumulation in the open-loop and closed-loop consortia across sensor states. In both architectures the receiver carries the complete butyrate pathway. **(a)** Open-loop architecture: the sender detects heme via *pL*(*hrtO*) to synthesize the CHL signal, which subsequently drives butyrate production in the receiver via the CinR/*P*_cin_ cascade. **(b)** Butyrate accumulation in the open-loop consortium at 1:1 and 1:2 sender-to-receiver seeding ratios. **(c)** Closed-loop architecture, incorporating the butyrate-responsive AiiA lactonase feedback branch into the controller strain. **(d)** Butyrate accumulation in the closed-loop consortium across four seeding ratios. Each architecture is drawn with the form its kinetics predict: the open loop in (b) with the line *B* = *p t*, so *p* is the mean accumulation rate over the fitted window, and the closed loop in (d) with the saturating form *B*(*t*) = *B*^∗^(1 − *e*^−^*^t/τ^*) of Supplementary Section S1, in which the feedback acts through *τ*. Every condition was fitted to both forms and Supplementary Table S6 reports both, with *B*^∗^ and *τ* and their standard errors entered only where the data determine them. Fits are restricted to contiguous experimental blocks (up to 48 h for the open-loop and 1:1/1:2 closed-loop conditions, and up to 72 h for the 1:4/1:8 closed-loop conditions); extrapolation beyond the fitted window is dotted. Solid and open symbols represent induced (12.5 *µ*M) and uninduced (0 *µ*M) heme conditions, respectively. Symbols are the mean over colonies with the individual colony readings shown faintly behind; error bars are the SEM across colonies; the titers quoted in the text and in Supplementary Table S6 are medians. Data represent *n* = 3 independent colonies per condition, except for the closed-loop 1:1 condition (*n* = 2). For the closed-loop 1:2 condition the three readings at each timepoint are drawn from four colonies and are not tracked across timepoints, so no individual colony trajectory is shown. The horizontal dotted line denotes the LC–MS limit of quantification (LOQ, 0.25 mM). Every condition is fitted to both forms; Supplementary Table S6 gives the parameters. Butyrate quantified by LC–MS.

In the closed-loop configuration the receiver’s butyrate returns to the controller, where it drives AiiA and clears the CHL that carries the drive (Fig. 5c). Closing the regulatory loop fundamentally alters this trajectory (Fig. 5d). The controller suppresses accumulation, holding titers at matched seeding compositions below the open-loop range at every timepoint at which the open loop is itself quantifiable. At 48 h, where both architectures are quantifiable, the closed-loop system drastically reduces butyrate accumulation–7.3-fold at the 1:2 ratio, where the median titer falls from 9.23 to 1.27 mM, and 6.3-fold at 1:1, from 5.49 to 0.87 mM (Supplementary Table S6). Even at highly receiver-skewed compositions (1:4 and 1:8), the closed loop maintains tightly constrained accumulation rates (0.053 ± 0.007 and 0.082 ± 0.009 mM h^−1^). At these receiver-skewed compositions the accumulation bends inside the window and the saturating form is determined, placing the plateau at 4.1 ± 1.8 and 6.8 ± 3.3 mM; at 1:1 and 1:2 the regulated titers sit too close to the limit of quantification for that form to be fixed, so only the rate is reported (Supplementary Table S6).

Even in the strict absence of heme, the closed-loop system yields no quantifiable butyrate at 1:1 or 1:2. The initial seeding ratio sets the level the consortium goes on to reach, although it fixes only a starting composition: in a separate consortium in which the receiver reports through GFP in place of the pathway, flow cytometry at seeded 1:1 and 1:2 finds the receiver falling from about half of the population at 4 h to roughly a tenth by 24 h. The suppression survives that drift: with no heme at all the open loop still reaches 1.13 and 2.47 mM (median over three colonies) at 1:1 and 1:2 by 48 h, already a therapeutic dose delivered by an uninduced circuit, while at the same seeding ratios every closed-loop reading lies at or below the 0.25 mM limit of quantification (Supplementary Table S6).

Closing the loop primarily suppresses total butyrate production instead of narrowing the separation between the ON and OFF states. All comparisons are made at 48 h, the last timepoint before open-loop titers collapse and therefore the endpoint at which both architectures are still quantifiable. There, the open-loop ON/OFF ratio is 4.9-fold at a 1:1 composition and 3.7-fold at 1:2. Under closed-loop operation, this ratio remains at least 3.5-fold (1:1) and 5.1-fold (1:2), and reaches 6.9-fold at 1:4 and 5.5-fold at 1:8 (Supplementary Table S6). Comparing the two architectures at each matched composition, negative feedback reduces the ON/OFF ratio by at most 1.4-fold, the full extent of the gap and only at 1:1, while at 1:2 the closed-loop ratio is the higher of the two; over the same comparison the delivered butyrate titer falls 6.3-fold at 1:1 and 7.3-fold at 1:2. The ON/OFF ratio is also largely insensitive to the seeded composition. Across the two compositions at which the uninduced titer is quantifiable (1:4 and 1:8), the induced titer rises 1.9-fold, from 2.82 to 5.34 mM, while the ON/OFF ratio changes by only 1.3-fold, from 6.9-fold to 5.5-fold. Seeding composition therefore sets the delivered butyrate level while preserving the separation between the ON and OFF states. Both observations follow from the model once the promoter that reads the signal keeps its cooperativity: closing the loop holds the sensitivity of the output to that signal at a constant value set by the promoter alone (Supplementary Fig. S2), and bounds the ON/OFF ratio it leaves from below by the open-loop ratio raised to 1*/*(*n* + 1), with *n* the cooperativity of that promoter (Supplementary Eq. (S14)).

Beyond 48 h, the two architectures also diverge in output persistence. Between 48 and 72 h, open-loop butyrate titers decline sharply across all conditions, falling by up to 80% (from a median of 9.23 to 1.80 mM at 1:2 with heme), whereas closed-loop titers remain stable or continue to increase at 1:2, 1:4, and 1:8 (Supplementary Table S6, which also gives the time window used for each condition). This late-stage decline is reported empirically and is not fitted. Its timing reflects a known metabolic shift in *E. coli*: once preferred carbon sources are depleted, cells re-assimilate excreted short-chain fatty acids [52, 53, 54]. Because the receiver carries both the pathway copy and the native *atoDAEB* operon, which encodes the CoA-transferase and thiolase required for butyrate degradation [55, 56], this post-48 h loss is consistent with the unregulated open-loop receiver catabolizing its accumulated butyrate. Feedback removes that liability: the regulated consortium is still delivering over the interval in which the unregulated one depletes what it has made.

## Discussion

In this work, we engineered and characterized *in vitro* a two-strain consortium that couples heme-dependent activation to negative feedback regulated by secreted butyrate. Mucosal ulceration releases blood into the intestinal lumen, where fecal hemoglobin serves as a biomarker of endoscopically active disease [30, 31, 57], so the activating input of the circuit is a clinically validated marker of the target pathology. Feedback makes the accumulated product the controlled variable in the shared extracellular medium, ensuring that the activating signal regulates the net synthesis rate instead of leaving output dictated by pathway capacity. At matched 1:1 and 1:2 seeding compositions in co-culture, closing the loop lowered 48-h induced butyrate titers by 6.3- and 7.3-fold while reducing the ON/OFF ratio by at most 1.4-fold; furthermore, the regulated consortium maintained or increased titers through 72 h at 1:2, 1:4, and 1:8 across the interval in which all open-loop conditions collapsed (Supplementary Table S6). Because the therapeutic and toxic concentrations of butyrate span less than an order of magnitude [27, 40], and clinical efficacy in ulcerative colitis remains unsettled on these grounds [58], bounded and durable delivery—instead of maximal yield—is the governing engineering objective.

Achieving this control required engineering both the receiver pathway and the cross-strain feedback loop. In the receiver, *P*_cin_ promoter variants replaced the two chemical inducers of Gen-1 with a single CHL input while balancing expression across the seven-gene pathway. In both the receiver and the heme sensor, optimization lowered the uninduced baseline without sacrificing induced output, expanding the receiver ON/OFF ratio from 4.4-fold to 22.7-fold at conserved peak titer and increasing the sensor’s fitted dynamic range without shifting its half-maximal heme response. In the controller, heme drives CHL synthesis while butyrate drives expression of the AiiA lactonase; because AiiA hydrolyzes CHL catalytically [59], the intercellular signal is attenuated as a saturating function of extracellular butyrate concentration. Because signal synthesis and enzymatic clearance co-localize within the controller, the model’s closed-loop steady state depends solely on receiver density (*N*_2_), while controller density (*N*_1_) cancels out (Supplementary Section S1). Prior feedback architectures in microbial consortia have regulated community composition or growth rates [36, 37, 38, 39], whereas single-cell exact-adaptation circuits achieve set-point tracking via intracellular integral error feedback such as the antithetic motif [35]. Here the loop closes through the shared medium instead: accumulated product attenuates the signal that drives its own synthesis, matching the requirement of a secreted therapeutic [16, 17]: maintaining concentration within a narrow therapeutic window requires the synthesis rate to decline as product accumulates, a behavior directly implemented by AiiA-mediated CHL clearance. Product feedback and population control therefore address complementary determinants of consortium output.

Growth and proteomic measurements place these circuit architectures in their physiological context. Pathway expression imposes a substantial metabolic burden: activation alters 321 protein groups in the receiver, rerouting central carbon metabolism and inducing envelope-stress responses. Isolating this load in the producer while placing sensing and regulatory modules in a separate partner strain is the core rationale for division of labor. The proteomic response is directional, downregulating flagellar and chemotaxis machinery while upregulating CsgD and expressing type-1 fimbrial subunits exclusively in the activated strain—a signature consistent with a transition toward surface-associated phenotypes [49, 50, 51]. Carbon supply and induction timing further shape this physiological trade-off: glycerol supplementation reduces the induction-associated growth lag in the Gen-1 producer, whereas inducing Gen-2 at inoculation lowers final optical density while yielding roughly twofold higher butyrate. Cellular physiological state must therefore be evaluated alongside titer and ON/OFF ratio, because the strain carrying the biosynthetic pathway faces the strongest negative selection in co-culture.

Two experimental constraints define the scope of the present dataset. First, neither compositional drift nor post-48 h open-loop titer decline reflects genetic circuit failure: compositional drift arises from differential growth competition within the co-culture, whereas the late titer drop reflects butyrate catabolism through the receiver’s native *atoDAEB* operon. Because both processes perturb extracellular concentration downstream of transcriptional control, maintaining target concentrations requires closing feedback directly on the delivered metabolite. Second, all assays were conducted in batch culture without product clearance (*γ* = 0), meaning the closed loop regulates the net accumulation rate instead of maintaining a true steady-state titer (*B*^∗^). At matched 1:1 and 1:2 compositions, closed-loop titers also remain too close to the limit of quantification to constrain the nonlinear saturation kinetics reliably. As a result, the predicted shortening of the settling time (*τ*_CL_) cannot yet be decoupled from the lower final titer; separating these two effects will require more frequent time-course sampling at a controller-rich composition.

Translating this consortium *in vivo* establishes specific operational and chassis requirements. The intestinal lumen introduces a nonzero clearance rate (*γ*) absent in batch culture; under continuous flow, the same feedback loop reaches a defined steady-state titer (*B*^∗^), making the settling-time acceleration derived in Supplementary Section S1 experimentally measurable. Endogenous host- and microbiome-derived butyrate also enters the feedback branch, as exogenous butyrate attenuated receiver output across every heme concentration and seeding ratio tested in the reporter consortium. Because colonic butyrate is abundant in healthy mucosa and depleted during active inflammation [21], endogenous butyrate is expected to maintain AiiA-mediated repression in uninflamed regions and restrict therapeutic release to depleted sites; however, because the half-maximal response of the butyrate-sensing relay lies above the tested concentration range, the extent of physiological engagement remains unresolved. On the chassis level, the butyrate-sensing relay produced only 1.7-fold induction in *E. coli* Nissle 1917 compared with 2.8- and 5.0-fold in MG1655, necessitating controller construction in MG1655 while retaining the probiotic chassis for the receiver. Porting the controller into Nissle 1917 will require expanding the dynamic range of the butyrate relay, either by promoter engineering analogous to the *P*_cin_ library or by topological solutions: circuit designs that lower the basal level while holding the maximum activity have improved fold-change activation by up to an order of magnitude across six *E. coli* promoters [60], and cascaded transcriptional amplifiers placed downstream of a weak sensor raise both its output and its sensitivity [61]. Because feedback closes on a diffusible molecule in the shared extracellular medium, this control architecture generalizes beyond butyrate to other secreted therapeutics with narrow therapeutic windows and bioproduction targets constrained by product toxicity.

### Concluding remarks

Closing a cross-strain negative-feedback loop on a secreted metabolite shifts consortium engineering from maximizing yield to achieving bounded, durable delivery. Because extracellular butyrate attenuates its own activating signal in the shared medium, the circuit regulates the delivered dose downstream of compositional drift and metabolic re-consumption, while eliminating steady-state dependence on controller density. Making the secreted product itself the controlled variable thus complements population-ratio control and provides a generalizable design rule for autonomous microbial consortia.

## Methods

### Bacterial strains and culture conditions

*E. coli* DH10*β* or DH5*α* (New England Biolabs) was used to construct all plasmids. Chemically competent and electrocompetent cells were prepared using standard protocols. The control layer was carried in *E. coli* MG1655 and the receiver in *E. coli* Nissle 1917 and its deletion derivatives NOM005 and NOM006; genotypes for all of them are given in Supplementary Table S7. Strains were preserved as glycerol stocks at −80^◦^C and cultured at 37^◦^C in a shaking incubator at 250 rpm in 5 mL Lysogeny Broth (LB-Miller; Fisher Scientific) supplemented with carbenicillin (50 *µ*g mL^−1^), kanamycin (30 *µ*g mL^−1^), chloramphenicol (34 *µ*g mL^−1^) or spectinomycin (50 *µ*g mL^−1^) as appropriate.

Butyrate production and its control experiments followed one of two protocols. Under the standard protocol, overnight cultures grown for 16–18 h were diluted 1:100 into fresh LB with the same antibiotics–1:50 for the Gen-2 butyrate producer–and grown for 30–45 min at 37^◦^C and 250 rpm to OD_600_ 0.1–0.2, at which point glycerol was added to 2% (v/v). The cultures were then grown without induction to mid-log phase (OD_600_ 0.6–0.8), divided into aliquots, and each aliquot induced with its inducer or with an equal volume of water for the uninduced condition. The immediate-induction protocol used the same preparation, with the inducer added together with the glycerol at OD_600_ 0.1–0.2.

Consortium cultures were assembled at OD_600_ 0.1. Each member was grown separately overnight and diluted and regrown as above to OD_600_ 0.1, then the members were combined at that density into a fixed total volume of 9 mL, the seeding ratio setting each member’s fraction of that volume: at a controller:receiver ratio of 1:8 the receiver contributed eight ninths of the 9 mL and the controller one ninth. Because both members entered the mixture at the same optical density, the seeded volume fractions are also the cell-number fractions, so the controller is more dilute at the receiver-skewed ratios than at 1:1 while the total stays fixed. Glycerol was then added to the mixed culture to 2% (v/v), the induced groups received heme to 12.5 *µ*M and the uninduced an equal volume of water, and the cultures were returned to 37^◦^C and 250 rpm. Each ratio was run with three independent colonies, except the closed-loop controller:receiver 1:1 ratio, which was run with two; at the closed-loop 1:2 ratio the colonies could not be linked across sampling blocks, so those readings are grouped by timepoint instead of being followed as continuous colony trajectories.

### Plasmid construction

Constructs were generated by conventional cloning or Gibson Assembly. Restriction digests used enzymes from New England Biolabs or FastDigest reagents (Thermo Fisher Scientific); ligations used T4 DNA ligase; amplification used Taq polymerase on a Bio-Rad S1000 thermal cycler. Oligonucleotides were synthesized by Integrated DNA Technologies, which also supplied as gBlocks the three heterologous pathway genes *hbd*, *crt* and *ter*, the *P*_LEE1_ promoter, and the *P*_PchA_–*pchA* cassette. The *P*_LEE1_ fragment is the −98 to +218 window relative to the transcription start site, the version used by Bai and Mansell [13]. Promoter and gene replacements used shared restriction sites, enabling modular construction. Gibson reactions used the NEBuilder HiFi DNA Assembly Cloning Kit. Plasmids were introduced by heat shock or electroporation, screened by colony PCR and verified by Sanger sequencing (Macrogen Europe); purification used the Wizard Plus SV Minipreps system (Promega). The *P*_cin_ promoter variants used here are those of the library of Li and colleagues [43], which differ from one another in the first three bases of the *cin* box; each is named by that triplet throughout. Supplementary Table S8 lists the plasmid combination behind each design and the strain it was measured in, and the maps of all plasmids follow it.

### Genome editing

The four fermentation-branch deletions of NOM005, and the replacement of *mgsA* by a pTetO(LBL)–TetR cassette in NOM006, were made by the CRISPR/Cas9 route of Bai and Mansell [13], with the following changes. Competent cells were prepared with arabinose in the medium, to induce the *λ*-Red recombinase ahead of transformation with the donor and the targeting construct. Editing was carried out at 29.9^◦^C and the plasmids were subsequently cured at 42.1^◦^C. Colonies were screened by colony PCR at every round, and the clones carried forward were also Sanger sequenced (Macrogen Europe) to confirm that homologous repair had been correct before the next deletion (Supplementary Fig. S31). The 33 primers used are listed in Supplementary Table S9.

### Chemicals and inducers

All chemicals were of the highest analytical grade. Anhydrotetracycline hydrochloride (aTc) was from Takara Bio and the acyl-homoserine lactone 3OHC14:1-HSL (CHL, *N* -(3-hydroxy-7-cis-tetradecenoyl)-L-homoserine lactone) from Cayman Chemical Company; both were dissolved in pure ethanol, to 20 000 ng mL^−1^ and 1 mM respectively. L-arabinose (Sigma-Aldrich) was dissolved in ultra-pure water to 1.33 M and sodium butyrate (Sigma-Aldrich) to 1 M. These four stocks were stored at −20^◦^C. Hemin was dissolved in 1 M NaOH to 25 mM, stored at 4^◦^C, and diluted in double-distilled water to 100 *µ*M before use. Aqueous stocks in water were sterilized through a 0.22 *µ*m polyethersulfone filter.

### Plate-reader assays

Fluorescence and luminescence were measured on a Synergy H1 multimode plate reader (BioTek). GFP kinetics were recorded at 20-minute intervals under continuous shaking (500 rpm) at 37^◦^C, excitation 485 nm and emission 516 nm. Luminescence from LuxCDABE constructs was recorded in relative light units under the same conditions.

### Flow cytometry

Measurements were acquired on a Beckman Coulter CytoFLEX S (CytExpert 2.6.0.105). GFP was recorded in FL1 and mCherry in FL8, each in height and area. Detector gains were constant across all experiments (FSC 10, SSC 1, FL1 110, FL8 143), no spillover compensation was applied, and acquisition used a manual FSC threshold of 5000. A single fixed gating hierarchy was applied to every sample without per-sample adjustment: an *E. coli* gate on FSC-A/SSC-A (*>* 10^3^), then mCherry-A *>* 10^3^ to identify the constitutively labeled receiver strain, then GFP-A within that population as circuit output. Gates were set from mCherry-negative and mCherry-positive control wells on the same plate (0.2% versus ∼78% positive) and held constant. Because bacterial fluorescence distributions are log-normal and right-skewed, population summaries are reported as the median of the gated population, with dispersion as SEM across biological replicates. Between 10^4^ and ∼1.3×10^5^ events were collected per sample; in the ratio experiments acquisition stopped at a fixed count of mCherry-positive events in place of a fixed total, so absolute population sizes are recovered as (stop count)/(receiver fraction). Acquisition abort rates were low (median 1.5%), rising to a maximum of 11% in the highest-density acquisitions; aborts are event-coincidence losses and are not expected to bias fluorescence distributions.

### Butyrate quantification by LC–MS

At each timepoint 800 *µ*L was taken from every culture and centrifuged at 1080 *g* for 10 min at 4^◦^C. The supernatant was collected, passed through a 0.22 *µ*m polyethersulfone filter and flash-frozen in liquid nitrogen, and held frozen until analysis. Samples were kept on ice throughout the preparation and the centrifuge was refrigerated.

Media samples and LB-based butyrate calibration standards were derivatized with 4-bromo-*N*-methylbenzylamine (4-BNMA) using EDC-mediated coupling. All reagents were from Sigma-Aldrich. For each sample, 50 *µ*L of culture medium (or LB spiked with calibration standard) was mixed with 50 *µ*L of 1 M EDC in acetonitrile and 50 *µ*L of 100 mM 4-BNMA, incubated for 1 h at 60^◦^C, acidified with 50 *µ*L of 0.1% formic acid in water, and centrifuged twice at 20,000 *g* for 20 min; the clarified supernatant was collected for analysis. Calibration standards and experimental samples were processed identically, in the same LB matrix.

Separation used a Vanquish Duo UHPLC coupled to a Thermo Q Exactive mass spectrometer, on a Phenomenex C18 column at 50^◦^C. The mobile-phase B gradient was 20% at 0 min, 60% at 5 min, 95% at 6.01 min, held to 6.99 min, and returned to 20% at 7.00 min. Detection was in positive ionization mode with full-scan acquisition over *m/z* 72–1080, resolution 70,000, AGC target 1 × 10^6^, source temperature 280^◦^C, and sheath, auxiliary and sweep gas at 30, 10 and 1 arbitrary units. The butyrate–BNMA amide (C_12_H_16_BrNO) is detected as [M+H]^+^ at *m/z* 270.0488 (^79^Br) and 272.0468 (^81^Br); the near-equal bromine isotope doublet confirms peak identity. Because the derivatization targets carboxylic acids generally, selectivity for butyrate derives from chromatographic retention combined with exact mass.

Butyrate was quantified against a nine-point calibration curve in LB (0–25 mM). Injection-order drift was corrected using the fourteen pooled QC injections distributed through the run, by fitting a degree-6 polynomial to QC peak area against injection order and dividing each sample by the fitted trend. Across the QC injections this reduces the coefficient of variation from 9.03% uncorrected to 3.84% on peak area and 4.07% on the back-calculated concentration, which is the figure the reported data carry. A two-point moving-average correction was also computed and performs comparably (3.77% and 3.99%); the polynomial is the one every number in this paper is built on. The calibration was fitted by 1*/x*^2^-weighted linear regression in preference to ordinary least squares, since unweighted fitting is dominated by the highest standard and biases recovery at the low end. Standards recovered within ±20% from 0.25 mM upward; the 0.1 mM standard lies close to the blank signal and below the reliable limit of quantification, so concentrations near that level are treated as qualitative.

### Proteomic sample preparation

Two cultures were compared, the activated BP Gen-2 and a control NOM005 carrying empty plasmids of the same copy numbers and the same antibiotic resistances. Both were grown by the standard protocol above: overnight cultures of 16–18 h were diluted into fresh LB with the same antibiotics, grown to OD_600_ 0.1–0.2, supplemented with glycerol to 2% (v/v) and grown on to mid-log phase (OD_600_ 0.6–0.8), at which point both received CHL to a final concentration of 2 *µ*M. After 24 h of induction the cells were collected by centrifugation at 1800 × *g* for 20 min at 4^◦^C and washed twice in ice-cold DDW. Samples were kept on ice between washes, and afterward the pellets were extracted immediately without freezing.

Subsequently, proteins were extracted with 50 *µ*M of NaOH by adding 60 *µ*L of alkaline solution to the pellet and thoroughly shaking for 5 min. The solution was neutralized by adding 40 *µ*L PBS titrated by phosphoric acid to pH 7.5 and centrifuged to discard cell debris for 15 min, 10,000 × *g*. Then, 10 *µ*L of supernatant containing proteins was used for protein content estimation via BCA and the remaining 70 *µ*L was supplemented with 6 *µ*L of a mixture of TCEP and CAA (50 and 300 mM to a final concentration of 5 and 30 mM, respectively) and the sample solution was kept in the dark for 60 min, 37^◦^C. After incubation with TCEP and CAA, samples were treated with trypsin (1:50 ratio per sample) for 16 h. Finally, 400 ng of each sample was loaded on Evotips (Evosep, Denmark) for proteomic LC–MS analysis.

### Library sample preparation

The spectral library was generated from the same cells and the same digests as the quantitative samples. Peptides were fractionated by high-pH reversed-phase chromatography on a bioZen 3 *µ*m NX-C18 column (3 *µ*m, 2.1 × 150 mm i.d.; Phenomenex, USA). The flow rate was set to 0.3 mL min^−1^, the column compartment temperature to 40^◦^C and the autosampler tray to 4^◦^C. Mobile phase A was 20 mM ammonium formate, pH 10 in water and mobile phase B was 100% acetonitrile. The linear gradient (%B) was 1% at 0 min, 1% at 1.0 min, 33% at 25 min, 60% at 27.0 min, 70% at 28.0 min, 70% at 33.0 min and 1% at 34 min. Fractions were collected from 1 to 33 min, each of 600 *µ*L. The 16 fractions were combined so that each final fractionated sample contained 2 fractions, sample 1 holding fractions 1 and 5, sample 2 fractions 2 and 6, and so on. The peptide content of all 8 samples was then assessed on a NanoDrop microvolume spectrophotometer (Thermo Fisher Scientific, USA) and 400 ng of each was loaded on Evotips for data-dependent acquisition.

### Proteomic LC–MS/MS

Data-dependent acquisition (DDA), used to build the spectral library, was performed as follows. Peptide samples on Evotips were injected via the Evosep One (Evosep, Denmark) nano-LC system operated at 15 SPD (samples per day) on a 15 cm × 150 *µ*m reverse-phase column packed with 1.5 *µ*m C18 beads (EV-1137, Evosep, Denmark) at 40^◦^C. The mobile phases comprised 0.1% formic acid and 0.1% formic acid in acetonitrile. The nano-LC system was coupled to a timsTOF Pro mass spectrometer (Bruker Daltonics, Germany) equipped with a CaptiveSpray gen2 nano-electrospray ion source. Data acquisition used the DDA parallel accumulation–serial fragmentation (PASEF) mode with 10 PASEF MS/MS scans. The capillary voltage was set to 4500 V in positive polarity, the dry gas temperature to 200^◦^C with 3 L min^−1^ flow and the nebulizer pressure to 0.2 bar. Spectra were acquired in the range 100–1700 *m/z* with an ion mobility range (1*/K*_0_) from 0.6 to 1.6 V s cm^−2^. The ramp time was 100 ms with a locking duty cycle of 100% and a total cycle time of 1.17 s. Precursors of charge state 0 to 5 were selected with a target value of 20,000 and an intensity threshold of 2500; precursors reaching the target value were dynamically excluded for 0.4 min and reconsidered at four times the previous intensity. The first 0.3 min of each run was used for automatic calibration of TIMS and TOF accuracy.

Data-independent acquisition (DIA), used for quantification, was performed as follows. Peptide samples on Evotips were injected via the Evosep One nano-LC system operated at the default 60 SPD gradient method on an 8 cm × 150 *µ*m reverse-phase column packed with 1.5 *µ*m C18 beads (EV-1109, Evosep, Denmark) at 40^◦^C, with the same mobile phases and the same mass spectrometer and ion source. The instrument firmware was adapted to perform data-independent isolation of multiple precursor windows within a single TIMS frame. An optimized dia-PASEF scheme for the short gradient methods was applied, targeting +2 and +3 ions in an eight-TIMS-frame method, each frame 50 ms, with 48 isolation MS/MS windows in the range from 275 to 1235 *m/z*. Each dia-PASEF cycle included 1 MS frame in the range from 100 to 1700 *m/z* (50 ms). The capillary voltage was set to 4500 V in positive polarity, the dry gas temperature to 180^◦^C with 3 L min^−1^ flow and the nebulizer pressure to 0.2 bar, and spectra were acquired in the range from 100 to 1700 *m/z* with an ion mobility range (1*/K*_0_) from 0.7 to 1.35 V s cm^−2^. The ramp time was 50 ms with a locking duty cycle of 100% and a total cycle time of 0.5 s. The first 0.3 min of each run was used for automatic calibration of TIMS and TOF accuracy. Three biological replicates of each strain were acquired, six DIA runs in total.

### Proteomic data analysis

The spectral library was constructed on the FragPipe computational platform (version 21.1) with easyPQP (version 0.1.49). Peptide identification from the tandem mass spectra of the data-dependent runs used the MSFragger search engine (version 4.1) on the raw .d files from the Evosep–Bruker timsTOF. The protein sequence database was the UniProt *E. coli* K-12 reference proteome extended with the four heterologous proteins of the circuit, Hbd and Crt from *Clostridium acetobutylicum*, FabV (Ter) from *Treponema denticola* and CinR from *Rhizobium leguminosarum*, together with a standard list of common laboratory contaminants; the producing strain is Nissle 1917-derived and K-12 is the closest complete reference proteome. Reversed protein sequences were added as decoys. In the MSFragger analysis both precursor and initial fragment mass tolerances were set to 20 ppm, and spectrum deisotoping, mass calibration and parameter optimization were enabled. Enzyme specificity was stricttrypsin, allowing cleavage before proline, and only fully enzymatic peptides were considered, with up to two missed cleavages permitted. The isotope error was 0/1/2, the peptide length 7 to 50 and the peptide mass 300 to 5000 Da. Carbamidomethylation of cysteine was set as a fixed modification, with N-terminal acetylation and methionine oxidation as variable modifications (UniMod1 and UniMod35), and at most 3 variable modifications per peptide.

The DIA raw data were then processed in DIA-NN (version 1.8.1) against that library. Mass accuracies were set to 15 ppm and the scan window to 10, and match between runs was enabled. DIA-NN default settings were used otherwise, with oxidation of methionine and acetylation of the protein N-terminus as variable modifications and carbamidomethylation of cysteine as a fixed modification, at most four variable modifications per peptide, and N-terminal methionine excision enabled. Identifications were filtered at a 1% false discovery rate at precursor level. The search recovered 1,733 protein groups across the six runs, and protein-group quantities were taken from the DIA-NN protein-group matrix.

### Quantification and statistical analysis

Experiments were performed in at least three biological replicates (independent colonies) unless otherwise stated. Statistical analyses were performed using Python (scipy). Summary statistics are reported as the mean ± SEM across biological replicates, except for the co-culture conditions, which are summarized by the median over colonies as described below. Because single-cell fluorescence distributions are log-normal, flow cytometry data are summarized using the median of the gated population, with dispersion reported as the SEM of these medians across biological replicates. Plate-reader fluorescence is reported as both raw values and normalized to OD_600_. All statistical tests are two-sided with *α* = 0.05.

Dose–response curves were fitted to the Hill equation:

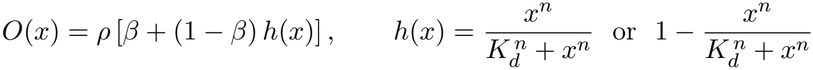

using bounded non-linear least squares (trust-region reflective) weighted by the SEM at each concentration. In this formulation, *ρ* represents the saturating maximum, *ρβ* the basal expression, and 1*/β* the dynamic range. Parameter uncertainties were derived from the covariance matrix of the fit, and goodness-of-fit is reported as *R*^2^.

Butyrate accumulation rates were determined by least-squares regression through the origin (*B* = *pt*) on the individual colony readings, unweighted. Each condition was fitted a second time to the saturating form *B* = *B*^∗^(1 − *e*^−^*^t/τ^*). With three to four distinct timepoints per condition the two forms cannot be separated by fit quality, so each architecture is drawn with the form its kinetics predict, the line for the open loop and the saturating form for the closed loop, and Supplementary Table S6 gives the parameters of both wherever the data determine them; *τ* is entered only where its standard error is smaller than itself. Linear fits were strictly restricted to contiguous experimental blocks (i.e., extended to 72 h only for conditions where all timepoints originated from a single continuous collection cohort). Slopes are reported as mM h^−1^± standard error. Suppression factors in the text are taken at 48 h, the point at which both architectures give butyrate above the LC–MS limit of quantification (0.25 mM); where a condition sits below it, the rate bounds a small quantity instead of measuring a titer. Where confidence intervals for ratios of these variables are provided, they were computed using bootstrap percentiles over intact biological replicates.

Two-group comparisons were performed using Welch’s unequal-variances *t*-test. The 2 × 2 factorial induction experiment was analyzed via a balanced two-way fixed-effects ANOVA on cell means. Protein-group quantities from DIA-NN were log_2_-transformed and normalized run by run, by subtracting each run’s median and adding back the grand median across runs. Proteomic shifts were then evaluated using individual Welch’s *t*-tests per protein group. Of the 1,733 protein groups quantified, 1,580 carry at least two finite replicates in both groups and were tested. Of the remaining 153, 99 are absent from one group entirely and admit no fold change, while 54 are detected in both groups but carry a single finite replicate in one of them. The eight overexpressed circuit proteins fall in this set, six of them absent from the control altogether, with *atoA* and *cinR* each appearing in a single control replicate. The Benjamini–Hochberg procedure was applied across those 1,580 tests, and a protein was called shifted at an adjusted *p* below 0.05 with a log_2_ fold change exceeding 1 in absolute value. This threshold is distinct from the 1% precursor-level false discovery rate used to filter identifications in the DIA-NN search. Co-culture conditions are summarized by the median over colonies, and ratios between conditions are given with 95% bootstrap intervals obtained by resampling whole colonies, so that no condition is represented by a single pooled line and no distributional form is assumed of three colonies. Orderings across the four seeding ratios are reported as orderings and are not tested: four ordered levels admit no rank-correlation *p* below 0.083, and the twelve cultures behind them are three colony lineages carried across the four ratios.

## Acknowledgments

We thank Prof. Tomer Shlomi’s laboratory for access to LC–MS instrumentation, and the Technion’s Lorry I. Lokey Interdisciplinary Center for Life Sciences and Engineering. We thank the laboratory of Prof. Timothy K. Lu for the plasmids pMM534 and pMM549, which carry *pL*(*hrtO*) and the HrtR and ChuA genes of the heme-responsive strain.

## Declaration of generative AI and AI-assisted technologies

During the preparation of this work, the authors used Gemini 3.1 Pro as an assistive tool to refine language concision, and Claude Opus to support Python-based data visualization. Following the use of these tools, all authors thoroughly reviewed, edited, and verified the content prior to submission. The authors assume full responsibility for the accuracy, integrity, and final content of the published article.

## References

[1] Ceroni F, Algar R, Stan GB, Ellis T. Quantifying cellular capacity identifies gene expression designs with reduced burden. Nat Methods 2015;12:415–418.

[2] Duncker KE, Holmes ZA, You L. Engineered microbial consortia: strategies and applications. Microb Cell Fact 2021;20:211.

[3] Snoeck S, et al. “Metabolic burden” explained: stress symptoms and its related responses induced by (over)expression of (heterologous) proteins in *Escherichia coli*. Microb Cell Fact 2024;23:96.

[4] Tsoi R, et al. Metabolic division of labor in microbial systems. Proc Natl Acad Sci USA 2018;115:2526–2531.

[5] Jones JA, et al. Complete biosynthesis of anthocyanins using *E. coli* polycultures. mBio 2017;8:e00621–17.

[6] Mehta H, et al. Investigating the potential of division of labor in synthetic bacterial communities for the production of violacein. ACS Synth Biol 2025;14:2703–2709.

[7] Roell GW, et al. Engineering microbial consortia by division of labor. Microb Cell Fact 2019;18:35.

[8] Huang R, Kravchik V, Zaatry R, Habib M, Geva-Zatorsky N, Daniel R. Engineering coupled consortia-based biosensors for diagnostic. Nat Commun 2025;16:3761.

[9] Kylilis N, Tuza ZA, Stan GB, Polizzi KM. Tools for engineering coordinated system behaviour in synthetic microbial consortia. Nat Commun 2018;9:2677.

[10] Scott SR, et al. A stabilized microbial ecosystem of self-limiting bacteria using synthetic quorum-regulated lysis. Nat Microbiol 2017;2:17083.

[11] Belkaid Y, Harrison OJ. Homeostatic immunity and the microbiota. Immunity 2017;46:562–576.

[12] Rooks MG, Garrett WS. Gut microbiota, metabolites and host immunity. Nat Rev Immunol 2016;16:341–352.

[13] Bai Y, Mansell TJ. Production and sensing of butyrate in a probiotic *Escherichia coli* strain. Int J Mol Sci 2020;21:3615.

[14] Gong X, et al. Metabolic engineering of commensal bacteria for gut butyrate delivery and dissection of host-microbe interaction. Metab Eng 2023;80:94–106.

[15] Mimee M, Nadeau P, Hayward A, Carim S, Flanagan S, Jerger L, Collins J, McDonnell S, Swartwout R, Citorik RJ, Bulović V, Langer R, Traverso G, Chandrakasan AP, Lu TK. An ingestible bacterial-electronic system to monitor gastrointestinal health. Science 2018;360:915–918.

[16] Unal G, Fussenegger M. Self-driving medicine: closed-loop therapeutics for autonomous disease control. Trends Biotechnol 2026. doi:10.1016/j.tibtech.2026.05.003.

[17] Cubillos-Ruiz A, Guo T, Sokolovska A, et al. Engineering living therapeutics with synthetic biology. Nat Rev Drug Discov 2021;20:941–960.

[18] Lebovich M, Lora MA, Gracia-David J, et al. Genetic circuits for feedback control of gamma-aminobutyric acid biosynthesis in probiotic *Escherichia coli* Nissle 1917. Metabolites 2024;14:44.

[19] Mann ER, Lam YK, Uhlig HH. Short-chain fatty acids: linking diet, the microbiome and immunity. Nat Rev Immunol 2024;24:577–595.

[20] Gasaly N, Hermoso MA, Gotteland M. Butyrate and the fine-tuning of colonic homeostasis: implication for inflammatory bowel diseases. Int J Mol Sci 2021;22:3061.

[21] Xu H, et al. Characterization of short-chain fatty acids in patients with ulcerative colitis: a meta-analysis. BMC Gastroenterol 2022;22:117.

[22] Machiels K, et al. A decrease of the butyrate-producing species *Roseburia hominis* and *Faecalibacterium prausnitzii* defines dysbiosis in patients with ulcerative colitis. Gut 2014;63:1275–1283.

[23] Roda A, Simoni P, Magliulo M, Nanni P, Baraldini M, Roda G, Roda E. A new oral formulation for the release of sodium butyrate in the ileo-cecal region and colon. World J Gastroenterol 2007;13:1079–1084.

[24] Recharla N, Geesala R, Shi XZ. Gut microbial metabolite butyrate and its therapeutic role in inflammatory bowel disease: a literature review. Nutrients 2023;15:2275.

[25] Gill PA, van Zelm MC, Muir JG, Gibson PR. Review article: short chain fatty acids as potential therapeutic agents in human gastrointestinal and inflammatory disorders. Aliment Pharmacol Ther 2018;48:15–34.

[26] Geirnaert A, et al. Butyrate-producing bacteria supplemented in vitro to Crohn’s disease patient microbiota increased butyrate production and enhanced intestinal epithelial barrier integrity. Sci Rep 2017;7:11450.

[27] Peng L, He Z, Chen W, Holzman IR, Lin J. Effects of butyrate on intestinal barrier function in a Caco-2 cell monolayer model of intestinal barrier. Pediatr Res 2007;61:37–41.

[28] Liu H, et al. Butyrate: a double-edged sword for health? Adv Nutr 2018;9:21–29.

[29] Wu J, et al. A tailored series of engineered yeasts for the cell-dependent treatment of inflammatory bowel disease by rational butyrate supplementation. Gut Microbes 2024;16:2316575.

[30] Mak LY, et al. Combined use of common fecal and blood markers for detection of endoscopically active inflammatory bowel disease. Clin Transl Gastroenterol 2020;11:e00138.

[31] Sakuraba A, et al. Extent of disease affects the usefulness of fecal biomarkers in ulcerative colitis. BMC Gastroenterol 2021;21:197.

[32] Lechardeur D, et al. Discovery of intracellular heme-binding protein HrtR, which controls heme efflux by the conserved HrtB-HrtA transporter in *Lactococcus lactis*. J Biol Chem 2012;287:4752–4758.

[33] Barger N, Oren I, Li X, Habib M, Daniel R. A whole-cell bacterial biosensor for blood markers detection in urine. ACS Synth Biol 2021;10:1132–1142.

[34] Rosenfeld N, Elowitz MB, Alon U. Negative autoregulation speeds the response times of transcription networks. J Mol Biol 2002;323:785–793.

[35] Baetica AA, Leong YP, Murray RM. Guidelines for designing the antithetic feedback motif. Phys Biol 2020;17:055002.

[36] Stephens K, et al. Bacterial co-culture with cell signaling translator and growth controller modules for autonomously regulated culture composition. Nat Commun 2019;10:4129.

[37] Fedorec AJH, Karkaria BD, Sulu M, Barnes CP. Single strain control of microbial consortia. Nat Commun 2021;12:1977.

[38] Gutiérrez Mena J, Kumar S, Khammash M. Dynamic cybergenetic control of bacterial co-culture composition via optogenetic feedback. Nat Commun 2022;13:4808.

[39] Boo A, Mehta H, Ledesma-Amaro R, Stan GB. Burden-aware feedback control of microbial consortia. Nat Commun 2026;17:6100.

[40] Jiang M, et al. Low butyrate concentrations exert anti-inflammatory and high concentrations exert pro-inflammatory effects on macrophages. J Nutr Biochem 2025;144:109962.

[41] Jiang Y, et al. Construction of stable microbial consortia for effective biochemical synthesis. Trends Biotechnol 2023;41:1430–1441.

[42] Wang M, et al. Even allocation of benefits stabilizes microbial community engaged in metabolic division of labor. Cell Rep 2022;40:111410.

[43] Li X, Rizik L, Kravchik V, Khoury M, Korin N, Daniel R. Synthetic neural-like computing in microbial consortia for pattern recognition. Nat Commun 2021;12:3139.

[44] Lin J, Smith MP, Chapin KC, Baik HS, Bennett GN, Foster JW. Mechanisms of acid resistance in enterohemorrhagic *Escherichia coli*. Appl Environ Microbiol 1996;62:3094–3100.

[45] Richard HT, Foster JW. Acid resistance in *Escherichia coli*. Adv Appl Microbiol 2003;52:167–186.

[46] Flores-Kim J, Darwin AJ. The phage shock protein response. Annu Rev Microbiol 2016;70:83–101.

[47] Jovanovic G, Lloyd LJ, Stumpf MPH, Mayhew AJ, Buck M. Induction and function of the phage shock protein extracytoplasmic stress response in *Escherichia coli*. J Biol Chem 2006;281:21147–21161.

[48] Zhang XS, García-Contreras R, Wood TK. YcfR (BhsA) influences *Escherichia coli* biofilm formation through stress response and surface hydrophobicity. J Bacteriol 2007;189:3051–3062.

[49] Pesavento C, et al. Inverse regulatory coordination of motility and curli-mediated adhesion in *Escherichia coli*. Genes Dev 2008;22:2434–2446.

[50] Ogasawara H, Yamamoto K, Ishihama A. Role of the biofilm master regulator CsgD in cross-regulation between biofilm formation and flagellar synthesis. J Bacteriol 2011;193:2587–2597.

[51] Klemm P, Schembri MA. Type 1 fimbriae, curli, and antigen 43: adhesion, colonization, and biofilm formation. EcoSal Plus 2004;1:10.1128/ecosalplus.8.3.2.6.

[52] Wolfe AJ. The acetate switch. Microbiol Mol Biol Rev 2005;69:12–50.

[53] Enjalbert B, Cocaign-Bousquet M, Portais JC, Letisse F. Acetate exposure determines the diauxic behavior of *Escherichia coli* during the glucose–acetate transition. J Bacteriol 2015;197:3173–3181.

[54] Katz S, et al. Metabolic adaptation to consume butyrate under prolonged resource exhaustion. PLoS Genet 2023;19:e1010812.

[55] Pauli G, Overath P. *ato* operon: a highly inducible system for acetoacetate and butyrate degradation in *Escherichia coli*. Eur J Biochem 1972;29:553–562.

[56] Jenkins LS, Nunn WD. Genetic and molecular characterization of the genes involved in short-chain fatty acid degradation in *Escherichia coli* : the *ato* system. J Bacteriol 1987;169:42–52.

[57] Kato J, et al. Fecal immunochemical test as a biomarker for inflammatory bowel diseases: can it rival fecal calprotectin? Intest Res 2016;14:5–14.

[58] Rhodes JM. Butyrate in ulcerative colitis and pouchitis: friend or foe? Br J Nutr 2026;136:384–390.

[59] Wang LH, Weng LX, Dong YH, Zhang LH. Specificity and enzyme kinetics of the quorum-quenching *N* -acyl homoserine lactone lactonase (AHL-lactonase). J Biol Chem 2004;279:13645–13651.

[60] Litovco P, Barger N, Li X, Daniel R. Topologies of synthetic gene circuit for optimal fold change activation. Nucleic Acids Res 2021;49:5393–5406.

[61] Wan X, et al. Cascaded amplifying circuits enable ultrasensitive cellular sensors for toxic metals. Nat Chem Biol 2019;15:540–548.

