## Supplementary for "Engineering a self-regulating butyrate-producing consortium for diagnostics and therapy"

[1]Department of Biomedical Engineering, Technion — Israel Institute of Technology, Technion City, Haifa, Israel
[2]Department of Biology, Technion — Israel Institute of Technology, Technion City, Haifa, Israel
[3]Department of Cell Biology and Cancer Science, Rappaport Technion Integrated Cancer Center (RTICC), Rappaport Faculty of Medicine, Technion — Israel Institute of Technology, 3525422 Haifa, Israel
[4]CIFAR, MaRS Centre, West Tower 661 University Avenue, Suite 505, Toronto, ON M5G 1M1, Canada
[*]Correspondence: ramizda@bm.technion.ac.il


---

---


[*]Corresponding author
*Email address:* ramizda@bm.technion.ac.il (Ramez Daniel)

### Table of Contents



| | |
|---|---|
| **S1 The distributed negative feedback loop — mathematical interpretation** | **4** |
| Fig. S1 Simplified model with promoter saturation | 6 |
| Fig. S2 Promoter cooperativity and the sensitivity to the signal | 8 |
| Fig. S3 Loop at two levels of description | 9 |
| **S2 The pCin promoter library: transfer function, transcription-factor titration, and the regulator feedback node** | **13** |
| S2.1 Growth cost of induction | 13 |
| Fig. S4 Growth cost of induction | 14 |
| S2.2 Proteomic signature of the activated strain | 14 |
| S2.3 A motility-to-sessility proteomic signature | 15 |
| S2.4 The library, and the differential-abundance table | 16 |
| Table S1 Ten variants of the pCin library | 16 |
| Table S2 The 30 most strongly changed proteins | 17 |
| S2.5 The promoter library and its transfer function | 18 |
| Table S3 Hill parameters, five reference systems | 18 |
| Fig. S5 Dose–responses and Hill fits | 19 |
| Fig. S6 Collapse onto a common rescaled curve | 19 |
| S2.6 The shunt: transcription-factor titration by decoy cin-boxes | 19 |
| Fig. S7 The decoy shunt | 21 |
| S2.7 Positive feedback at the regulator node | 21 |
| Fig. S8 Regulator autoregulation | 22 |
| S2.8 Synthesis: three mechanisms, one transfer function | 22 |
| S2.9 Design concept | 23 |
| Fig. S9 Gen-1 against Gen-2 operating logic | 24 |
| **S3 The heme sensor and the assembled consortium: full kinetics, chassis choice, flow-cytometry QC, composition and burden** | **24** |
| S3.1 The two induction protocols, and the datasets measured under them | 24 |
| Fig. S10 The measured butyrate datasets | 25 |
| Fig. S11 Growth and butyrate under the two induction protocols | 25 |
| Table S4 Statistics for the two receiver generations | 26 |
| S3.2 Working window of the controller in the consortium, by controller:receiver ratio | 27 |
| Fig. S12 Heme $\times$ butyrate at 12 h, seeded 2:1 | 27 |
| Fig. S13 Heme–butyrate balance, seeded 1:1 | 28 |
| Fig. S14 Heme–butyrate balance, seeded 1:2 | 28 |
| Fig. S15 Heme–butyrate balance, seeded 2:1 | 29 |
| Fig. S16 Slices through the landscapes | 30 |
| S3.3 The two inputs as a surface, one timepoint at a time | 30 |
| Fig. S17 Heme $\times$ butyrate surfaces at 4 h | 31 |
| Fig. S18 The same surfaces at 24 h | 31 |
| Fig. S19 The same surfaces at 48 h | 31 |
| S3.4 Heme sensor: complete kinetics for both designs | 32 |
| Fig. S20 Low-basal heme sensor, full kinetics | 32 |
| Fig. S21 High-basal heme sensor, full kinetics | 32 |
| S3.5 The butyrate sensor: complete kinetics | 32 |
| Fig. S22 Butyrate sensor: growth and GFP/$OD_{600}$ | 32 |
| S3.6 The two controller branches, fitted separately | 33 |
| Fig. S23 Dose–responses behind the controller-branch table | 33 |

Table S5 Fits to the two controller branches . . . 34
S3.7 Chassis selection for the control layer . . . 34
Fig. S24 Sensor in Nissle against MG1655 . . . 34
S3.8 Dose–response of the consortium circuit with the sender . . . 34
Fig. S25 Sender circuit across the heme series . . . 35
S3.9 Composition: the consortium does not hold its inoculation ratio . . . 35
Fig. S26 Realized composition, controller circuit . . . 35
Fig. S27 Realized composition, sender circuit . . . 36
S3.10 Effects of metabolic burden on the two strains of the consortium . . . 36
Fig. S28 Burden, controller circuit . . . 37
Fig. S29 Burden, sender circuit . . . 37
S3.11 Fitting the LC–MS butyrate series . . . 37
Table S6 Accumulation rates behind main-text Fig. 5 . . . 38
S3.12 The open-loop transfer function, measured against the sender:receiver ratio . . . 38
Fig. S30 Open-loop transfer function by ratio . . . 40

**S4 Strains** **40**
Table S7 Genotypes of the strains used . . . 41
Fig. S31 Colony PCR screen of the five genome edits . . . 41

**S5 Plasmids and design combinations** **42**
Table S8 Plasmid combinations behind each design . . . 42
Table S9 Primers used in this study . . . 42

### S1 The distributed negative feedback loop — mathematical interpretation

#### The simplified model

Written on the output alone, the loop leaves the controller in two places: it supplies the drive, so production carries $N_1N_2$, and it carries the lactonase, so the threshold at which the drive is withdrawn falls as $N_1$ rises,

$$\frac{dB}{dt} = \frac{\kappa N_1 N_2}{1 + \dfrac{N_1 B}{K}} - \gamma B \tag{S1}$$

Where $\kappa$ is the output made per controller cell per receiver cell per unit time and $K$ the repression threshold at unit controller density. Production carries the controller density linearly, which is the regime in which the signal stays below the half-point of the promoter that reads it; the full treatment below carries that saturation explicitly and recovers this form at low drive, and the half-point itself is measured in Fig. S30. Setting the derivative to zero and clearing the denominator gives a quadratic, and under strong feedback its first term dominates the second:

$$\frac{\gamma N_1}{K} B^{*2} + \gamma B^* - \kappa N_1 N_2 = 0 \qquad \longrightarrow \qquad \frac{\gamma N_1}{K} B^{*2} = \kappa N_1 N_2 \tag{S2}$$

The controller density stands on both sides and divides out:

$$B^*_{\mathrm{OL}} = \frac{\kappa N_1 N_2}{\gamma}, \qquad\qquad B^*_{\mathrm{CL}} = \sqrt{\frac{\kappa K N_2}{\gamma}} \;\propto\; \sqrt{N_2} \tag{S3}$$

The square root comes from the quadratic, and from the controller entering supply and clearance by the same factor. Production carrying the controller linearly is the one place this form is approximate, and restoring the promoter's own saturation costs a single denominator.

#### The simplified model with promoter saturation

The receiver promoter enters only through the fraction of it the signal occupies. Writing that signal $\sigma$ and leaving the cooperativity at unity, the occupancy takes the Michaelis–Menten form

$$\theta(\sigma) = \frac{\sigma}{\sigma + K_C},$$

with $K_C$ the half-occupancy signal; $\theta \simeq \sigma/K_C$ well below it, which is the regime Eq. (S1) was written in, and $\theta \to 1$ well above it, where further signal buys almost nothing. Rewriting Eq. (S1) to carry that saturation means replacing the linear drive by the occupancy, so that the receiver contributes the output $\kappa N_2$ it commands at a fully occupied promoter and the controller contributes $\sigma$.

Open loop each of the $N_1$ controller cells supplies $C$ and no lactonase acts, so $\sigma = N_1 C$ and

$$\frac{dB}{dt} = \kappa N_2 \, \frac{N_1 C}{N_1 C + K_C} - \gamma B.$$

Closed loop the lactonase acts on the signal instead of on the occupancy: first order in $\sigma$ below its own Michaelis constant, it divides the drive by the factor that already carried the threshold in Eq. (S1), $\sigma = N_1 C / (1 + N_1 B/K)$, and the promoter reads the drive the controller supplies, attenuated by the lactonase the controller makes,

$$\frac{dB}{dt} = \kappa N_2 \, \frac{\dfrac{N_1 C}{1 + \dfrac{N_1 B}{K}}}{\dfrac{N_1 C}{1 + \dfrac{N_1 B}{K}} + K_C} \;-\; \gamma B, \tag{S4}$$

with $C$ the drive supplied per controller cell and $K_C$ the half-point of the promoter that reads it. Multiplying above and below by $1 + N_1B/K$, then by $K$,

$$\frac{dB}{dt} = \kappa N_2 \, \frac{N_1CK}{N_1CK + K_C\,(K + N_1B)} - \gamma B, \tag{S5}$$

so the attenuation and the half-point share one denominator. Dividing through by $K\,(N_1C + K_C)$ returns the shape of Eq. (S1),

$$\frac{dB}{dt} = \frac{\kappa N_2\,\Phi}{1 + \dfrac{N_1B}{K_{\text{eff}}}} - \gamma B, \qquad \Phi = \frac{N_1C}{N_1C + K_C}, \qquad K_{\text{eff}} = \frac{K\,(N_1C + K_C)}{K_C}, \tag{S6}$$

where the saturation divides $\Phi$ and multiplies $K_{\text{eff}}$ by the same factor, so $\Phi K_{\text{eff}} = CKN_1/K_C$ stays linear in the controller and the square root is untouched. Without the lactonase, which is $K \to \infty$,

$$B^*_{\text{OL}} = \frac{\kappa N_2}{\gamma} \cdot \frac{N_1C}{N_1C + K_C}, \tag{S7}$$

the receiver entering as a factor and the controller through a saturating term. At steady state (S5) is again a quadratic,

$$\underbrace{\gamma K_C N_1}_{a}\, B^{*2} + \underbrace{\gamma K\,(N_1C + K_C)}_{b}\, B^* - \underbrace{\kappa CK\,N_1N_2}_{c} = 0, \qquad B^* = \frac{b}{2a}\left(\sqrt{1+z} - 1\right), \quad z = \frac{4ac}{b^2}, \tag{S8}$$

which returns (S7) at $z \ll 1$ and, at $z \gg 1$, leaves the controller standing in $a$ and in $c$ alike so that it divides out (Fig. S1),

$$B^*_{\text{CL}} = \sqrt{\frac{c}{a}} = \sqrt{\frac{\kappa CK\,N_2}{\gamma K_C}} \;\propto\; \sqrt{N_2}. \tag{S9}$$

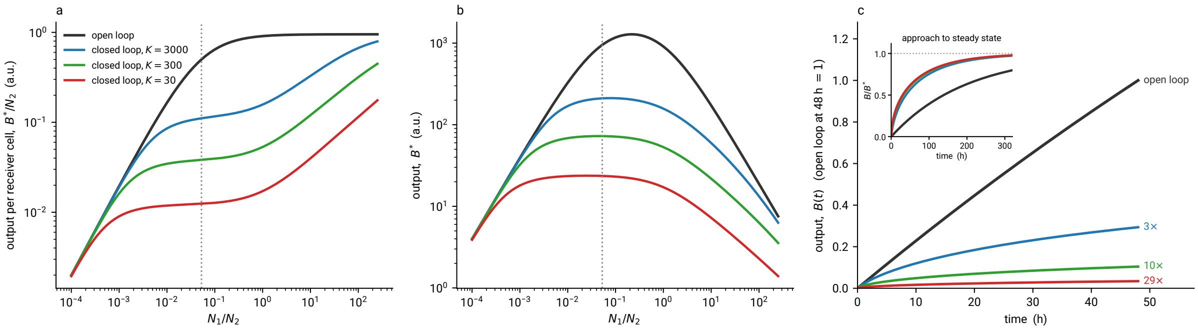


Figure S1: **(a)** Output per receiver cell and **(b)** output, from Eqs. (S7) and (S8), against the ratio at fixed $N_1 + N_2$ as on the plate, with the promoter half-point dotted. Open loop in black, closed loop at three feedback strengths. The open-loop output peaks and falls away on either side, which is the receiver being diluted out, with nothing in the model bending down; the closed loop peaks at a lower ratio as the feedback tightens, suppressing the output there and flattening it across composition. **(c)** The same expression integrated in time at one composition, with the removal slow against the window plotted, which is the regime the measured series sits in. The open loop accumulates straight while closing the loop bends the trajectory over and holds the output down at the end of the window. Every architecture leaves the origin at the same rate, since at zero output there is nothing to repress, and the loop only parts from the open trajectory once output has built up. Inset: the same traces each against its own steady state, which the loop reaches sooner. Output is in arbitrary units in **(a)** and **(b)**, and scaled to the open loop at 48 h in **(c)**. Throughout, $\kappa = 1$, $C = 1$ and $K_C = 100$, which puts the half-point at $N_1 = 100$, with $N_1 + N_2 = 2000$ cells per microlitre as on the plate; removal is $\gamma = 1$ in **(a)** and **(b)** and $1/200\ \mathrm{h}^{-1}$ in **(c)**, where the composition is held at a ratio of 0.3, and the three feedback strengths are $K = 3 \times 10^5$, $3 \times 10^4$ and $3 \times 10^3$ from blue to red. The same parameters carry to Fig. S2.

#### The basal level

The promoter the receiver carries is not silent without its signal, and the same basal term sits in both architectures. Writing it beside the signal in the numerator, the open loop reads

$$\frac{dB}{dt} = \kappa N_2 \, \frac{N_1 C + \beta}{N_1 C + K_C} - \gamma B, \tag{S10}$$

and the closed loop the same expression at the signal the lactonase leaves standing,

$$\frac{dB}{dt} = \kappa N_2 \, \frac{\dfrac{N_1 C}{1 + \dfrac{N_1 B}{K}} + \beta}{\dfrac{N_1 C}{1 + \dfrac{N_1 B}{K}} + K_C} \; - \; \gamma B, \tag{S11}$$

where $\beta$ carries the units of a signal, so that $\beta/K_C$ is the fraction of its maximum the promoter delivers unoccupied, and $\beta = 0$ returns Eqs. (S7) and (S4).

Eq. (S11) is Eq. (S10) read at an effective input $C_{\text{eff}} = C/(1 + N_1 B/K)$, which the output itself sets and which stands below $C$ wherever there is output, so closing the loop lowers both sensor states, and lowers the induced one by more. At $C = 0$ the attenuation acts on a signal already absent and the two architectures leave the same uninduced level $\kappa N_2 \beta/(\gamma K_C)$, so the suppression of Eq. (S9) is bounded by $K_C/\beta$ however strong the feedback.

#### Cooperativity of the promoter

Eq. (S4) gives the promoter that reads the activating signal unit cooperativity. Written again with its Hill coefficient $n$ kept,

$$\frac{dB}{dt} = \kappa N_2 \frac{\left(\dfrac{N_1 C}{1 + \dfrac{N_1 B}{K}}\right)^n}{\left(\dfrac{N_1 C}{1 + \dfrac{N_1 B}{K}}\right)^n + K_C^n} \; - \; \gamma B, \tag{S12}$$

and where the feedback dominates the signal, $N_1 B \gg K$, and the signal it leaves stays below the half-point, the steady state reduces to $\gamma B^{*\,n+1} \simeq \kappa N_2 \left(CK/K_C\right)^n$ and

$$B^*_{\mathrm{CL}} = \left[\frac{\kappa N_2}{\gamma} \left(\frac{CK}{K_C}\right)^n\right]^{\frac{1}{n+1}} \; \propto \; N_2^{\frac{1}{n+1}} \, C^{\frac{n}{n+1}}, \tag{S13}$$

which returns Eq. (S9) at $n = 1$, the controller dividing out at every $n$.

The exponent on $C$ is the sensitivity of the output to the activating signal, $S = d \log B^* / d \log C$, and Eq. (S13) makes it the constant $S_{\mathrm{CL}} = n/(n + 1)$: wherever the loop is engaged, the same fractional change in signal returns the same fractional change in output. Open loop that slope is $S_{\mathrm{OL}} = n/(1 + s^n)$, writing $s$ for the signal in units of the promoter's half-point. It stands at $n$ well below the half-point, is halved at it, and falls away as $s^{-n}$ above it, so what the open loop returns for a change in signal depends on where the signal already is (Fig. S2).

Dividing the two sensor states within each architecture raises the ratio of signal between them to $n/(n + 1)$ in the closed loop and to at most $n$ in the open loop, and eliminating that ratio leaves a floor,

$$\left.\frac{B^*_{\mathrm{on}}}{B^*_{\mathrm{off}}}\right|_{\mathrm{CL}} \; \geq \; \left(\left.\frac{B^*_{\mathrm{on}}}{B^*_{\mathrm{off}}}\right|_{\mathrm{OL}}\right)^{\frac{1}{n+1}}. \tag{S14}$$

The exponent acts on the logarithm of the ON/OFF ratio, so $1/(n + 1)$ is the fraction of it the loop is guaranteed to leave, and the floor is touched only against an open loop unsaturated in both states. Eqs. (S13) and (S14) hold with the loop engaged and the signal below the promoter's half-point. Being derived with the loop engaged, the floor is loosest at weak feedback, where the two architectures nearly coincide, and tightest at strong feedback, where it is approached. A basal term adds one further condition, and it falls on the margin the uninduced state holds above $\kappa N_2 \beta/(\gamma K_C)$ instead of on the strength of the feedback: once the loop brings that state down onto the basal level, the induced state follows it and the ratio returns towards one.

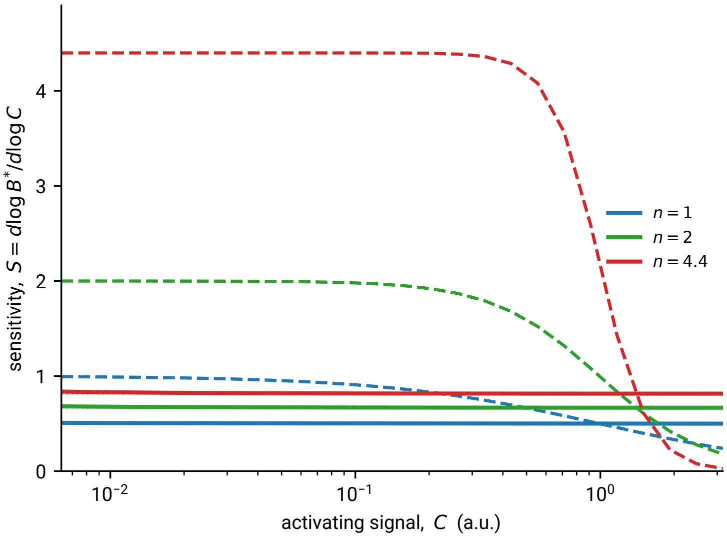


Figure S2: The sensitivity of the output to the activating signal, $S = d\log B^*/d\log C$, with $B^*$ the butyrate Eq. (S12) settles at for a given $C$. Dashed is the open loop, which starts at $n$ and falls as the promoter saturates; solid is the closed loop, which stays at $n/(n+1)$ (dotted lines). Colour is the coefficient, $n = 1$ blue, $n = 2$ green and $n = 4.4$ red, the last the apparent steepness of the receiver's own dose–response to the signal (Fig. S8), measured in monoculture with the signal supplied externally. Parameters as in Fig. S1, the open loop being $K \to \infty$ and the closed-loop $K$ set per curve so that the loop is engaged at the low-signal end, since the engagement itself depends on $n$.

#### The full enzymatic model

**Reactions.** Three species are followed: the signal $C$, the butyrate $B$, and the lactonase $A$ that clears $C$. Writing each step with the rate constant that carries it,

$$
\begin{aligned}
\textit{controller }(N_1): \quad & \varnothing \xrightarrow{\mu N_1} C, & \quad & C \xrightarrow{\delta_C} \varnothing, \\
& B \xrightarrow{\text{sensor}} A, & \quad & A + C \underset{k_-}{\overset{k_+}{\rightleftharpoons}} AC \xrightarrow{k_{\text{cat}}} A, \\
\textit{receiver }(N_2): \quad & C \xrightarrow{\bar{\kappa} N_2} B, & \quad & B \xrightarrow{\gamma} \varnothing.
\end{aligned}
\tag{S15}
$$

The signal is made in one strain and read in the other, and the only route from $B$ back to $C$ is the lactonase, so the loop is negative and closes through the medium. The receiver takes up the signal it reads, and that uptake is not written as a separate loss: it is carried by $\delta_C$ together with the spontaneous decay, which is the simplification this model is built on. CHL crosses the membrane freely, so the lactonase the controller holds inside itself acts on the same pool the receiver reads, and a single signal concentration serves both sides of the membrane.

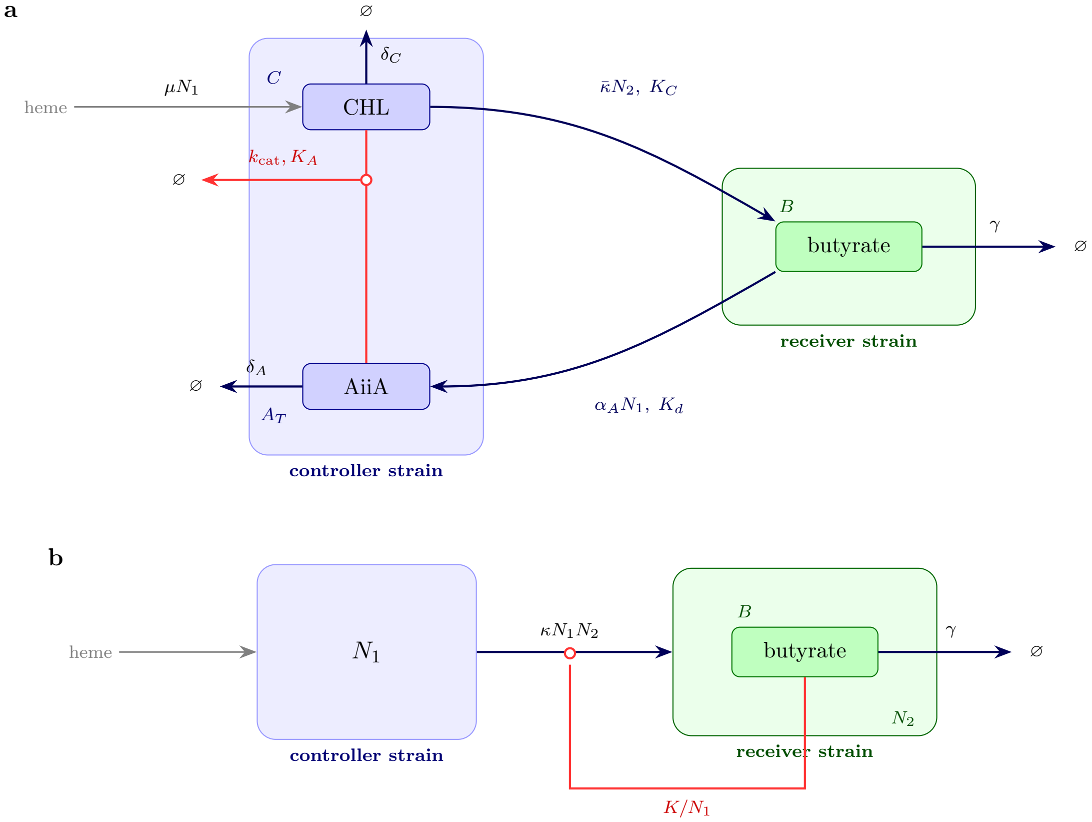


Figure S3: **The loop at two levels of description.** **(a)** The enzymatic model of Eq. (S16): the controller makes the signal $C$ and, through the butyrate sensor, the total lactonase $A_T$ that clears it; the receiver reads $C$ and makes $B$. **(b)** The same loop with the signal and the enzyme removed as explicit variables, Eq. (S1). The controller population variable sits in two places, the supply $\kappa N_1 N_2$ and the repression threshold $K/N_1$.

Model variables and parameters:

| symbol | meaning |
| --- | --- |
| $N_1$, $N_2$ | density of the controller and of the receiver strain |
| $C$ | CHL, the signal the controller makes and the receiver reads |
| $B$ | butyrate, the output of the consortium |
| $A$, $A_T$ | free and total lactonase (AiiA), per unit volume of culture |
| $\mu$ | CHL made per controller cell per unit time |
| $\delta_C$ | spontaneous decay of CHL |
| $AC$ | the lactonase–CHL complex |
| $k_+$, $k_-$ | association and dissociation of that complex |
| $k_{\text{cat}}$ | turnover number of the lactonase |
| $K_A = (k_- + k_{\text{cat}})/k_+$ | Michaelis constant of the lactonase for CHL |
| $\bar{\kappa}$ | butyrate made per receiver cell per unit time at a fully active promoter |
| $K_C$ | CHL at which $P_{\text{cin}}$ is half-active |
| $\gamma$ | removal of butyrate, by dilution and by degradation |
| $\alpha_A$ | lactonase made per controller cell per unit time at a fully active sensor |
| $\delta_A$ | turnover of the lactonase |
| $A_0 = \alpha_A N_1/\delta_A$ | the lactonase pool at a fully active sensor |
| $K_d$ | butyrate at which the sensor sits at half of $A_0$ |

Concentrations are per unit volume of medium and $N_1$, $N_2$ are cells per unit volume of that same medium, so $\mu N_1$ and $\bar{\kappa} N_2$ are fluxes and $C$ and $B$ are properties of the culture and not of either strain. An asterisk marks a steady-state value and the labels OL and CL name the open and the closed loop.

**The full system.** Mass action on Eq. (S15), with the enzyme–substrate complex in quasi-steady state, gives

$$\frac{dC}{dt} = \mu N_1 - \delta_C C - k_{\text{cat}} A_T \frac{C}{K_A + C}, \quad \frac{dB}{dt} = \bar{\kappa} N_2 \frac{C}{C + K_C} - \gamma B, \quad \frac{dA_T}{dt} = \alpha_A N_1 \frac{B}{B + K_d} - \delta_A A_T. \tag{S16}$$

The promoter enters as a Hill term in $C$ and the sensor as one in $B$, both with unit cooperativity; the lactonase relaxes faster than the signal it clears, which is what lets the third equation be replaced by its fixed point $A_T = A_0 B/(B + K_d)$ with $A_0 = \alpha_A N_1/\delta_A$. The lactonase is expressed by the controller, so its synthesis carries $N_1$, just as the signal and the output carry the densities of the strains that make them. $A_T$ is then an amount per unit volume of culture, contributed by the controller population and held within its cells, which is what matches the clearance term to $\mu N_1$, and $k_{\text{cat}}$ and $K_A$ are apparent constants referred to the signal in the medium.

**Steady state.** The controller strain ($N_1$) synthesizes CHL ($C$) at a rate $\mu$ per cell and the lactonase AiiA as a saturating function of the butyrate it senses; the receiver strain ($N_2$) reads $C$ through $P_{\text{cin}}$ and makes butyrate ($B$). Setting the three derivatives of Eq. (S16) to zero leaves signal balance, promoter and feedback:

$$\mu N_1 = \delta_C C + k_{\text{cat}} A_T \frac{C}{K_A + C}, \qquad \gamma B = \bar{\kappa} N_2 \frac{C}{C + K_C}, \qquad A_T = A_0 \frac{B}{B + K_d}. \tag{S17}$$

**Open loop.** Setting $A_0 = 0$ removes the feedback branch, and the balance becomes linear at $C^* = \mu N_1/\delta_C$, and the output is

$$B^*_{\text{OL}} = \frac{\bar{\kappa}\mu\, N_1 N_2}{\gamma\,(\mu N_1 + \delta_C K_C)}. \tag{S18}$$

Open loop the output is proportional to the receiver density and saturating in the controller's: $N_2$ enters as a factor, while $N_1$ enters only through $\mu N_1/(\mu N_1 + \delta_C K_C)$, which rises linearly at low drive and stops responding once the controller saturates the promoter. At low drive, $\mu N_1 \ll \delta_C K_C$, this is the open loop of Eq. (S1) with $\kappa = \bar{\kappa}\mu/\delta_C K_C$; the simplified form carries no saturation in $N_1$, so it is that end of this expression. This factor is measured against the seeded ratio in Fig. S30.

**Closed loop.** With the feedback branch restored, the promoter inverts on $0 \leq B < \bar{\kappa} N_2/\gamma$,

$$C = \frac{\gamma K_C B}{\bar{\kappa} N_2 - \gamma B}, \tag{S19}$$

and substituting this and the feedback into the balance, then clearing denominators, gives

$$\begin{aligned} \big[\mu N_1(\bar{\kappa} N_2 - \gamma B) - \gamma \delta_C K_C B\big](B + K_d)\big[K_A \bar{\kappa} N_2 - \gamma (K_A - K_C) B\big] \\ = \gamma k_{\text{cat}} A_0 K_C\, B^2 (\bar{\kappa} N_2 - \gamma B), \end{aligned} \tag{S20}$$

a cubic in $B$. A closed form for the root is not required, since only one root is physically admissible. Along (S19) the signal rises strictly from zero without bound, and so does the clearance side of the balance,

$$\Phi(C) = \delta_C C + k_{\text{cat}} A_0 \frac{B(C)}{B(C) + K_d} \cdot \frac{C}{K_A + C}, \qquad B(C) = \frac{\bar{\kappa} N_2}{\gamma} \cdot \frac{C}{C + K_C}, \tag{S21}$$

so there is exactly one root in $(0, \bar{\kappa} N_2/\gamma)$. Far from enzyme saturation, $C \ll K_A$, a factor $(\bar{\kappa} N_2 - \gamma B)$ divides out of (S20) and what is left is a quadratic, $aB^2 + bB - c = 0$, with

$$a = \mu N_1 + \delta_C K_C + \frac{K_C k_{\text{cat}} A_0}{K_A}, \quad b = K_d(\mu N_1 + \delta_C K_C) - \frac{\mu \bar{\kappa} N_1 N_2}{\gamma}, \quad c = \frac{K_d \mu \bar{\kappa} N_1 N_2}{\gamma}. \tag{S22}$$

Only the third term of $a$ carries the feedback, and it is the clearance the lactonase contributes alongside $\delta_C K_C$; through $A_0$ it carries $N_1$, as $\mu N_1$ does. Since $c > 0$ there is exactly one positive root, $B^*_{\text{CL}} = 2c/\big(b + \sqrt{b^2 + 4ac}\big)$, and setting $A_0 = 0$ returns Eq. (S18) which is open loop. The algebraically equivalent form $(-b + \sqrt{b^2 + 4ac})/2a$ suffers cancellation error where $b > 0$ and the feedback is weak, so it is not the one to evaluate.

**Strong feedback.** Where the feedback term dominates the remainder of $a$ and $b^2 \ll 4ac$, the root reduces to $\sqrt{c/a}$:

$$B^*_{\text{CL}} \simeq \sqrt{\frac{K_A K_d \, \delta_A \, \mu \bar{\kappa} \, N_2}{\gamma K_C k_{\text{cat}} \alpha_A}} \; \propto \; \sqrt{N_2}. \tag{S23}$$

The controller density divides out. Raising $N_1$ raises the supply $\mu N_1$ and the clearance capacity $k_{\text{cat}} A_0$ by the same factor, so the loop rejects the density of the strain that drives it and the output follows the square root of the receiver density alone. The cancellation is exact once $\mu N_1$ exceeds $\delta_C K_C$. That is the drive at which the open loop stops responding to the controller, and it is also past the low-drive end where Eq. (S1) stands in for this expression, so the two levels of description reach the same scaling from opposite sides of the promoter's half-point.

Which density cancels is set by which strain carries the lactonase. The enzyme enters only through $a$, by way of $A_0$, while $c$ is proportional to $N_1 N_2$ in every case, so the root $\sqrt{c/a}$ divides the product by whichever density $A_0$ carries. In the controller, $A_0 = \alpha_A N_1/\delta_A$ and the output follows $\sqrt{N_2}$; in the receiver, $\sqrt{N_1}$; in a fixed pool tied to neither population, the geometric mean $\sqrt{N_1 N_2}$, since $c$ carries the product in every case while $a$ carries whichever density $A_0$ does. The loop is blind to the density of whichever strain clears the signal. This consortium puts the lactonase in the controller, so it is the first case.

This approximation holds provided $|b| \ll aB$. Bounding the two terms of $b$ separately, and writing $A_0 = \alpha_A N_1/\delta_A$, gives the sufficient pair

$$\frac{K_A K_d \delta_A \gamma \, \mu}{4 K_C k_{\text{cat}} \alpha_A \bar{\kappa}} \; \ll \; N_2 \; \ll \; \frac{4 K_C K_d k_{\text{cat}} \alpha_A \gamma}{K_A \delta_A \bar{\kappa} \mu}, \tag{S24}$$

the lower bound taken at $\mu N_1 \gg \delta_C K_C$. Both ends are conditions on the receiver density alone: the controller cancels out of the window as it cancels out of the root. Below it the loop does not bite and the open loop is recovered; above it the sensor saturates. The pair is sufficient but not necessary, since the two terms of $b$ can cancel. Written out, $b = (\mu N_1 + \delta_C K_C)(K_d - B^*_{\text{OL}})$, the exact condition asks the open-loop output to sit near $K_d$, which these data do not establish. Eq. (S23) is therefore a scaling and not a value.

**Above the window.** Above the upper bound the *sensor* saturates, $B \gg K_d$, so the lactonase stops responding and sits at $A_T \to A_0$. This is not the promoter saturating: $B$ can be orders of magnitude below $\bar{\kappa} N_2/\gamma$ here. The balance is linear again, $\mu N_1 = C(\delta_C + k_{\text{cat}} A_0/K_A)$, so

$$B \simeq \frac{\bar{\kappa} N_2}{\gamma} \cdot \frac{\mu N_1}{\mu N_1 + K_C \big(\delta_C + k_{\text{cat}} A_0/K_A\big)}, \tag{S25}$$

which is Eq. (S18) with its half-point raised by the frozen enzyme: proportional to $N_2$, and saturating in $N_1$ because $A_0$ carries $N_1$ too.

**Kinetics.** In order to understand kinetics of the system the standard simplified equations for negative autoregulation [1, 2] can be established, and the consortium is deliberately reduced to that here. Without feedback, production is constant and the product is removed in proportion to itself; with feedback, the product represses its own production:

$$\frac{dB}{dt} = \alpha - \gamma B, \qquad\qquad \frac{dB}{dt} = \frac{\alpha}{1 + B/K} - \gamma B. \tag{S26}$$

The feedback acts on production, and it is the expansion of that term which turns it into a removal. Below the repression threshold, $B \ll K$, the production term is $\alpha/(1 + B/K) \simeq \alpha - (\alpha/K)B$. Writing $\beta = \alpha/K$, the closed loop becomes $dB/dt = \alpha - (\gamma + \beta)B$, which is the open-loop equation with $\gamma$ replaced by $\gamma + \beta$. Both forms integrate the same way:

$$B(t) = \alpha\tau\left(1 - e^{-t/\tau}\right), \qquad \tau = \frac{1}{\gamma} \ \text{ open loop}, \qquad \tau = \frac{1}{\gamma + \beta} \ \text{ closed loop}. \tag{S27}$$

One function serves both architectures and $\tau$ carries the difference: feedback shortens it, and with $\alpha$ unchanged it lowers the plateau $B^* = \alpha\tau$ with it. The closed-loop $\tau$ of Eq. (S27) rests on $B \ll K$. Linearizing about the steady state in place of the origin lifts that restriction, and the answer changes once the loop bites. Writing $f(B)$ for the right-hand side of Eq. (S26) and setting $B(t) = B^* + b(t)$, the constant term vanishes by the definition of $B^*$:

$$\frac{db}{dt} = f(B^*) + f'(B^*)\, b + O(b^2) = f'(B^*)\, b, \qquad b(t) = b(0)\, e^{f'(B^*)t}, \qquad \tau \equiv -\frac{1}{f'(B^*)}. \tag{S28}$$

Differentiating the closed-loop form of Eq. (S26):

$$f'(B) = -\frac{\alpha/K}{(1 + B/K)^2} - \gamma \tag{S29}$$

The steady state supplies $\alpha = \gamma B^*(1 + B^*/K)$, and substituting it cancels one power of the denominator and removes $\alpha$ with it:

$$f'(B^*) = -\frac{\gamma B^*(1 + B^*/K)}{K\,(1 + B^*/K)^2} - \gamma = -\gamma\left[1 + \frac{B^*}{B^* + K}\right] \tag{S30}$$

The open loop is the same expression without the $B^*/(B^* + K)$ term, returning $\tau_{\mathrm{OL}} = 1/\gamma$ as before, so

$$\tau_{\mathrm{CL}} = \frac{1}{\gamma} \cdot \frac{1}{1 + \dfrac{B^*}{B^* + K}}, \qquad \frac{\tau_{\mathrm{OL}}}{\tau_{\mathrm{CL}}} = 1 + \frac{B^*}{B^* + K}, \qquad 2 - \frac{\tau_{\mathrm{OL}}}{\tau_{\mathrm{CL}}} = \frac{K}{B^* + K}. \tag{S31}$$

At steady state production is $\alpha K/(B^* + K)$, so $B^*/(B^* + K)$ is the fraction of full production the feedback has suppressed and $K/(B^* + K)$ the fraction that survives. The speed-up is one plus the suppressed fraction, and no more than all of production can be suppressed: the deficit $K/(B^* + K)$ is strictly positive at every finite output, so two is a bound the loop approaches and never attains.

The two routes are one calculation in two regimes, and they meet where the loop is weak. There $B^* \to \alpha/\gamma$ and $B^* \ll K$, so $B^*/(B^* + K) \to \alpha/\gamma K = \beta/\gamma$ and Eq. (S31) returns the $\tau = 1/(\gamma + \beta)$ of Eq. (S27). They separate as the loop tightens, because $\beta/\gamma$ is unbounded while $B^*/(B^* + K)$ cannot exceed one. The twofold ceiling therefore belongs to Eq. (S31) alone: in Eq. (S27) the feedback adds to the removal rate, and in Eq. (S31) it multiplies it.

Eq. (S23) is Eq. (S3) again, reached with a Michaelis constant, a turnover number, a sensor half-point and the signal as an explicit species. The two are one model at two levels of reduction, so that agreement is not a second confirmation of the scaling; what it establishes is that the result survives both modeling approaches, and in particular the parameters of the fuller form that were never measured. The only thing which actually affects the result is the placement of the lactonase.

### S2 The pCin promoter library: transfer function, transcription-factor titration, and the regulator feedback node

#### S2.1 Growth cost of induction

Figure S4 asks what induction costs the cell, and answers it in three steps. The first two panels compare the two generations on the same footing — 2% glycerol, the same starting density, replicate cultures — and the third shows what happens when the glycerol is taken away.

The left panel is the second generation (NOM005) across its CHL dose ladder. The doses are indistinguishable: final $OD_{600}$ is $2.06 \pm 0.10$ uninduced against $2.04 \pm 0.05$ at the 2 µM operating dose, a difference well inside the replicate scatter. Turning the circuit on costs this strain nothing the assay can resolve.

The middle panel is the first generation (NOM006) at the four states that span its two-inducer logic. Here the conditions do separate, and they separate in an informative order. aTc on its own is free (final $OD_{600}$ $2.11 \pm 0.02$, against $2.09 \pm 0.03$ with neither inducer). What the two induced states give up first is time: the linear phase starts about two hours late, the tangent at maximal slope meeting the starting density at 3.6 h at the operating point and 4.4 h at full induction, against 2.0 h both uninduced and with aTc alone, and OD 0.5 is reached at 5.6 and 6.1 h against 3.4 h. The three repeats separate completely on this measure, which the final densities do not. Those follow the same order once growth is under way, the operating point ending at $1.98 \pm 0.10$ and full induction about a fifth down at $1.68 \pm 0.09$. Taking the glycerol away makes the delay worse instead of easing it: on the no-glycerol plates of the bottom panel, full induction needs 6.8 h to reach OD 0.5 where the uninduced culture needs 2.7 h, a delay of 2.5-fold against 1.8-fold in glycerol.

The bottom panel is the same Gen-1 induction plane as main Fig. 2b, measured without glycerol and pooled over three plates. Along the aTc = 50 $\mathrm{ng\,mL^{-1}}$ slice the mean 130 mM culture ends at OD 1.57 against 1.90 at the 16.25 mM operating point, while the zero-arabinose end of that same slice ends at 1.63 and the fully uninduced corner (no arabinose, no aTc) at 1.50. The high-arabinose end therefore reaches 83% of the operating point here, against 95% with glycerol at matched aTc, where the operating point is only 12% higher averaged over all twelve aTc levels, though it does exceed 130 mM at every one of the twelve (main Fig. 2b). What the three no-glycerol plates do not do is agree with one another on this point: the 130 mM endpoint is 58% of the operating point on one of them and 94 and 98% on the other two, so a steep roll-off at high arabinose is not a reproducible feature of the no-glycerol plane. The delay in reaching exponential growth, which every plate shows, is the part of the induction cost that does reproduce, and it is large: at the operating aTc the mean doubling time rises from 61 min without arabinose to 165 min at 130 mM, and the time to reach OD 0.5 from 3.0 to 6.7 h. It also scales with the arabinose dose instead of with induction. With aTc absent altogether the same series runs from 57 min and 2.7 h to 135 min and 6.9 h, so the arabinose axis moves growth whether or not the second inducer is present.

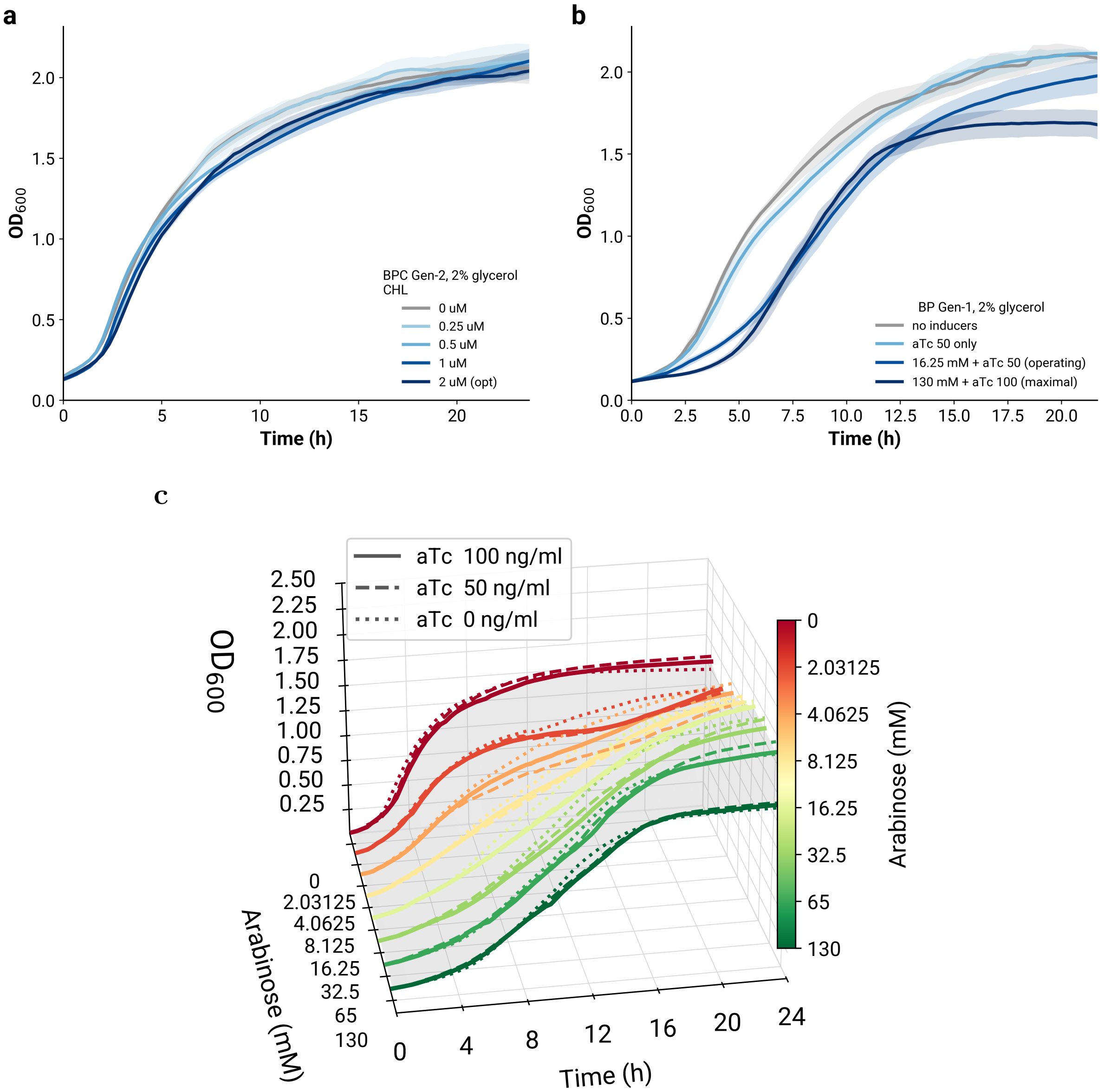


Figure S4: Growth cost of induction, both generations in 2% glycerol under the same low-inoculum protocol ($OD_{600}$ at $t = 0$ was 0.14 for Gen-2 and 0.12 for Gen-1). Top left: Gen-2 (NOM005) across the CHL ladder, mean ± SEM of four cultures; final $OD_{600}$ $2.06 \pm 0.10$ uninduced and $2.04 \pm 0.05$ at 2 μM. Top right: Gen-1 (NOM006) at four states — neither inducer, aTc 50 $ng\,mL^{-1}$ alone, the operating point (16.25 mM arabinose with aTc 50 $ng\,mL^{-1}$) and maximal induction (130 mM with aTc 100 $ng\,mL^{-1}$); mean ± SEM of three repeats to 21.7 h. Final $OD_{600}$ is $2.09 \pm 0.03$, $2.11 \pm 0.02$, $1.98 \pm 0.10$ and $1.68 \pm 0.09$. Bottom: Gen-1 without glycerol, the mean of three plates, $OD_{600}$ over 24 h at eight arabinose concentrations (0–130 mM) and three aTc concentrations (0, 50, 100 $ng\,mL^{-1}$). Line style is aTc and colour is arabinose; the grey sheet is the aTc = 100 $ng\,mL^{-1}$ surface. Axes, viewing angle and scales are those of main Fig. 2b, the same plane with 2% glycerol.

#### S2.2 Proteomic signature of the activated strain

To verify that activation rewires the cell as intended — and to read the metabolic burden directly — we compared the proteomes of the activated second-generation strain (*Pos*) and an empty-plasmid control of the same background (*Neg*) by DIA mass spectrometry ($n = 3$ each; 1,733 protein groups, of which 1,580 carry enough replicates to test). Differential abundance (log-space, median-normalized, Welch $t$-test, Benjamini–Hochberg FDR) gave 93 proteins up and 228 down ($|\log_2 \mathrm{FC}| > 1$, FDR $< 0.05$; main-text Fig. 3a).

The strain is Nissle 1917-derived, and the spectra were searched against the *E. coli* K-12 reference proteome extended with the four heterologous proteins of the circuit: Hbd and Crt from *Clostridium acetobutylicum*, FabV (Ter) from *Treponema denticola* and CinR from *Rhizobium leguminosarum*. The 1,580 testable groups are roughly a third of that reference proteome.

Three signatures stand out, all consistent with the design and its cost.

1. *The engineered pathway is expressed only when activated.* The butyrate enzymes *AtoB*, *AtoD*, *AtoA*, *AtoE*, *Hbd*, *Crt* and *FabV* (Ter), and the regulator CinR, are detected in the activated strain but absent or barely detected in the control (main-text Fig. 3b) — direct proteomic confirmation that the CHL circuit turns the pathway on.

2. *Central carbon metabolism falls, but not as blocks.* Within the TCA cycle *AcnB* ($-3.06$), *SucA* ($-1.42$), *SucC* ($-1.30$) and *GltA* ($-1.00$) pass the cutoff, while *SucB*, *SucD* and *AceEF* move in the same direction without reaching it and the alternative isoforms *AcnA* ($+0.73$) and *FumB* ($+0.78$) rise. AcnA is the stress-and-stationary-phase aconitase and AcnB the one that carries flux in exponential growth [3, 4], so the cycle is being reconfigured without being uniformly switched off.

3. *A stress response marks the burden.* Arginine biosynthesis (*ArgB*, *ArgC*, *ArgE*, *ArgG*, *ArgH*, *ArgI*; $+1.28$ to $+4.66$) is the strongest coherent induction in the dataset, and the periplasmic arginine-binding protein *ArtJ* [5, 6] rises with it ($+4.53$) — consistent with the arginine-dependent acid resistance system [7, 8], whose decarboxylase and antiporter are themselves not among the proteins detected here. Alongside it the envelope stress proteins *PspA* [9] ($+1.86$) and *BhsA* [10] ($+3.23$) are induced, and the flagellar regulon falls (*FlhD*, $-2.73$; *FliK*, $-3.07$) [11, 12]. The ribosome modulation factor *Rmf* ($-2.91$), which dimerizes ribosomes into inactive 100S particles [13, 14], falls with them.

The proteome thus independently corroborates the growth data: the activated strain carries a real but contained metabolic burden — the trade-off the graded, sub-toxic operating point is designed to manage. The volcano plot and the pathway-enzyme panel that carry these two results are main-text Fig. 3a,b; the statistics behind them are given in full in the differential-abundance table below.

#### S2.3 A motility-to-sessility proteomic signature

A fourth signature concerns how the activated cell interacts with surfaces (main-text Fig. 3c). The flagellar regulon is broadly downregulated: the master regulator FlhDC [15] is suppressed (*FlhC* detected in all three controls and absent from all three activated replicates, *FlhD* $-2.73$), pulling down twelve of the twenty-two detected flagellar proteins. The chemotaxis machinery is similarly muted; the kinase *CheA* ($-1.05$) passes the suppression cutoff, while *CheZ* and *CheW* trend downward and the receptors *Tsr* and *Tar* remain unchanged [16, 17].

Conversely, indicators of adhesion and sessility rise. The biofilm master regulator *CsgD* [12] increases ($+1.62$), and all six detected subunits of the type-1 fimbrial operon (*FimA*, *FimC*, *FimD*, *FimF*, *FimG*, *FimH*) [18] go from undetected in all three controls to detected in the activated strain, five of them in all three replicates and *FimG* in two. The auto-aggregation autotransporter Antigen 43 (*flu*) [18] also rises ($+0.73$), below the twofold cutoff applied elsewhere.

Read together, this pattern matches the canonical motility-to-sessility transition, in which the $\sigma^S$/FlhDC cascades inhibit each other and a c-di-GMP/CsgD module represses flagella while activating curli and fimbriae [11, 12]. The $\log_2$ fold changes for the flagellar, chemotaxis, curli and fimbrial proteins named above are plotted in main-text Fig. 3c.

#### S2.4 The library, and the differential-abundance table

Table S3 covers the three variants carried into the circuit. The library from which they were chosen holds 29 promoters. It was built and first reported in Li et al. [19], by site-directed mutation of the first three bases of the $P_{\text{cin}}$ operator region, where the triplet was shown to shift the threshold of the transfer function while leaving its maximum largely unchanged (their Supplementary Fig. 18). The same anchored log-space fit was applied to all 29 variants. Across the library $K_{d,\text{eff}}$ spans 0.050 to 0.883 μM, an 18× range, while $n_{\text{eff}}$ runs from 1.63 to 4.15 and the fold change stays between 55 and 97. Threshold and steepness are therefore the quantities the cin-box triplet moves; the leak is not, which is why the three deployed variants differ in where and how sharply they switch rather than in how tightly they close. Table S1 lists the three deployed variants, the unmutated operator and the variants that carry the ends of those ranges.

| Variant | cin-box | $K_{d,\text{eff}}$ (μM) | $n_{\text{eff}}$ | $\beta$ | $1/\beta$ | $R^2$ | Note |
| --- | --- | ---: | ---: | ---: | ---: | ---: | --- |
| mut20 | GTT | 0.050 | 1.63 | 0.017 | 58 | 0.995 | lowest $K_{d,\text{eff}}$ and $n_{\text{eff}}$ |
| mut21 | GAT | 0.050 | 1.87 | 0.013 | 75 | 0.996 | deployed: Crt, Hbd–Ter |
| WT | GGG | 0.052 | 1.80 | 0.015 | 69 | 0.990 | unmutated operator |
| mut4 | GCT | 0.078 | 2.30 | 0.011 | 95 | 0.991 | — |
| mut15 | TTT | 0.093 | 3.11 | 0.016 | 64 | 0.990 | — |
| mut2 | ACG | 0.103 | 2.57 | 0.012 | 85 | 0.997 | deployed: AtoDAEB |
| mut24 | CTC | 0.133 | 3.54 | 0.011 | 93 | 0.990 | deployed: CinR (LBL) |
| mut5 | CTA | 0.136 | 3.18 | 0.010 | 97 | 0.996 | highest fold change |
| mut28 | CCC | 0.200 | 4.15 | 0.013 | 79 | 0.994 | highest $n_{\text{eff}}$ |
| mut1 | AAC | 0.883 | 3.88 | 0.018 | 55 | 0.945 | highest $K_{d,\text{eff}}$, lowest fold change |

Table S1: Hill fits for ten of the 29 variants of the pCin library of Li et al. [19]: the three deployed in the circuit, the unmutated operator, and the variants carrying the ends of the $K_{d,\text{eff}}$, $n_{\text{eff}}$ and fold-change ranges. Twelve CHL doses (0–0.6 μM) per variant on a low-copy GFP reporter, fitted exactly as Table S3. Fold change is $1/\beta$.

Of 1580 testable proteins in the DIA-MS comparison of the activated second-generation strain against the empty-plasmid control, 321 pass $|\log_2 \text{FC}| > 1$ at $\text{FDR} < 0.05$: 93 up and 228 down. Table S2 lists the 15 largest changes in each direction.

| Gene | Protein | $\log_2$ FC | FDR |
| --- | --- | ---: | ---: |
| ArgI | Ornithine carbamoyltransferase subunit I | $+4.66$ | $2.1 \times 10^{-3}$ |
| ArtJ | ABC transporter arginine-binding protein 1 | $+4.53$ | $1.2 \times 10^{-3}$ |
| ArsC | Arsenate reductase | $+4.03$ | $3.8 \times 10^{-4}$ |
| ArgB | Acetylglutamate kinase | $+3.45$ | $1.1 \times 10^{-3}$ |
| ArgC | $N$-acetyl-$\gamma$-glutamyl-phosphate reductase | $+3.44$ | $8.9 \times 10^{-4}$ |
| BhsA | Multiple stress resistance protein BhsA | $+3.23$ | $4.6 \times 10^{-4}$ |
| YoaG | Protein YoaG | $+3.19$ | $5.4 \times 10^{-3}$ |
| NanM | $N$-acetylneuraminate epimerase | $+3.12$ | $1.4 \times 10^{-2}$ |
| YqcA | Flavodoxin YqcA | $+3.08$ | $5.2 \times 10^{-4}$ |
| NikA | Nickel-binding periplasmic protein | $+2.85$ | $3.1 \times 10^{-3}$ |
| YhaJ | Probable HTH-type transcriptional regulator YhaJ | $+2.69$ | $2.1 \times 10^{-3}$ |
| GlpQ | Glycerophosphodiester phosphodiesterase | $+2.52$ | $3.2 \times 10^{-4}$ |
| ArgH | Argininosuccinate lyase | $+2.34$ | $4.3 \times 10^{-4}$ |
| MalE | Maltose/maltodextrin-binding periplasmic protein | $+2.32$ | $2.5 \times 10^{-3}$ |
| ArgG | Argininosuccinate synthase | $+2.25$ | $3.8 \times 10^{-4}$ |
| FabZ | 3-hydroxyacyl-ACP dehydratase FabZ | $-3.76$ | $7.0 \times 10^{-4}$ |
| DeaD | ATP-dependent RNA helicase DeaD | $-3.70$ | $1.8 \times 10^{-3}$ |
| SdaB | L-serine dehydratase 2 | $-3.22$ | $3.7 \times 10^{-3}$ |
| MiaB | tRNA methylthiotransferase MiaB | $-3.11$ | $5.6 \times 10^{-3}$ |
| FliK | Flagellar hook-length control protein | $-3.07$ | $2.3 \times 10^{-2}$ |
| AcnB | Aconitate hydratase B | $-3.06$ | $3.2 \times 10^{-4}$ |
| Rmf | Ribosome modulation factor | $-2.91$ | $1.1 \times 10^{-3}$ |
| FlhD | Flagellar transcriptional regulator FlhD | $-2.73$ | $2.3 \times 10^{-2}$ |
| Crl | Sigma factor-binding protein Crl | $-2.73$ | $8.3 \times 10^{-3}$ |
| CysN | Sulfate adenylyltransferase subunit 1 | $-2.71$ | $9.0 \times 10^{-3}$ |
| LipA | Lipoyl synthase | $-2.52$ | $7.2 \times 10^{-4}$ |
| Add | Adenosine deaminase | $-2.49$ | $1.3 \times 10^{-2}$ |
| QueA | S-adenosylmethionine:tRNA ribosyltransferase | $-2.44$ | $1.9 \times 10^{-3}$ |
| TtcA | tRNA-cytidine(32) 2-sulfurtransferase | $-2.28$ | $8.4 \times 10^{-3}$ |
| AlaC | Glutamate-pyruvate aminotransferase AlaC | $-2.24$ | $3.8 \times 10^{-3}$ |

Table S2: The 15 most strongly increased and the 15 most strongly decreased proteins in the activated second-generation strain against the empty-plasmid control (DIA-MS, $n = 3$ per group, Welch $t$-test with Benjamini–Hochberg correction). Positive $\log_2$ FC is higher in the activated strain. The Protein column reproduces the annotation of the search database; no assignment was made here.

#### S2.5 The promoter library and its transfer function

Each cin-box variant was characterized on a low-copy GFP reporter as a function of inducer $x$. The steady-state expression of a CinR-activated promoter is the Hill equation

$$\mathrm{GFP}(x) \;=\; \rho\left(\beta + (1-\beta)\,\frac{x^{n_{\mathrm{eff}}}}{K_{d,\mathrm{eff}}^{n_{\mathrm{eff}}} + x^{n_{\mathrm{eff}}}}\right), \tag{S32}$$

with maximal expression $\rho$, basal (leak) fraction $\beta \in (0,1)$, half-activation $K_{d,\mathrm{eff}}$, and effective Hill coefficient $n_{\mathrm{eff}}$. Equation (S32) is identical to the empirical form $a\,[(x/k)^n + b]/[1 + (x/k)^n]$ under the identification $(\rho, \beta, K_{d,\mathrm{eff}}, n_{\mathrm{eff}}) = (a, b, k, n)$.

Because the response spans several decades, fits were performed on $\log_{10}\mathrm{GFP}$ and were *anchored at the OFF level* ($x = 0$, where $\mathrm{GFP}(0) = \rho\beta$), so that $\beta$ and the fold change $1/\beta$ reflect the measured baseline in place of an extrapolation. The reference inducible systems were fitted identically.

| System | inducer | $\rho$ (a.u.) | $K_{d,\mathrm{eff}}$ | $n_{\mathrm{eff}}$ | $\beta$ | $1/\beta$ | ON/OFF | $R^2$ | fit range |
|---|---|---|---|---|---|---|---|---|---|
| $p_{\mathrm{TetO}}$ | aTc ($\mathrm{ng\,mL^{-1}}$) | $5.5 \times 10^5$ | 1.374 | 1.55 | 0.0079 | 127 | 138 | 0.9994 | all 12 doses |
| $p_{\mathrm{BAD}}$ | L-arabinose (mM) | $9.8 \times 10^4$ | 3.916 | 1.38 | 0.0122 | 82 | 80 | 0.9967 | $\leq 32.5$ mM |
| $p_{\mathrm{CinR}}$ mut21 (GAT) | CHL (μM) | $1.4 \times 10^5$ | 0.050 | 1.87 | 0.0133 | 75 | 101 | 0.9959 | all doses |
| $p_{\mathrm{CinR}}$ mut2 (ACG) | CHL (μM) | $1.6 \times 10^5$ | 0.103 | 2.57 | 0.0118 | 85 | 113 | 0.9972 | all doses |
| $p_{\mathrm{CinR}}$ LBL (CTC) | CHL (μM) | $1.5 \times 10^5$ | 0.133 | 3.54 | 0.0107 | 93 | 178 | 0.9902 | all doses |
| $pL(hrtO)$ HBL (VK193) | heme (μM) | $2.0 \times 10^5$ | 4.30 | 1.60 | 0.0559 | 18 | 17 | 0.9909 | all 8 doses |
| $pL(hrtO)$ LBL (VK194) | heme (μM) | $1.3 \times 10^5$ | 4.65 | 2.14 | 0.0294 | 34 | 35 | 0.9947 | all 8 doses |

Table S3: Hill parameters [Eq. (S32)] from log-space fits anchored at the OFF level, with the coefficient of determination in log space and the dose range entering each fit. $\rho$ values are in arbitrary fluorescence units of *independent* experiments and are not directly comparable across systems; the comparable quantities are $K_{d,\mathrm{eff}}$, $n_{\mathrm{eff}}$, $\beta$ and the fold change. The $p_{\mathrm{BAD}}$ fit is restricted to doses up to 32.5 mM, because output falls again above that. The two $pL(hrtO)$ rows are flow-cytometry medians of the high- and low-basal heme sensors drawn in main-text Fig. 4c, fitted the same way; the gain in dynamic range is carried entirely by $\beta$, which falls from 5.6 to 2.9%, while $K_{d,\mathrm{eff}}$ is unchanged. The two heme fits carry standard errors of $\pm 1.1$ and $\pm 0.8$ μM on $K_{d,\mathrm{eff}}$ respectively.

A drop-in CHL replacement must reproduce the *function* of each reference promoter: (i) a tight OFF (low $\beta$) to suppress basal pathway expression; (ii) a dynamic range of the same order as the reference; and (iii) a ceiling below the toxic level. All three cin-box variants satisfy (i) ($\beta \approx 1\%$) and (ii) (75–93-fold, in the band of $p_{\mathrm{BAD}}$ and $p_{\mathrm{TetO}}$); the dose–responses and their fits are in Fig. S5. They differ in steepness and threshold: mut21 is the most sensitive ($K_{d,\mathrm{eff}} = 0.05$ μM), mut2 the steeper of the two output promoters ($n_{\mathrm{eff}} = 2.6$), and LBL the latest-switching, steepest and highest dynamic-range variant ($K_{d,\mathrm{eff}} = 0.13$ μM, $n_{\mathrm{eff}} = 3.5$, ON/OFF$= 178$). The pairing follows from these properties: mut21 replaces $p_{\mathrm{TetO}}$ with a deliberately reduced ceiling, turning the strongest promoter *down*, away from toxicity; mut2 replaces the graded $p_{\mathrm{BAD}}$ with a near-digital switch; and the tight LBL drives the regulator.

Normalizing each system onto $x/K_{d,\mathrm{eff}}$ collapses the five dose–responses onto a common switching curve (Fig. S6): the engineered CHL promoters match the references in dynamic range and steepness while sitting at distinct, well-separated thresholds.

While Equation (S32) characterizes the baseline parameters of the isolated reporter, the promoter in the fully integrated working strain operates within a fundamentally different molecular context: it exists at a higher plasmid copy number and responds to a regulator that drives its own expression. Consequently, the effective activation threshold ($K_{d,\text{eff}}$) and the steepness of the response do not transfer directly, but are dynamically reshaped by this cellular environment. This context dependency explains why the fitted activation threshold in the integrated system ($K_{d,\text{eff}} \approx 0.6$ μM CHL) sits several-fold above that of the low-copy reporter ($K_{d,\text{eff}} \approx 0.1$ μM). The following two sections quantify the impact of these two contextual effects.

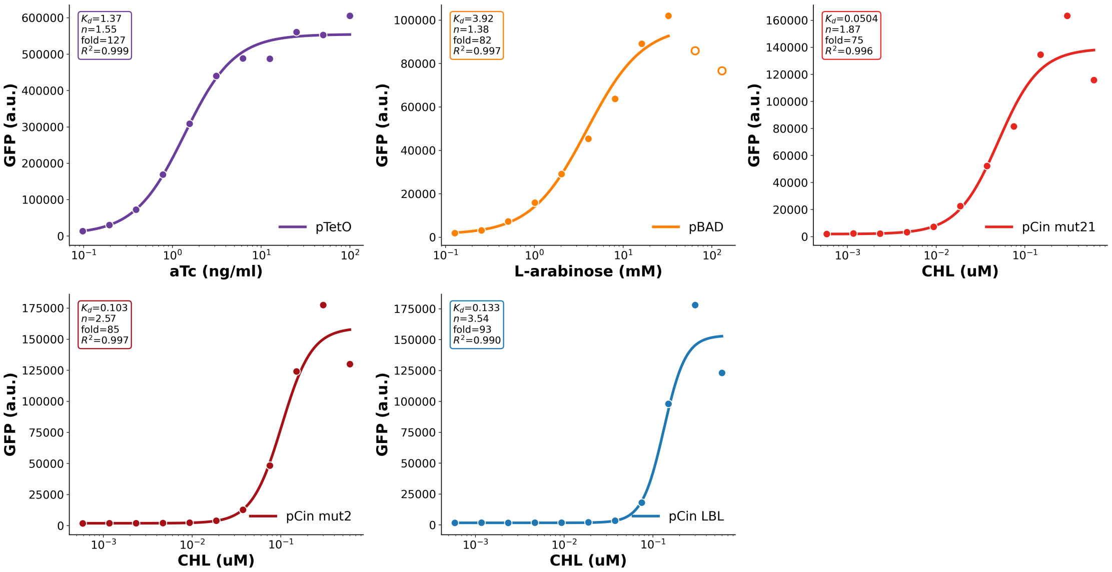



Figure S5: Dose–responses and Hill fits [Eq. (S32)] for the two reference systems ($p_{\text{TetO}}$, $p_{\text{BAD}}$) and the three deployed CHL-driven $P_{\text{cin}}$ promoters (mut21 and mut2, which drive the pathway, and LBL, which drives CinR). Open symbols on $p_{\text{BAD}}$ are the toxic roll-off points above 32.5 mM arabinose, which are shown but excluded from the fit.

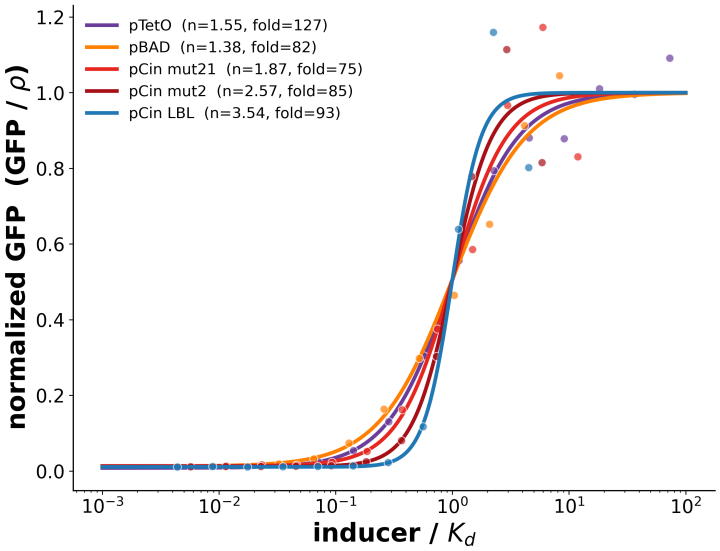



Figure S6: The five systems collapse onto a common curve when plotted against the rescaled input $x/K_{d,\text{eff}}$, indicating comparable switching behavior.

#### S2.6 The shunt: transcription-factor titration by decoy cin-boxes

The deployed circuit carries the cin-box in many copies — the three output promoters, the regulator promoter, and their plasmid copy number. Every copy is a binding site for active

CinR and therefore a *decoy* that competes with any single promoter for the regulator; this transcription-factor titration is the molecular “shunt”.

Crucially the decoys are not inert sponges: they are the *productive* cin-box promoters themselves, each driving a distinct enzyme module of the butyrate pathway (*AtoDAEB*, *Crt*, *Hbd*, *Ter*) in addition to the regulator. Titration is therefore an *intrinsic and unavoidable* consequence of placing a multi-enzyme pathway under a single regulator distributed over many operators — and this distribution is expected to favor the graded response we observe. For a multi-step pathway this is the desired behavior: balanced, dose-graded expression of all enzymes, hence balanced metabolic flux, in place of an all-or-none latch that could decouple enzyme stoichiometry.

Writing conservation for total active regulator $T_{\text{tot}}$, partitioned between free regulator $a$ and $D$ decoy sites of dissociation constant $K_{d,\text{dec}}$,

$$T_{\text{tot}} = a + D \frac{a}{K_{d,\text{dec}} + a}, \tag{S33}$$

the free regulator available to a productive promoter is buffered: $a$ stays low until $T_{\text{tot}}$ exceeds the decoy capacity, then rises steeply. Substituting $a$ into Eq. (S32) shifts the half-activation upward and increases the apparent steepness. For $K_{d,\text{dec}} \ll a$ the effective threshold scales as

$$\boxed{K_{d,\text{eff}}^{\text{sys}} \approx K_{d,\text{eff}} \left(1 + \frac{D}{K_{d,\text{dec}}}\right).} \tag{S34}$$

Reconciling the low-copy reporter ($K_{d,\text{eff}} \approx 0.1$ µM) with the fitted in-system half-activation ($K_{d,\text{eff}} \approx 0.6$ µM, Fig. S8) requires a decoy buffering factor of order 6, i.e. a decoy capacity of about 1 µM-equivalent (Fig. S7). The same titration raises the apparent Hill coefficient over this range, from 2.6 to 4.4, which matches the apparent steepness measured in the integrated system ($n = 4.4$). The shunt thus both *positions* the half-activation near 0.6 µM and *sharpens* the OFF→ON transition.

We treat $D$ as a single lumped parameter inferred to place the threshold at the measured half-activation; it is not measured independently here, and Eq. (S34) is used only to show that the observed shift is consistent with the known copy number of cin-boxes in the design.

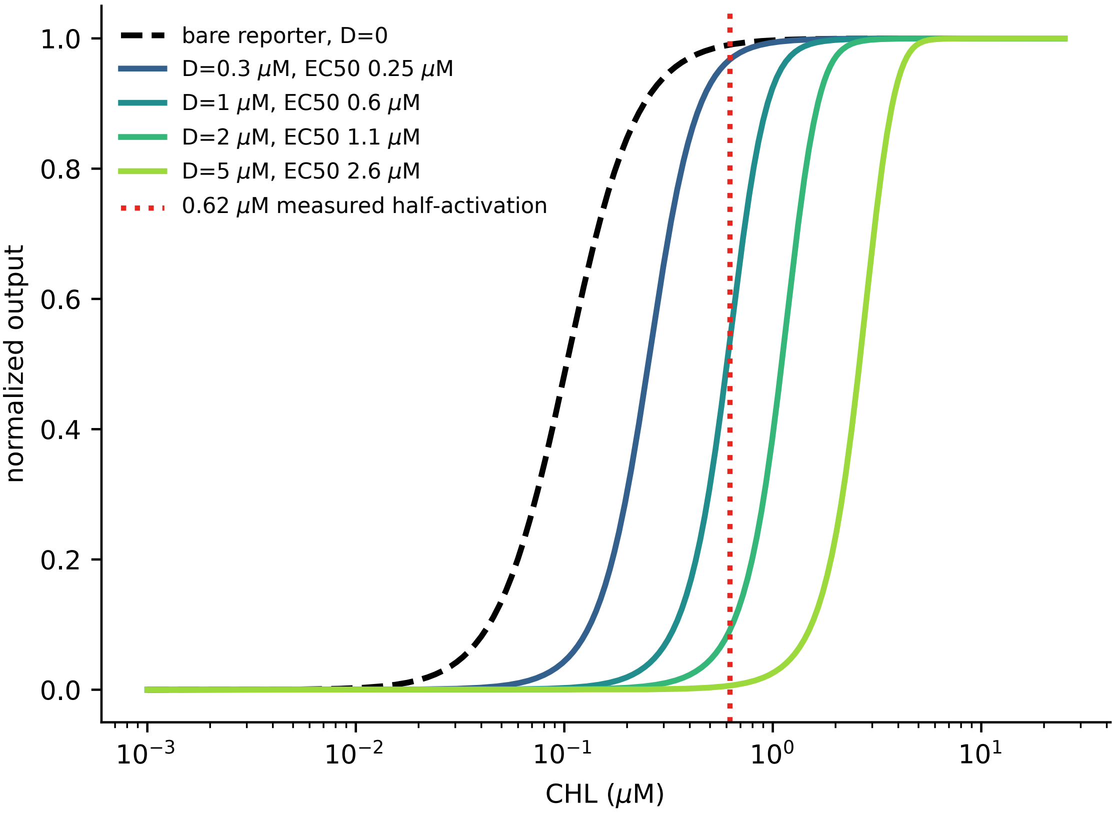


Figure S7: Decoy “shunt” [Eq. (S33)]. Increasing the decoy capacity $D$ shifts the single-reporter response toward the fitted in-system half-activation and steepens it. The bare reporter ($D = 0$) switches several-fold below it; the effective EC50 reaches 0.6 µM at $D \approx 1.0$ µM, over which range the apparent Hill coefficient rises from 2.6 to 4.4, matching the steepness measured in the integrated system. The shift moves the operating point off the flank on which high inducer concentrations become toxic.

#### S2.7 Positive feedback at the regulator node

CinR is expressed from a cin-box promoter, $p_{\mathrm{CinR}}(\mathrm{LBL})$; since CinR activates cin-box promoters, this closes a positive autoregulatory loop, CHL $\rightarrow$ active CinR $\rightarrow$ $p_{\mathrm{CinR}}(\mathrm{LBL})$ $\rightarrow$ more CinR. LBL was chosen for this node because it is the tightest, latest-switching variant (Table S3): a leaky regulator promoter would seed basal CinR and let the loop self-trigger without CHL, whereas LBL’s low $\beta$ keeps the loop off in the absence of input and its intermediate strength sets the loop gain.

Treating the regulator at quasi-steady state with first-order dilution, the normalized regulator level $R$ obeys a balance between autoactivated production and removal,

$$\underbrace{\beta_L + G\, s(x)\, \frac{R^{n_L}}{1 + R^{n_L}}}_{\text{production}} = \underbrace{R}_{\text{dilution}}, \tag{S35}$$

where $s(x) \in [0, 1]$ is the CHL-dependent activation of CinR, $\beta_L$ and $n_L$ are the leak and Hill coefficient of $p_{\mathrm{CinR}}(\mathrm{LBL})$, and $G$ is the lumped loop gain set by the LBL strength and dilution. Steady states are intersections of the production curve with the dilution line (Fig. S8, left): for low gain there is a single intersection (*monostable*, graded response), whereas above a critical gain the sigmoidal production crosses the line three times, giving two stable states and hysteresis (*bistable*).

Bistability requires three conditions to hold simultaneously in Eq. (S35). The first is cooperative autoactivation, $n_L > 1$; a non-cooperative loop is monotone-concave and crosses the dilution line once. LBL is the steepest variant in the library ($n_L \approx 3.5$, Table S3), so this condition is met. The second is a loop gain above the saddle-node threshold, $G\,s(x) > G_{\mathrm{crit}}(n_L, \beta_L)$, at which the production curve becomes tangent to the dilution line. The third is weak titration: the decoy shunt of the previous section clamps free regulator across the activation window, which flattens the effective production curve and raises $G_{\mathrm{crit}}$, so abundant decoys move the circuit out of the bistable region.

The measured response is steep. Butyrate rises from $0.40 \pm 0.06$ to $9.03 \pm 0.35$ mM between 0 and 2 μM CHL and is described by a single Hill response with apparent $n = 4.4$ ($K_{d,\mathrm{eff}} = 0.62$ μM, $R^2 = 0.95$ over the twelve injections; Fig. S8, right), most of the rise falling between 0.5 and 1 μM. A dose–response measured at a single timepoint is single-valued and shows no latch, but it cannot exclude one either: separating a steep monostable response from a bistable one requires approaching the same CHL level from the ON and from the OFF side, which we did not do. $G$ is a lumped parameter and the in-cell loop gain is not measured here, so where this circuit sits relative to $G_{\mathrm{crit}}$ is not established by these data.

The positive loop is retained to amplify the output; it is not used to switch. Once the decoy threshold is crossed, self-reinforcing production raises the ON level a tight, low-leak regulator promoter can reach, which a feed-forward design would otherwise obtain only from a strong and correspondingly leaky promoter.

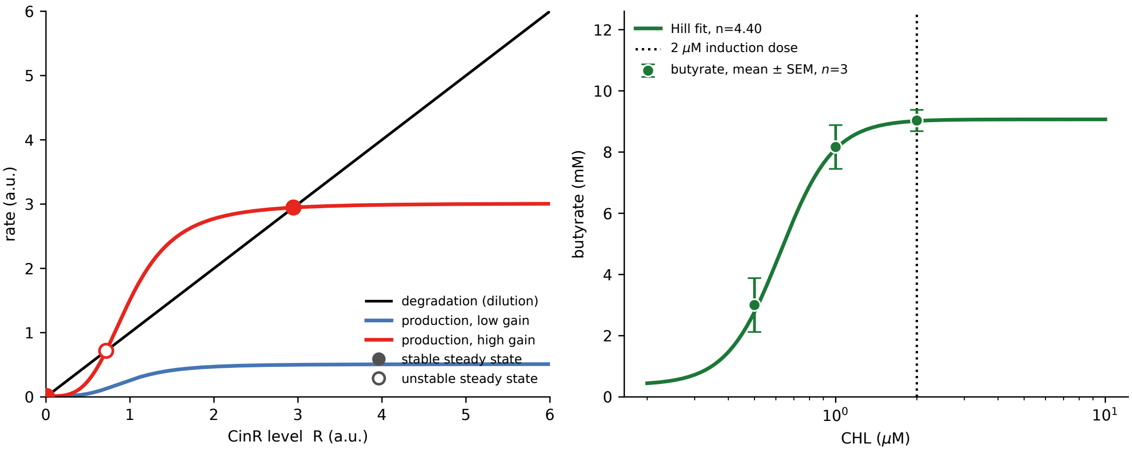


Figure S8: Regulator autoregulation [Eq. (S35)]. Left: rate balance at 2 μM CHL — low gain gives one steady state (monostable), high gain three (bistable; open circle unstable). Right: measured butyrate output versus CHL, mean ± SEM of three colonies at 23 h, with a single Hill response fitted to all twelve injections (apparent $n = 4.4$, $K_{d,\mathrm{eff}} = 0.62$ μM). The transition is sharp and essentially complete by 2 μM; a single-timepoint dose–response cannot by itself distinguish a steep monostable response from a bistable one.

#### S2.8 Synthesis: three mechanisms, one transfer function

The three mechanisms act on different features of a single transfer function.

1. **Promoter selection** sets the OFF leak, the sub-toxic ceiling, and the intrinsic steepness of each promoter [Eq. (S32), Table S3].

2. **The decoy shunt** — intrinsic, because the decoys are the pathway's own enzyme promoters — sets *where* the switch sits along the CHL axis ($K_{d,\mathrm{eff}} \approx 0.6$ μM), buffers it, and is expected to favor the graded response required for balanced multi-enzyme flux [Eqs. (S33)–(S34)].

3. **The autoregulatory loop** amplifies and accelerates the ON transition while the response remains graded over the range measured [Eq. (S35)].

Together they convert the fragile, near-toxic two-inducer titration of the first generation into a single-input switch that turns on fast and is operated at a defined, sub-toxic point.

#### S2.9 Design concept

The first-generation butyrate strain placed the biosynthetic pathway under two orthogonal inducible promoters, $p_{\mathrm{TetO}}$ (anhydrotetracycline, aTc) and $p_{\mathrm{BAD}}$ (L-arabinose), and was operated at a deliberately *sub-maximal* optimum: 16.25 mM arabinose with 50 $\mathrm{ng\,mL^{-1}}$ aTc. Output above this point is counter-productive, since both growth and reporter signal decline at higher induction (Fig. S9), so the working point sat on the steep flank of two graded dose–responses and had to be titrated carefully.

The second generation collapses control onto a *single* small-molecule input (CHL) acting through one transcriptional activator, CinR. CinR drives a family of synthetic cin-box promoter variants, each re-tuned in threshold and strength, so that one input actuates the whole pathway with a fixed internal hierarchy in place of two independently dialed channels. Three variants fill three roles: a tight variant $p_{\mathrm{CinR}}$(LBL) expresses the regulator CinR itself; a steep variant mut2 (cin-box ACG) drives the *AtoDAEB* module; and a sensitive variant mut21 (cin-box GAT) drives the *Crt* and *Hbd–Ter* modules.

The second-generation circuit is entirely governed by the *cin* quorum-sensing signal, 3-hydroxy-C14:1-homoserine lactone (3OHC14:1-HSL, hereafter CHL). Because the receiver strain lacks a CHL synthase, this signal is supplied strictly *in trans* by CinI from the partner strain during co-culture. The circuit is housed in the NOM005 chassis — an *Escherichia coli* Nissle 1917 derivative harboring four metabolic deletions ($\Delta$*frdA*, $\Delta$*ldhA*, $\Delta$*adhE*, $\Delta$*pta*). This background deliberately omits the genomic *tetR* integration required by the first generation, as eliminating the aTc input channel renders it obsolete.

The genetic architecture comprises four transcription units, all activated by the single CinR–CHL complex and distributed across the same three-plasmid configuration used previously. Specifically, the *AtoDAEB* operon is driven by $P_{\mathrm{cin}}$(mut2) on a high-copy plasmid; *Crt* is expressed from $P_{\mathrm{cin}}$(mut21) on a medium-copy plasmid; and the *Hbd–Ter* operon is driven by $P_{\mathrm{cin}}$(mut21) on a low-copy plasmid. The fourth unit expresses the CinR regulator itself from the $P_{\mathrm{cin}}$(LBL) promoter. Because CinR targets *cin*-box operators, this configuration creates a positive autoregulatory loop, whose dose–response across the functional operating range we characterize below. By consolidating the control layer into a single intercellular signal, a single regulator, and a single promoter family, this architecture allows the entire metabolic pathway to be dynamically commanded by a partner cell in place of an exogenous chemical inducer.

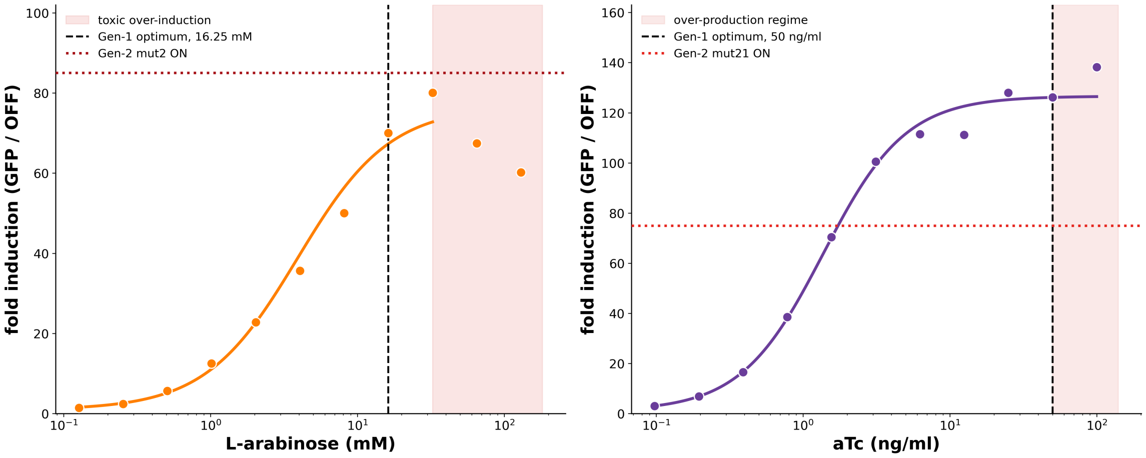


Figure S9: First- versus second-generation operating logic (fold induction, GFP/OFF). First-generation optima (16.25 mM, 50 ng $mL^{-1}$) sit near the toxic high-induction band; the second-generation promoters provide a capped, switch-like ON.

### S3 The heme sensor and the assembled consortium: full kinetics, chassis choice, flow-cytometry QC, composition and burden

#### S3.1 The two induction protocols, and the datasets measured under them

Butyrate was measured under two induction protocols, and the comparison between them is the point of this section. The standard protocol induces at mid-log, $OD_{600}$ 0.6–0.8, and is the one of Bai and Mansell [20] used for main-text Fig. 2; immediate activation puts the inducer in at $OD_{600}$ 0.1, and is the one the co-cultures run, since a consortium is diluted and induced together. At the same 2 μM CHL the two do not reach the same titer: butyrate is level at a day, $9.03 \pm 0.35$ against $9.61 \pm 0.46$ mM, and by 44–48 h the standard protocol has moved only to $9.71 \pm 0.38$ mM while immediate activation reaches $18.85 \pm 0.54$ mM. Numbers taken under the two protocols are therefore not interchangeable, and the consortium is compared against the immediate-activation series. Several configurations were run alongside these, to check that the measurement and the basis it is normalized on hold up. The receiver was measured on its own, under both protocols and across a CHL dose series; mixed 1:1 with an empty partner carrying no circuit, with CHL supplied directly, so that biosynthesis is driven without any sender; mixed with the sender and with the controller, which are the series of main-text Fig. 5; and as strains lacking the pathway altogether. The empty-partner cultures give the widest window the pathway has, 34.04 mM at 48 h with CHL against 0.65 mM without it, and the pathway-free strains give no detectable butyrate at all (every injection $< 0.099$ mM). Across these configurations the measurements agree wherever they overlap, which is what lets the consortium series be read against the receiver's own capacity in place of a separate standard.

For LC–MS quantification, standard curves (0–25 mM in LB) were fitted using $1/x^2$ weighting. Injection-order drift was corrected against the fourteen interspersed quality-control samples, whose coefficient of variation falls from 9.03% to 4.07% on the reported concentrations. Back-calculated accuracy remains within $\pm 20\%$ from 0.25 mM upward (whereas the 0.1 mM standard read 57% low), establishing 0.25 mM as the strict limit of quantification (LOQ). Consequently, OFF-state measurements near or below this LOQ are treated qualitatively to derive linear accumulation rates and not absolute fold-changes.

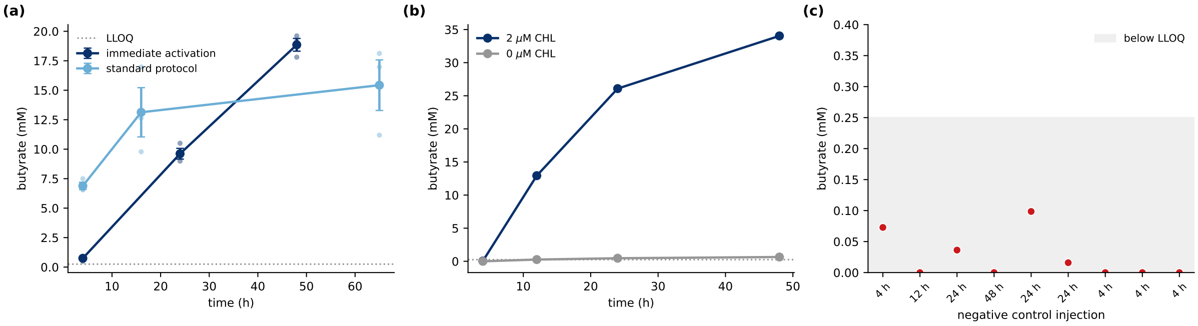


Figure S10: The measured butyrate datasets. **(a)** BP Gen-2 monoculture at 2 μM CHL under both induction protocols; open points are individual colonies, the line is the mean with SEM **(b)** BP Gen-2 co-cultured 1:1 with an empty partner strain, with CHL supplied directly, at 2 and 0 μM. **(c)** Negative controls. The dotted line and shaded band mark the limit of quantification, 0.25 mM.

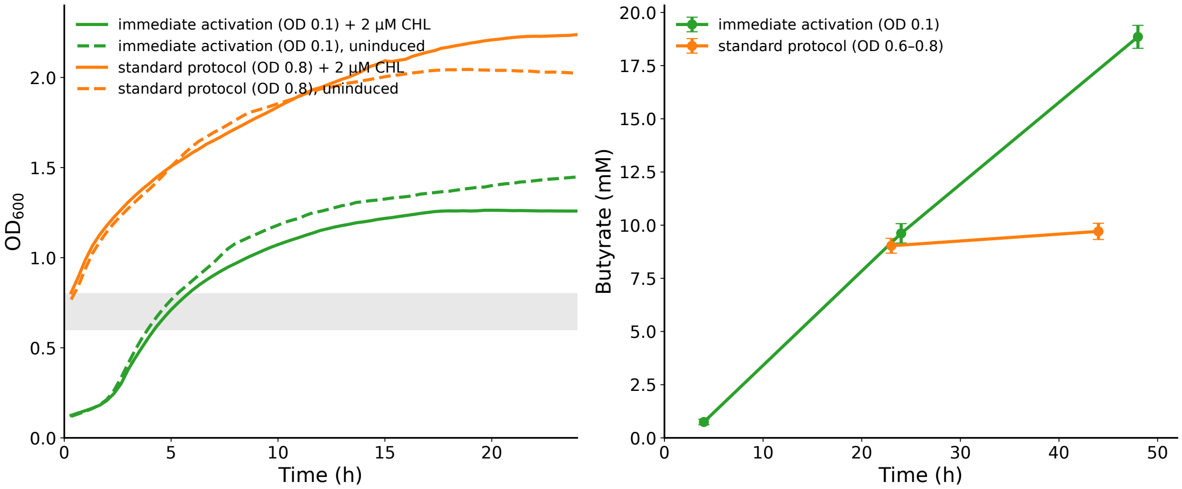


Figure S11: **(a)** Growth from the two starting states, initial $OD_{600}$ 0.1 and 0.8, in LB with 2% glycerol, at 2 μM CHL and uninduced; the band marks the OD 0.6–0.8 at which the standard protocol induces. **(b)** Butyrate from the same two protocols at 2 μM CHL, mean ± SEM over $n = 3$ colonies. Immediate activation ends the run at the lower optical density and the higher titer.

| *Endpoint titer, mean ± SEM over $n = 3$ colonies* | | |
|---|---|---|
| Generation | Condition | Butyrate (mM) |
| BP Gen-1, 24 h | arabinose 0 mM, aTc 0 $\mathrm{ng\,mL^{-1}}$ | $2.40 \pm 0.16$ |
| | arabinose 16.25 mM, aTc 0 $\mathrm{ng\,mL^{-1}}$ | $3.14 \pm 0.60$ |
| | arabinose 0 mM, aTc 50 $\mathrm{ng\,mL^{-1}}$ | $6.83 \pm 0.66$ |
| | arabinose 16.25 mM, aTc 50 $\mathrm{ng\,mL^{-1}}$ | $10.63 \pm 0.37$ |
| | arabinose 130 mM, aTc 100 $\mathrm{ng\,mL^{-1}}$ | $10.08 \pm 0.71$ |
| BP Gen-2, 23 h | CHL 0 μM | $0.40 \pm 0.06$ |
| | CHL 0.5 μM | $3.00 \pm 0.88$ |
| | CHL 1 μM | $8.17 \pm 0.72$ |
| | CHL 2 μM | $9.03 \pm 0.35$ |

| *Two-way ANOVA on the Gen-1 $2 \times 2$* | | |
|---|---|---|
| Effect | $F(1, 8)$ | $p$ |
| aTc | 148.89 | $1.9 \times 10^{-6}$ *** |
| arabinose | 21.66 | $1.6 \times 10^{-3}$ ** |
| aTc × arabinose | 9.75 | $1.4 \times 10^{-2}$ * |

| *Welch two-sample tests* | | |
|---|---|---|
| Comparison | $t$ | $p$ |
| Gen-1 uninduced vs fully induced | $-20.58$ | $4.2 \times 10^{-4}$ *** |
| Gen-1 fully induced vs maximal dose | 0.70 | 0.54 ns |
| Gen-1 uninduced vs aTc alone | $-6.56$ | $1.7 \times 10^{-2}$ * |
| Gen-1 uninduced vs arabinose alone | $-1.20$ | 0.34 ns |
| Gen-2 0 vs 2 μM CHL | $-24.41$ | $1.2 \times 10^{-3}$ ** |
| Gen-2 0.5 vs 1 μM CHL | $-4.56$ | $1.1 \times 10^{-2}$ * |
| ON: Gen-1 vs Gen-2, 24 against 23 h | 3.18 | $3.4 \times 10^{-2}$ * |
| ON: Gen-1 vs Gen-2, both at 24 h | 1.74 | 0.16 ns |
| OFF: Gen-1 vs Gen-2 uninduced | 11.45 | $2.6 \times 10^{-3}$ ** |
| Gen-2 standard vs immediate protocol | $-1.02$ | 0.37 ns |

| *Derived* | | |
|---|---|---|
| ON/OFF window | Gen-1 4.4× | Gen-2 22.7× |
| Leak as % of own maximum | Gen-1 22.5% | Gen-2 4.4% |

Table S4: Statistics behind the two receiver generations, drawn in main-text Fig. 2e. Titers are LC–MS endpoints after QC normalization and media-blank subtraction. The ANOVA is a balanced fixed-effects model on the $2 \times 2$ arabinose × aTc design, computed from cell means; the Welch tests are two-sided and unpaired. Significance is marked beside each $p$: $***$ for $p < 0.001$, $**$ for $p < 0.01$, $*$ for $p < 0.05$ and ns otherwise.

#### S3.2 Working window of the controller in the consortium, by controller:receiver ratio

The controller reads two inputs at once, heme driving CHL synthesis and butyrate driving its destruction, so the question for the design is how much butyrate it takes to hold off a given heme, and whether that depends on how the consortium is seeded. Dosing both on a grid answers it: the butyrate that offsets 12.5 µM heme rises with the share of controller in the culture, 12.9 mM at 2:1 against 7.9 mM at 1:2, and falls with time at a fixed seeding, 15.0 mM at 4 h to 6.1 mM at 48 h at 2:1, as the two-step butyrate relay sharpens while the heme branch does not. Those 6–15 mM sit inside what the receiver makes, about 9 mM in the open-loop consortium at 48 h, so the controller has authority over the range the consortium actually reaches. The two inputs are not interchangeable within it: heme saturates well below the top of its range while butyrate stays graded to full repression by 50–100 mM (Figs. S13–S16). Butyrate is supplied from outside here and the receiver reports through GFP in place of the pathway, so the loop is open.

The surface for the controller-rich 2:1 seeding is given here, on the same $z$ scale as the two panels of main-text Fig. 4h. Butyrate represses monotonically and the repression is complete by 50–100 mM, as at 1:1 and 1:2.

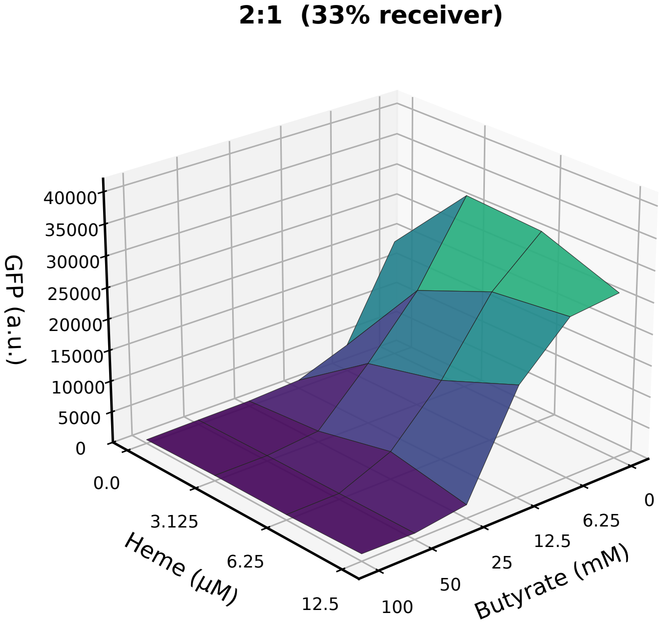



Figure S12: Receiver GFP over heme × butyrate at 12 h, seeded controller:receiver 2:1. Same surface, view and $z$ scale as the two panels of main-text Fig. 4h.

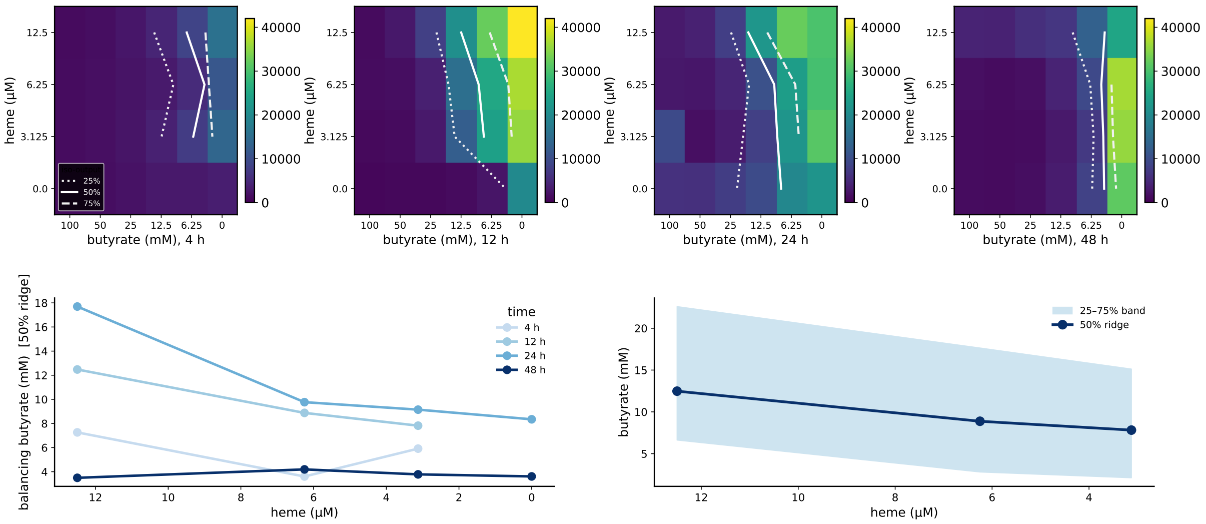


Figure S13: Heme–butyrate balance for the controller + receiver consortium seeded 1 : 1. Top, receiver GFP median over the heme × butyrate grid at each timepoint, with the 25, 50 and 75% iso-output contours; the 50% contour is the balance ridge. Bottom left, the balance ridge against heme at each timepoint. Bottom right, the 25–75% transition band at 12 h. The band is where the circuit is working: inside it the receiver's output still follows a change in heme, so it marks the butyrate concentrations over which the controller retains authority. Outside it the output is saturated in one direction or the other and neither input moves it.

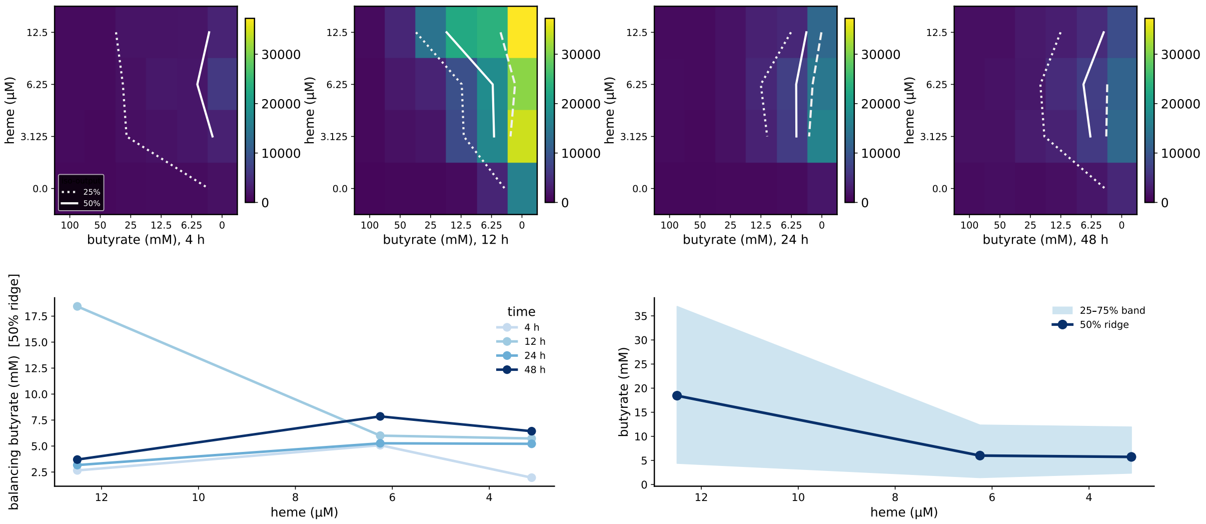


Figure S14: The same construction for the receiver-rich 1 : 2 seeding. The ridge sits at lower butyrate throughout, consistent with a weaker loop.

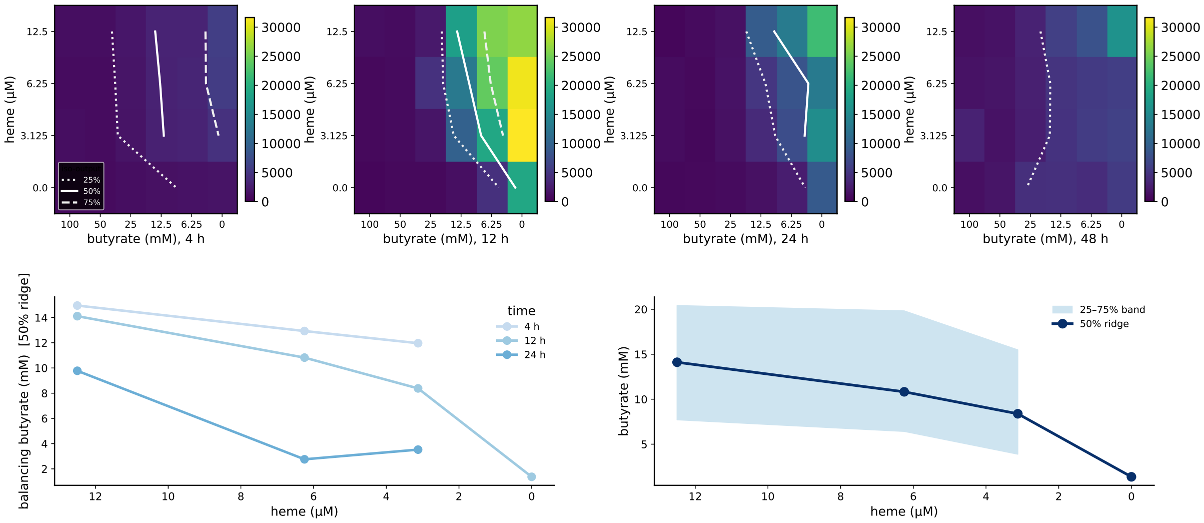


Figure S15: The same construction for the controller-rich 2:1 seeding, which carries the ridge at the highest butyrate of the three.

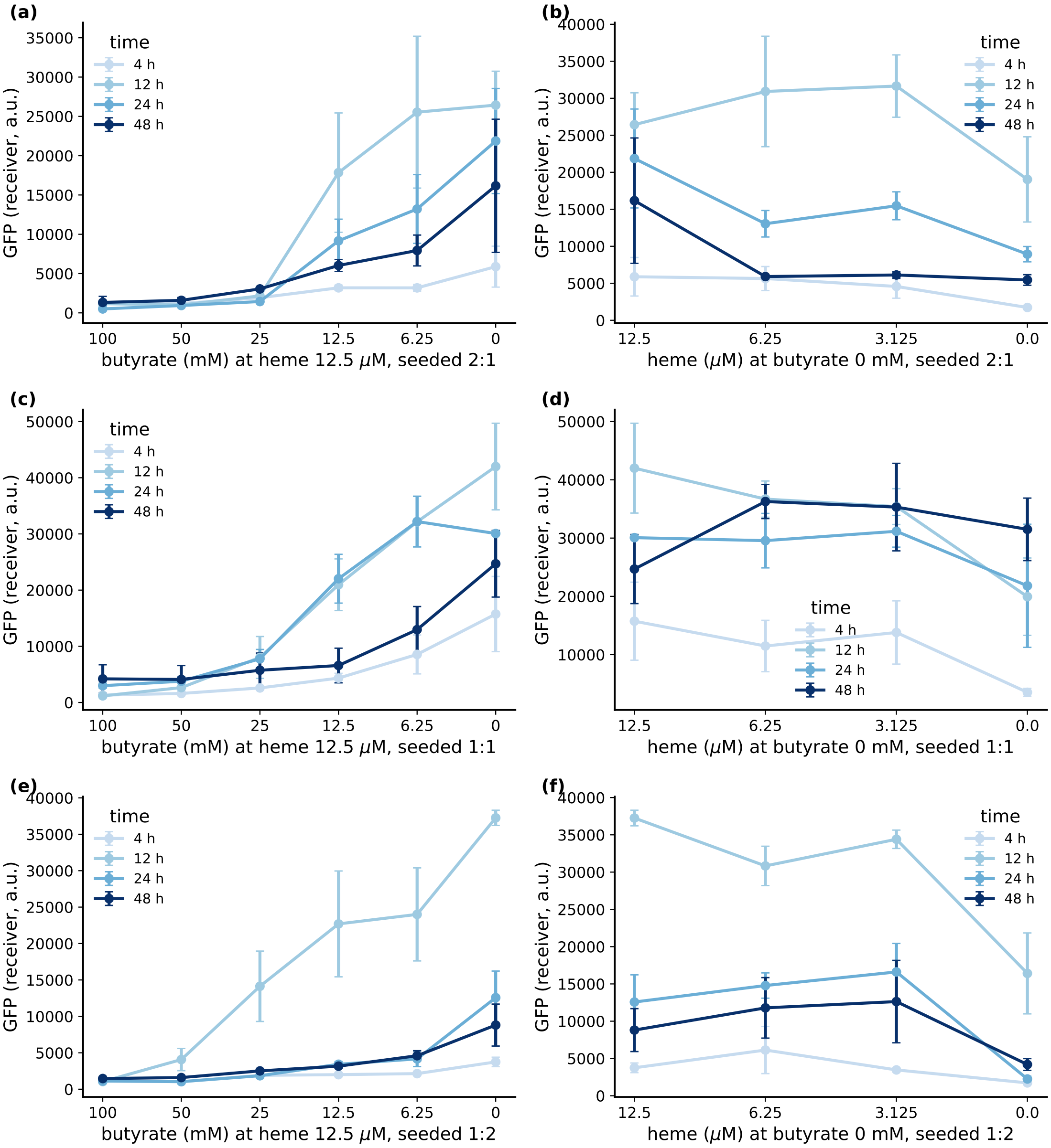


Figure S16: One-dimensional slices through the landscapes of Figs. S13–S15, for the three seeding ratios. **(a,c,e)** Receiver GFP against butyrate at 12.5 μM heme, seeded 2:1, 1:1 and 1:2. **(b,d,f)** Receiver GFP against heme with no butyrate, same order. Points are means over replicate wells with the SEM

#### S3.3 The two inputs as a surface, one timepoint at a time

The same plate read as surfaces puts both inputs on one figure: receiver GFP against butyrate and heme together, one figure per timepoint and one panel per seeded ratio (Figs. S17–S19), on a $z$ scale shared across all four. Heme saturates well below the top of its range while butyrate falls monotonically at every heme level and every ratio, fully repressed by 50–100 mM. At 4 h the receiver is largely not yet green, and by 24–48 h it has fallen to 2–22% of the population (Section S3.9), so only 12 h carries both a green receiver and a substantial one.

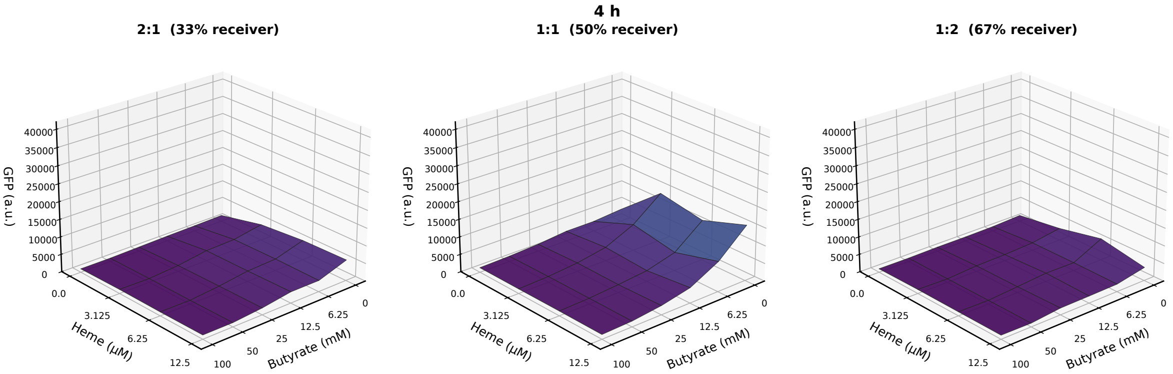


Figure S17: Receiver GFP over the heme × butyrate grid at 4 h, for the three seeded controller:receiver ratios. $z$ is the median GFP of the mCherry+ receiver, on a scale shared with Figs. S18–S19.

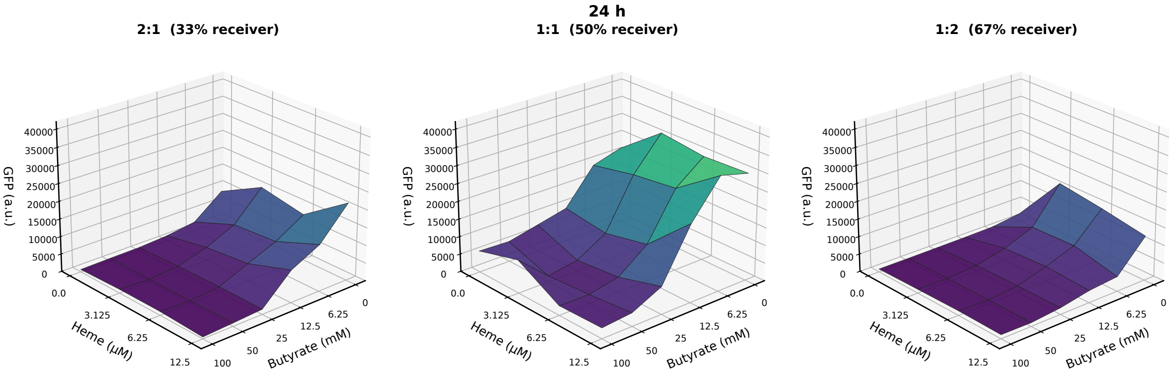


Figure S18: The same surfaces at 24 h. The receiver is green but by now a minority of the culture.

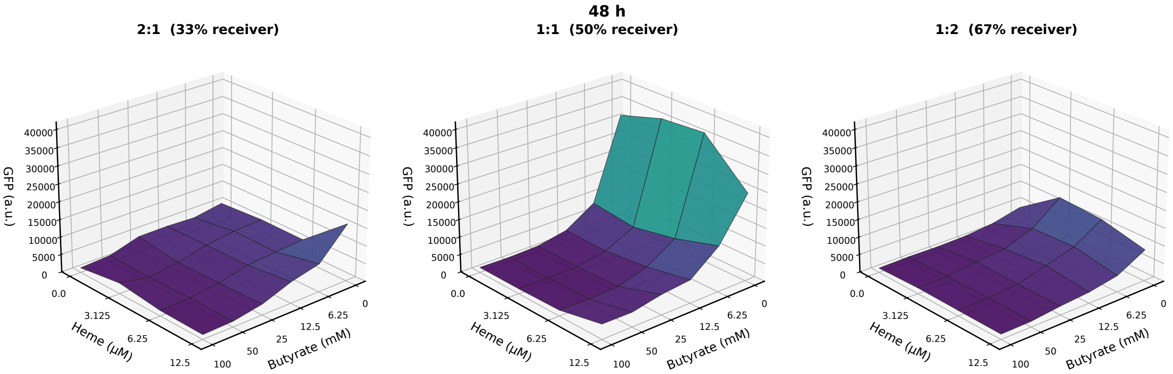


Figure S19: The same surfaces at 48 h, where the response survives only in the highest heme column.

#### S3.4 Heme sensor: complete kinetics for both designs

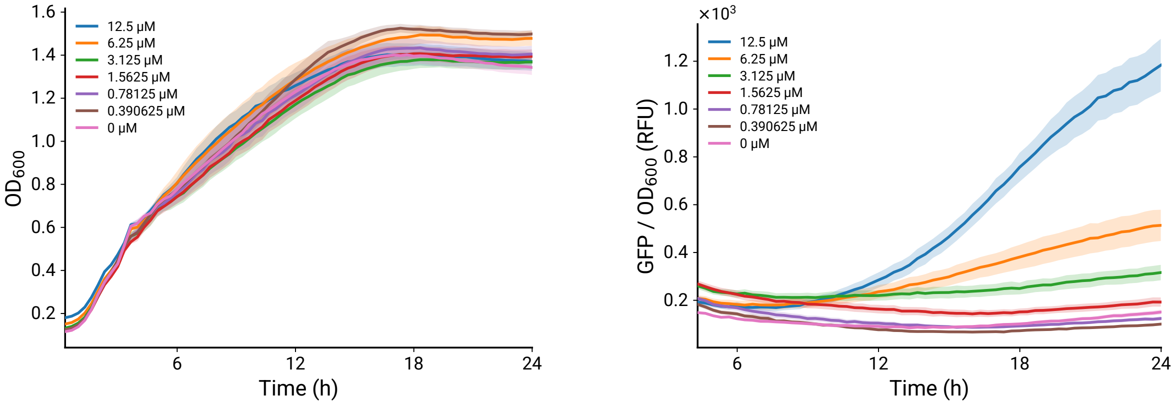



Figure S20: Low-basal (LBL) heme sensor in MG1655. On the left, OD$_{600}$: growth holds across the entire heme range, which is what controls the fluorescence series. On the right, GFP/OD$_{600}$ from 4 h.

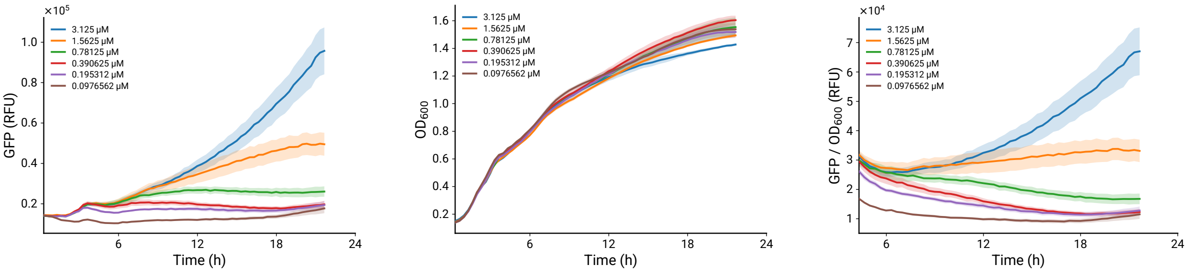



Figure S21: High-basal (HBL) heme sensor in MG1655 — raw GFP, OD$_{600}$ and GFP/OD$_{600}$. Each series opens at 3.125 µM, since the design saturates and inverts above it.

#### S3.5 The butyrate sensor: complete kinetics

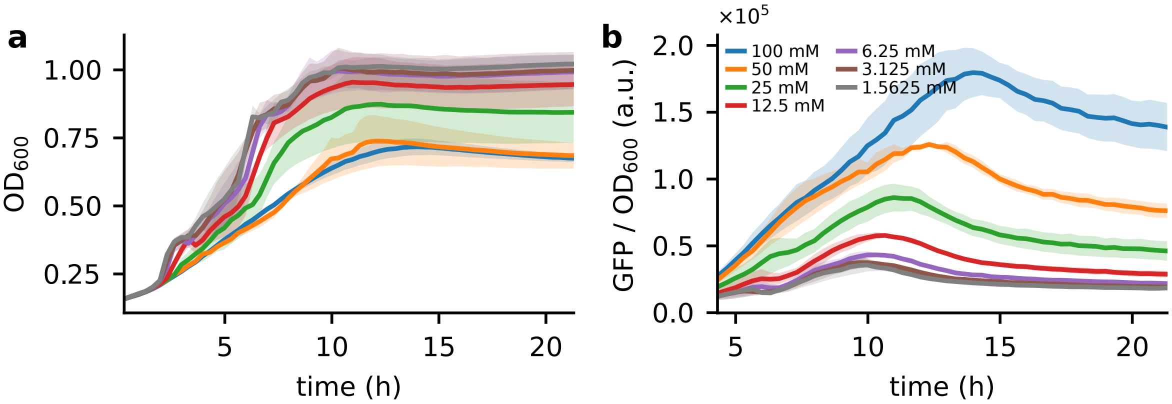



Figure S22: The butyrate sensor across the dose series, mean of three colonies with an SEM band. **(a)** Growth. **(b)** GFP/OD$_{600}$ from 4 h; OD$_{600}$ is interpolated onto the GFP grid, the two channels having been written on different read clocks.

#### S3.6 The two controller branches, fitted separately

The controller carries two sensing branches, and they correspond to the two inputs of the model in the main text: the heme branch sets the rate of CHL synthesis, and so how hard the receiver is driven, and the butyrate branch sets how the lactonase pool rises with the butyrate sensed, and so how strongly the product pulls that drive back down. Each was measured on its own, in the controller background, by replacing that branch's output gene with GFP: in one strain *cinI* is swapped for GFP, so that median GFP reports the heme-driven activity of *pL(hrtO)*; in the other *aiiA* is swapped for GFP, so that median GFP reports the butyrate-driven activity of the Lrp relay. Neither strain makes the product of the branch it reports, so each input is read without the loop closing. Both were fitted with the same Hill equation and log-space procedure used for the heme sensor, $O(x) = \rho\,[\beta + (1-\beta)x^n/(K_d^n + x^n)]$. The measured series and the fitted curves are in Fig. S23, and their parameters in Table S5.

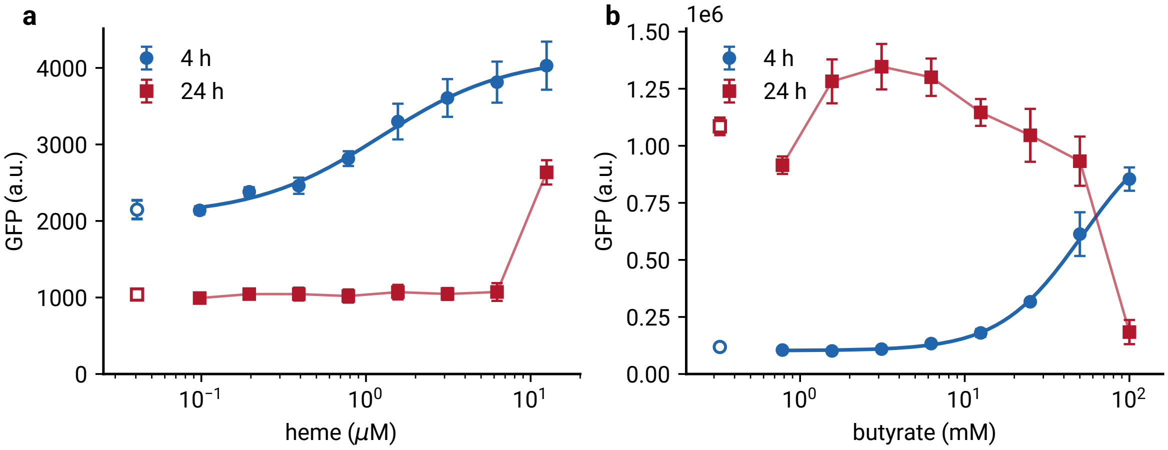



Figure S23: The two controller branches by flow cytometry, each read in the controller background with its own output gene replaced by GFP, so that median GFP is that branch's promoter activity. **(a)** The heme branch, *cinI* swapped for GFP. **(b)** The butyrate branch, *aiiA* swapped for GFP. Filled symbols are the dose series, mean ± SEM over colonies, four per dose in (a) and three in (b); open symbols at the left are the no-inducer control wells of the same plate, placed off the dose axis. The line at 4 h is the Hill fit of Table S5; at 24 h neither branch is monotonic across its series, so the points are joined and nothing is fitted. Read against those controls, both branches respond at 4 h, the heme branch 1.9× and the butyrate branch 7.2× across the series. By 24 h the butyrate reporter sits at its ceiling without any butyrate at all, $1.35 \times 10^6$ at the peak against $1.09 \times 10^6$ uninduced, and falls to $0.18 \times 10^6$ at 100 mM, which is butyrate toxicity and not the promoter; the heme branch is at its floor for every dose up to 6.25 μM and rises only at 12.5 μM. The 4 h timepoint is therefore the one that carries a dose–response, and is the one Table S5 is read from.

Table S5: Fits to the two controller branches, by flow cytometry, each read in the controller background with its own output gene replaced by GFP. ON/OFF is $1/\beta$; the operating range is the 10–90% interval of the fitted curve. Neither AiiA row is a fit: both are read from the same plate as main-text Fig. 4f, and for both the entry under ON/OFF is the span measured across the series. At 4 h the response rises without saturating, so the half-maximal point lies above the top dose of 100 mM and the Hill exponent and operating range are left out. At 24 h the reporter is saturated and its response non-monotonic at the top of the series. The series themselves are drawn in Fig. S23; the 24 h heme $K_d$ lies above the top dose of its series.

| branch (input) | host, time | $K_d$ / $EC_{50}$ | $n$ | ON/OFF | operating range |
| --- | --- | --- | --- | --- | --- |
| CinI (heme) | MG, 4 h | 1.23 μM | 1.13 | 2.0 | 0.25–5.5 μM |
| CinI (heme) | MG, 24 h | 17.5 μM | 5.64 | 12.7 | 8.2–12.2 μM |
| AiiA (butyrate) | MG, 4 h | $> 100$ mM | — | 7.2 | — |
| AiiA (butyrate) | MG, 24 h | $< 0.78$ mM | — | 1.5 | — |

#### S3.7 Chassis selection for the control layer

The receiver must be the probiotic chassis, since it is the strain intended to reach the gut. No such constraint applies to the sensing strain. Under matched conditions in LB the same butyrate-responsive sensor returns 1.7× in *E. coli* Nissle 1917, against 5.0× and 2.8× for two configurations in MG1655, and the control layer was therefore placed in MG1655.

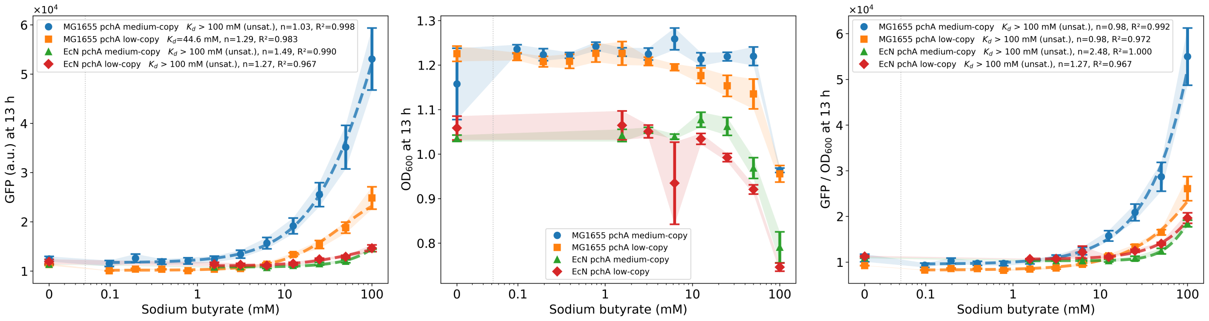


Figure S24: Sensor response in *E. coli* Nissle 1917 and MG1655, LB, over a common 13 h window. Mean ± SEM; $n = 3$ biological replicates for Nissle and $n = 4$ for MG1655.

#### S3.8 Dose–response of the consortium circuit with the sender

Both reporter experiments are open loop: the receiver reads CHL and reports through GFP instead of making butyrate, and they differ only in what the partner reads — the sender reads heme alone, the controller reads heme and butyrate. By flow cytometry the receiver separates from zero heme by 5.7× at 1:1 (Welch $p = 0.001$) and 7.4× at 1:2 ($p = 0.009$), but holds flat from 12.5 down to 0.78 μM (1.13× and 1.25×). Heme is therefore a switch over this range and never a dial: the sender saturates the receiver well below the top of the series.

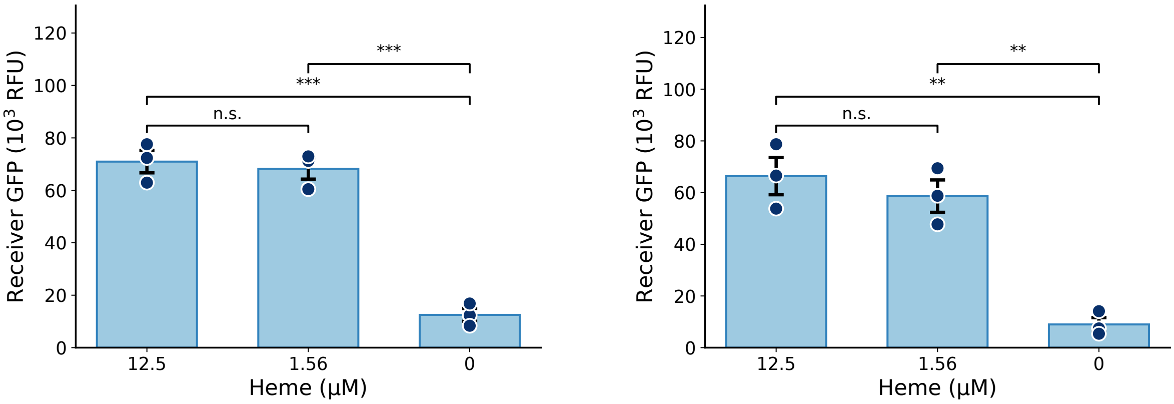


Figure S25: Receiver GFP by flow cytometry over the full heme series in the consortium circuit with the sender, at sender:receiver 1:1 (left) and 1:2 (right), three colonies apiece.

#### S3.9 Composition: the consortium does not hold its inoculation ratio

Drift is present in both consortia, runs in the same direction, and appears in every experiment. Seeded at 1:1, the controller + receiver culture takes the receiver from 48% of the population at 4 h to 12% at 12 h and around 10% at 24 h. In the sender + receiver circuit the receiver falls from 70–79% of the population to 8–12% over roughly 20 h, and does so twice within the same experiment across two serial passages (86–90% → 30–39% → 7–8%), at both seeding ratios. Reproducibility of this kind rules out an effect specific to one architecture or one starting composition. Drift is also independent of the inputs. Taken at the corners of the heme × butyrate grid without pooling over it, the controller circuit loses the receiver on the same schedule with the heme drive on and off, and with saturating butyrate and none (Fig. S26); the sender circuit does the same over its heme axis (Fig. S27). Neither input sets the composition; the seeding ratio fixes an initial condition only.

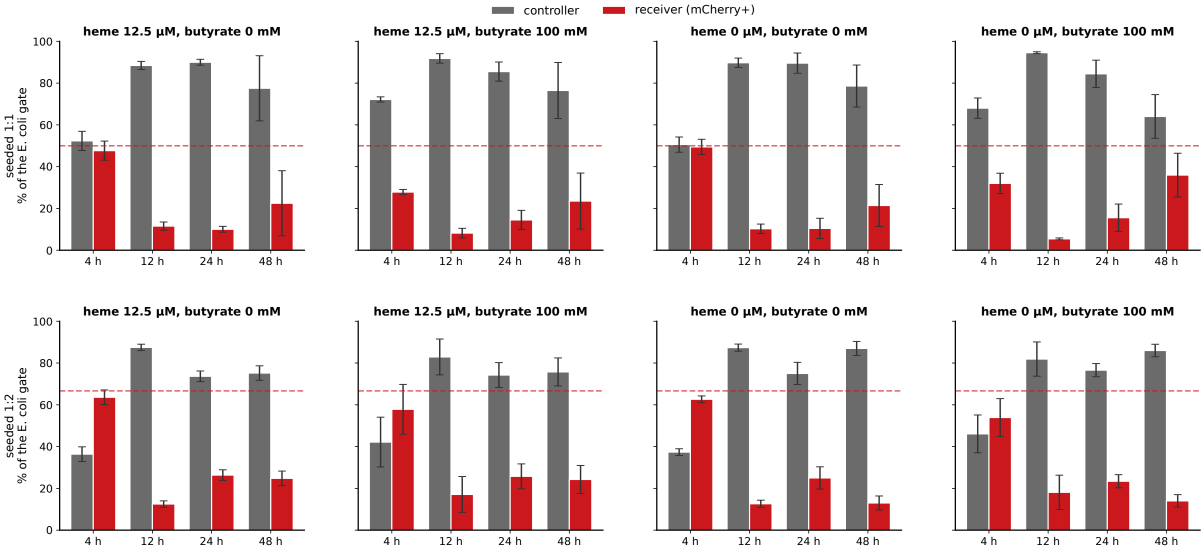


Figure S26: Realized composition of the controller + receiver circuit at the four corners of the input grid, seeded 1:1 (top) and 1:2 (bottom). Bars are the mean over biological replicates of that corner with the standard deviation; the dashed line is the seeded receiver fraction. Acquisition stopped at a fixed count of mCherry-positive events, so the fraction of the gate is the quantity measured and absolute counts are not population sizes.

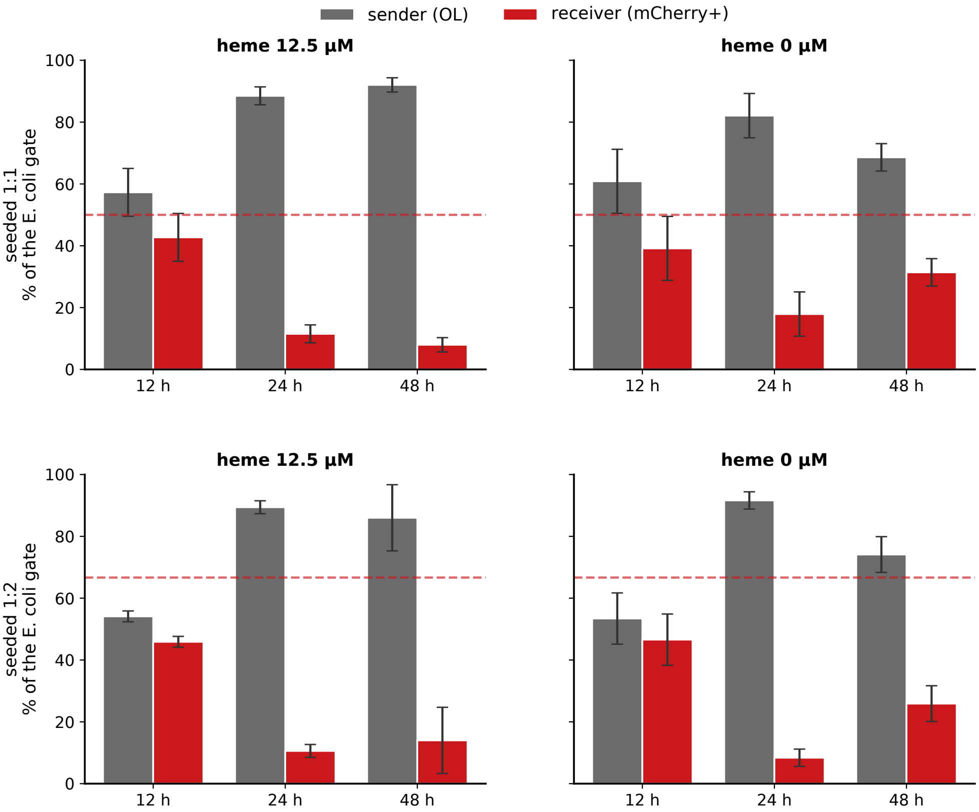


Figure S27: The same construction for the sender + receiver circuit, which has no butyrate axis, at the two ends of its heme series. The series begins at 12 h.

Seeding ratio fixes the initial composition, and the populations present when butyrate is sampled have already moved away from it: fitted against the inoculum fraction, the feedback-free open loop returns a sensitivity of 2.25 $[1.60, 3.05]$ at 24 h where it is required to return 1.

#### S3.10 Effects of metabolic burden on the two strains of the consortium

The two strains are not alike and they do not take the load alike. Over 48 h the receiver grows larger and more granular — its forward scatter climbs and its side scatter climbs further, crossing from beneath the controller's to well above it — while the controller barely changes. Each strain carries four plasmids, so the difference is expression level and not plasmid maintenance: the receiver holds constitutive mCherry, ProD-driven CinR and a high-copy pCin output. These are measurements of the reporter consortium, where the receiver carries GFP in place of the butyrate pathway, so they say nothing about the proteome of a producing strain.

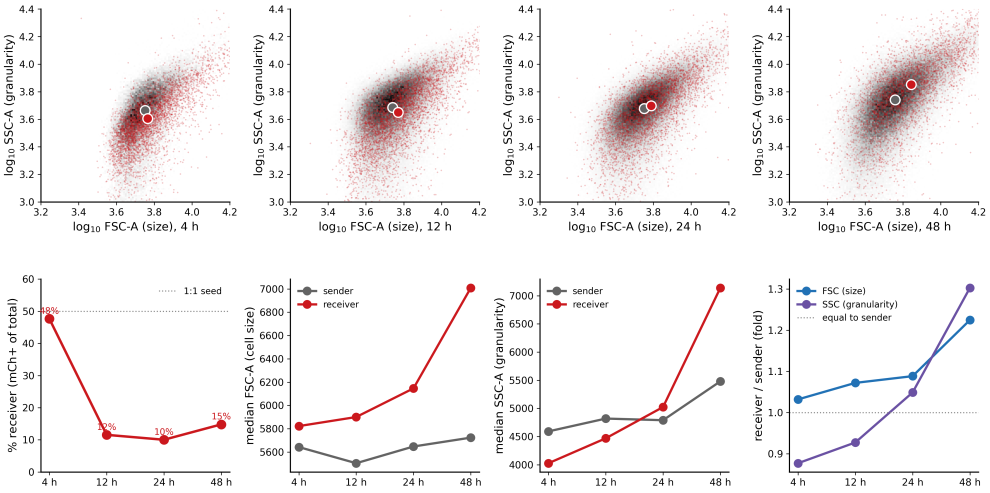


Figure S28: Controller circuit. Forward and side scatter for the two strains across 48 h, with the receiver fraction on the same timebase. Because acquisition stopped at a fixed count of mCherry-positive events, absolute event counts are not population sizes; the valid quantities are the receiver *fraction* and the per-cell scatter medians.

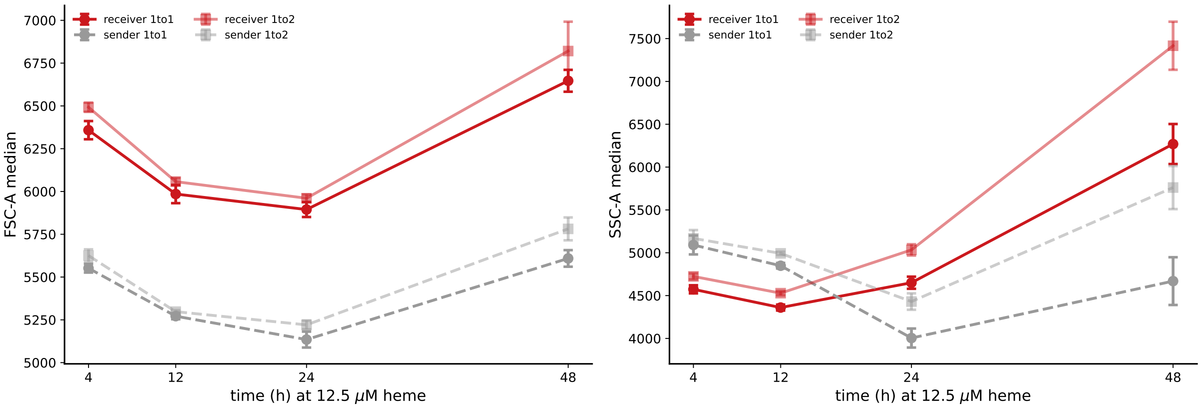


Figure S29: Sender circuit. Median forward and side scatter of receiver and sender at 12.5 μM heme across the run, at both seeding ratios. The same divergence appears without the feedback branch, so it is a property of the expression load and not of the loop.

#### S3.11 Fitting the LC–MS butyrate series

Main-text Fig. 5 draws both sensor states at every seeding ratio. Every condition is fitted twice: to the line $B = p\,t$ that the figure draws, and to the saturating form $B = B^*(1 - e^{-t/\tau})$ of Eq. (S27), which is the one the kinetics in Section S1 actually predict. The line is what the figure reports, because with three or four distinct times per condition the two cannot be told apart by fit quality; $\tau$ is given wherever the data determine it at all. Both forms are fitted through the origin. The linear coefficient $p$ is therefore the mean accumulation rate over the fitted window.

Table S6: Butyrate titers and accumulation rates drawn in main-text Fig. 5. Ratios are sender:receiver open loop and controller:receiver closed loop. The first block gives the median titer over colonies at the two late timepoints, from which the closed-versus-open suppression and the open-loop fall after 48 h are read directly; $n = 3$ colonies per condition, except the closed-loop 1:1 condition, where $n = 2$. The window is per condition: 72 h is kept where accumulation continues to that point and dropped where titers fall after 48 h. The right-hand block is the same data under the saturating form; $\tau$ is entered only where its standard error is smaller than itself, and a dash means the fit runs to the linear limit, that is, no bending is resolved inside the window. The ON/OFF column is the separation between the two sensor states at 48 h, entered on the induced row of each pair and formed as the induced median divided by the uninduced median of the same loop and seeding composition. A dagger marks a median at or below the 0.25 mM limit of quantification; at closed-loop 1:1 and 1:2 every uninduced colony lies at or below that limit, and where the uninduced median carries the dagger the limit is entered in its place, so the ON/OFF entry bounds the separation from below alone and is smaller than dividing the printed medians would give. A double dagger marks a median fixed by quantifiable colonies while one colony of three lies below the limit, which arises for the induced closed-loop 1:2 and the uninduced closed-loop 1:4 medians at 48 h and for the uninduced closed-loop 1:4 median at 72 h. Dividing the two accumulation rates $p$ of a pair gives a different quantity, fitted across the whole window and built in the closed loop from uninduced readings at or below the limit of quantification.

| | | | | titer (mM) | | | $B = p\,t$ | | $B = B^*(1 - e^{-t/\tau})$ | | |
|---|---|---|---|---|---|---|---|---|---|---|---|
| loop | seeded | heme | window | 48 h | 72 h | ON/OFF | $p$ ($\mathrm{mM\,h^{-1}}$) | $R^2$ | $B^*$ (mM) | $\tau$ (h) | $R^2$ |
| open | 1:1 | ON | 4–48 h | 5.49 | 3.87 | 4.9 | $0.1184 \pm 0.0084$ | 0.89 | — | — | — |
| open | 1:2 | ON | 4–48 h | 9.23 | 1.80 | 3.7 | $0.2029 \pm 0.0138$ | 0.89 | $12.6 \pm 3.5$ | $37 \pm 18$ | 0.94 |
| open | 1:1 | OFF | 4–48 h | 1.13 | 0.41 | — | $0.0278 \pm 0.0025$ | 0.82 | $1.52 \pm 0.41$ | $29 \pm 15$ | 0.90 |
| open | 1:2 | OFF | 4–48 h | 2.47 | $0.21^{\dagger}$ | — | $0.0575 \pm 0.0044$ | 0.87 | $3.29 \pm 0.77$ | $32 \pm 14$ | 0.94 |
| closed | 1:1 | ON | 4–48 h | 0.87 | 0.45 | $\geq 3.5$ | $0.0156 \pm 0.0027$ | 0.76 | — | — | — |
| closed | 1:2 | ON | 4–48 h | $1.27^{\ddagger}$ | 1.32 | $\geq 5.1$ | $0.0209 \pm 0.0058$ | 0.37 | — | — | — |
| closed | 1:4 | ON | 4–72 h | 2.82 | 4.11 | 6.9 | $0.0526 \pm 0.0065$ | 0.59 | $4.11 \pm 1.81$ | $41 \pm 36$ | 0.66 |
| closed | 1:8 | ON | 4–72 h | 5.34 | 6.07 | 5.5 | $0.0821 \pm 0.0094$ | 0.64 | $6.82 \pm 3.27$ | $47 \pm 42$ | 0.70 |
| closed | 1:1 | OFF | 4–48 h | $0.19^{\dagger}$ | $0.10^{\dagger}$ | — | $0.0033 \pm 0.0006$ | 0.74 | — | — | — |
| closed | 1:2 | OFF | 4–48 h | $0.13^{\dagger}$ | $0.15^{\dagger}$ | — | $0.0021 \pm 0.0005$ | 0.55 | — | — | — |
| closed | 1:4 | OFF | 4–72 h | $0.41^{\ddagger}$ | $0.53^{\ddagger}$ | — | $0.0075 \pm 0.0010$ | 0.62 | — | — | — |
| closed | 1:8 | OFF | 4–72 h | 0.97 | 1.23 | — | $0.0179 \pm 0.0014$ | 0.83 | — | — | — |

**Only 1:1 and 1:2 have open-loop controls.** That limits the closed-versus-open comparison to those two ratios; the four-ratio series exists for the closed loop only, so the 6.9- and 5.5-fold at 1:4 and 1:8 are closed-loop determinations with no matched open-loop value.

#### S3.12 The open-loop transfer function, measured against the sender:receiver ratio

Eq. (S18) makes the sender enter the open loop through one saturating factor, $\mu N_1/(\mu N_1 + \delta_C K_C)$, and the receiver as a plain multiplier. We measured that shape in a two-member consortium built for the purpose.

The signal is AHL, 3-oxo-C6-HSL, made by LuxI and read by LuxR at the wild-type *lux* promoter, instead of the CHL of the therapeutic circuit. Both strains are *E. coli* DH10$\beta$. Neither carries a lactonase, so the loop is open. Each carries three plasmids, matched plasmid for plasmid across the two: the sender has ProD–*luxI* on the medium-copy and pTetO–mTagBFP2 on the CDF, the receiver has P*lux*–GFP with ProD–LuxR on the low-copy and ProD–mCherry on the CDF, and the remaining plasmid is empty in each. The constitutive markers let both populations be counted and the output read per receiver cell in one measurement.

Two experiments were run side by side on one plate, differing only in what was held fixed at inoculation: in the first the receiver was constant and the sender stepped, in the second the sender was constant and the receiver stepped. Sixteen ratios each, three sender colonies per ratio, read by flow cytometry. By the time of reading neither held its seeded ratio — in the second the sender still moved about 470-fold and the receiver 116-fold — so the two arrive at the same realized ladder and agree throughout, and the seeded ratios label the cultures at $t = 0$ only. For each experiment 3 biological sender replicates were used.

Output per receiver cell holds at the un-induced level across the lowest ratios, rises twenty-seven-fold and saturates, with half-maximal output near one sender per twenty receivers (Fig. S30). Fitting Eq. (S18) to the ninety-two wells with a detected sender on $\log_{10}$ of the readout gives $K = \delta_C K_C/\mu = 47$ cells $\mu L^{-1}$, $R^2 = 0.74$ per receiver cell and 0.85 on the total. The expression carries no basal term and so cannot reach the un-induced wells, which read 4347 against 4224 for the un-induced monoculture; adding a floor raises the per-cell fit to $R^2 = 0.83$ and moves $K$ to 105 cells $\mu L^{-1}$, so the quoted $K$ is a lower bound.

Above roughly one sender per receiver the output falls away from the fitted curve, 3.8-fold across the five highest ratios. That is a loss of expression capacity and not of signal: the constitutive mCherry falls 3.5-fold over the same wells and starts falling one ratio before GFP peaks, so their ratio falls only 1.7-fold and the receivers stay switched on, 81% against 94% at the peak. Sender events in the receiver gate are too rare to account for it, and saturating signal given to a receiver monoculture raises the constitutive marker instead of lowering it. In Eq. (S18) $\bar{\kappa}$ is a constant of the strain, whereas it follows the cell's growth state, which the community sets in a co-culture at carrying capacity. Dividing the output by the constitutive marker removes the dependence and leaves the bracket, and Eq. (S18) then covers all sixteen ratios with the turnover largely gone (Fig. S30d):

| readout | $K$ (cells $\mu L^{-1}$) | $R^2$ | $R^2$ with a basal level |
| --- | --- | --- | --- |
| GFP per receiver cell | 47.2 | 0.736 | 0.827 |
| GFP / mCherry | 115.6 | 0.867 | 0.944 |

with the exponent held at one throughout; freeing it carries the corrected fit to $R^2 = 0.963$ at an exponent of 1.71.

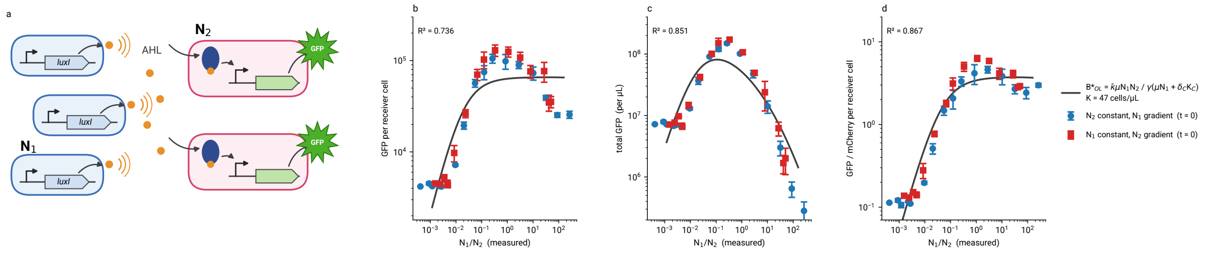


Figure S30: **The open-loop transfer function against the measured sender:receiver ratio.** **(a)** The circuit. The sender carries *luxI* and a constitutive BFP, the receiver a LuxR-driven GFP and a constitutive mCherry; no lactonase is present, so the loop is open. **(b)** GFP per receiver cell and **(c)** total GFP per microliter, against the measured $N_1/N_2$. Sixteen inoculation ratios, three sender colonies each; points are means over colonies, bars their standard error. Blue and red are the two inoculation schemes, receiver held constant with the sender stepped and the converse, which describe the cultures at $t = 0$. Curves are Eq. (S18) fitted to the ninety-two wells with a detected sender, the four wells with no sender detected being undefined on a logarithmic axis. **(d)** The per-receiver readout divided by each cell's own constitutive mCherry, which takes out the receiver's expression capacity and leaves the bracket: the turnover of **(b)** largely goes, the fit carries from $R^2 = 0.74$ to $0.87$ and $K$ moves from 47 to 116 cells $\mu L^{-1}$. Readouts are medians over mCherry-positive, BFP-negative single cells. n=3 biological sender replicates were used, and the receiver was a single colony. The data of n=3 shown as mean+SEM

### S4 Strains

Strain designations follow the laboratory series, one deletion at a time from the parental Nissle 1917 isolate: NOM001 carries $\Delta$*frdA*, and *ldhA*, *adhE* and *pta* follow in that order, so that NOM005 has removed all four fermentation routes competing with butyrate for acetyl-CoA. NOM006 adds the genomic TetR cassette that the first-generation receiver needs. Nissle 1917 is a wild-type isolate and not a laboratory strain, so it carries no auxotrophies or selectable markers, and its two cryptic plasmids are present in every derivative below.

| Strain | Background | Genotype |
| --- | --- | --- |
| *Cloning hosts* | | |
| DH10$\beta$ | K-12 | *araD*139 Δ(*ara-leu*)7697 *fhuA* *lacX*74 *galK* ($\phi$80 Δ(*lacZ*)M15) *mcrA* *galU* *recA*1 *endA*1 *nupG* *rpsL* ($Str^{R}$) Δ(*mrr-hsd*RMS-*mcr*BC) |
| DH5$\alpha$ | K-12 | *fhuA*2::IS2 Δ(*mmuP-mhpD*)169 Δ*phoA*8 *glnX*44 $\phi$80d[Δ*lacZ*58(M15)] *rfbD*1 *gyrA*96 *luxS*11 *recA*1 *endA*1 *rph*WT *thiE*1 *hsdR*17 |
| *Control-layer chassis* | | |
| MG1655 | K-12 | $F^{-}$ $\lambda^{-}$ $ilvG^{-}$ *rfb*-50 *rph*-1 |
| *Producer and receiver chassis* | | |
| Nissle 1917 | — | Wild-type isolate. No auxotrophic or antibiotic markers. |
| NOM001 | Nissle 1917 | Δ*frdA* |
| NOM002 | NOM001 | Δ*frdA* Δ*ldhA* |
| NOM003 | NOM002 | Δ*frdA* Δ*ldhA* Δ*adhE* |
| NOM005 | NOM003 | Δ*frdA* Δ*ldhA* Δ*adhE* Δ*pta* |
| NOM006 | NOM005 | Δ*frdA* Δ*ldhA* Δ*adhE* Δ*pta* Δ*mgsA*::pTetO(LBL)–TetR |

Table S7: Genotypes of the *E. coli* strains used in this study. The four deletions in NOM005 close the succinate, lactate, ethanol and acetate branches, leaving butyrate as the dominant fermentative outlet; all were made by the CRISPR/Cas9 route of Bai and Mansell [20]. The genomic TetR cassette of NOM006 is required only by the first-generation receiver, which is why the second generation reverts to NOM005.

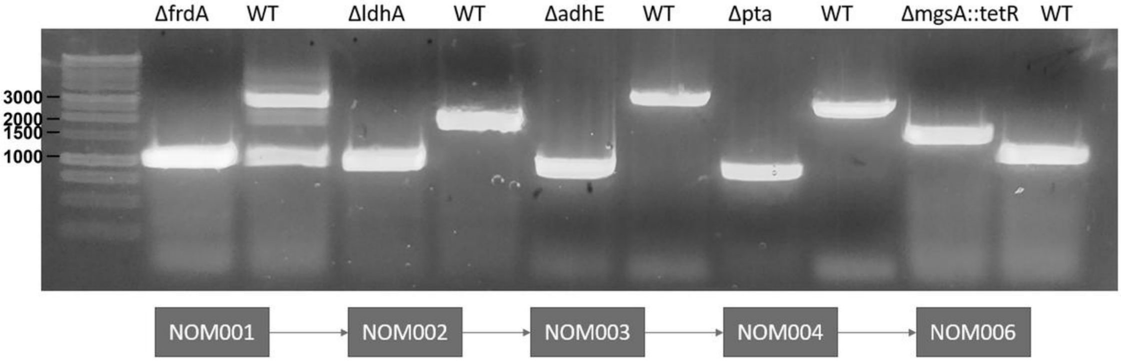


Figure S31: Colony PCR screen of the five genome edits, in the order they were made. Each edited locus is run beside the wild-type product. Every deletion leaves a band of about 1000 bp against a longer wild-type product, and the Δ*mgsA*::pTetO(LBL)–TetR knock-in runs the other way, longer than wild-type *mgsA*. The strain after each round is named below the lanes: NOM001 to NOM003, then NOM004 and NOM006. NOM004 is the quadruple-deletion strain still carrying the pCas9 plasmid; curing that plasmid gives NOM005, which is the strain used throughout this work and listed in Table S7. The first lane is a 1 kb ladder, with sizes in bp marked at the left. Image converted to grayscale.

### S5 Plasmids and design combinations

Table S8: Plasmid combinations behind each design, and the strain each was measured in. Copy number is carried by the origin: ColE1 high, p15A medium, pSC101 low. Two plasmids use a fourth origin, CloDF13. Combinations are completed with empty backbones so that every strain carries the same number of plasmids, which keeps the metabolic load comparable across designs. The four fermentation deletions were made one round at a time, in the order *frdA*, *ldhA*, *adhE*, *pta*, so NOM001 to NOM003 are the intermediate strains between wild-type Nissle 1917 and NOM005; each round used its own guide and was cured before the next. Both butyrate-sensor configurations were read in MG1655 and in wild-type Nissle 1917, which is the comparison that decided the chassis of the control layer. The four $P_{\text{cin}}$ variants carried forward are members of the library of Li and colleagues [19], listed here with the *cin*-box triplet that names each one and the plasmid stock it was read from, since the names used in this work are not those of the original report. Each was read on its own, every variant carrying its own CinR. The maps of all plasmids follow.

| design | plasmids | strain | figure |
| --- | --- | --- | --- |
| *Butyrate production* | | | |
| BP Gen-1 | VK123, VK103, VK154 | NOM006 | Fig. 2a,b |
| BP Gen-2 | VK217, VK222, VK221 | NOM005 | Fig. 2c,e |
| *Control layer, characterized separately* | | | |
| pCin promoter library | VK42 (WT, *cin* box GGG); VK61 (mut2, ACG); VK76 (mut21, GAT); VK77 (LBL, CTC) | MG1655 | Fig. 2d,f |
| Heme sensor 1 (LBL) | VK22, VK194, VK199 | MG1655 | Fig. 4a,b,c |
| Heme sensor 2 (HBL) | VK22, VK193, VK199 | MG1655 | Fig. 4c |
| Butyrate sensor 1, *pchA* medium copy | VK13, VK139, VK99 | MG1655, Nissle 1917 | Fig. 4d,e,f |
| Butyrate sensor 2, *pchA* low copy | VK10, VK13, VK114 | MG1655, Nissle 1917 | Fig. 4d |
| *Assembled consortium* | | | |
| Controller | VK231, VK207, VK235, VK232 | MG1655 | Fig. 4g,h |
| Receiver | VK166, VK86, VK152 | NOM005 | Fig. 4h |
| Sender, open loop | VK194, VK207, VK13 | MG1655 | Fig. 5a,b |
| Controller, closed loop | VK231, VK235, VK207 | MG1655 | Fig. 5c,d |
| Butyrate receiver | VK217, VK222, VK221 | NOM005 | Fig. 5b,d |
| Branch strength 1 (heme) | VK208, VK235, VK231 | MG1655 | Fig. S23a |
| Branch strength 2 (butyrate) | VK270, VK231, VK207 | MG1655 | Fig. S23b |

The receiver additionally carries VK227 (ProD–mCherry) where the two strains must be separated by flow cytometry.

Table S9: Primers used in this study.

| primer | name | nt | sequence ($5' \rightarrow 3'$) |
| --- | --- | --- | --- |
| *frdA deletion* | | | |
| CP1 | SpeI-gRNA-down-frdA-f | 50 | ATC GAC TAG TAA ATG ACC CAA CTG GAA CTG GTT TTA GAG CTA GAA ATA GC |
| CP2 | frdA-L-up | 22 | ACT GGT GAT ACT TCG CCA TCT G |

| primer | name | nt | sequence ($5' \rightarrow 3'$) |
| --- | --- | --- | --- |
| CP3 | frdA-L-down | 42 | ATC GCA CTA ATC TCA AAA GTA TAC CGG TGG CGA AGC GGA TGC |
| CP4 | frdA-R-up | 44 | CTG CAT CCG CTT CGC CAC CGG TAT ACT TTT GAG ATT AGT GCG AT |
| CP5 | frdA-R-down | 21 | AGT TAG GAA TGG ATG CGC TCG |
| *ldhA deletion* | | | |
| CP6 | SpeI-gRNA-down-ldhA-f | 50 | ATC GAC TAG TAA AAC CGC TAA AAC TGC CAA GTT TTA GAG CTA GAA ATA GC |
| CP7 | ldhA-L-up | 20 | ATC ATA CGG GTC ATT GCC AG |
| CP8 | ldhA-L-down | 40 | GTC CTT TGG CTT TGA GCT GGA TTC CTG ACA GCA GAA GCT C |
| CP9 | ldhA-R-up | 40 | GAG CTT CTG CTG TCA GGA ATC CAG CTC AAA GCC AAA GGA C |
| CP10 | ldhA-R-down | 20 | CCC ACC AGA TAA CGG AGA TC |
| *adhE deletion* | | | |
| CP11 | SpeI-gRNA-down-adhE-f | 50 | ATC GAC TAG TGA CTC TGG GTT GTG GTT CCT GTT TTA GAG CTA GAA ATA GC |
| CP12 | adhE-L-up | 18 | GTC TGA ATA ACG GCA CTG |
| CP13 | adhE-L-down | 40 | CAC TCA AGA GCA AGT AGA CAC TAC GGT CGT GAT TAT GTA G |
| CP14 | adhE-R-up | 40 | CTA CAT AAT CAC GAC CGT AGT GTC TAC TTG CTC TTG AGT G |
| CP15 | adhE-R-down | 18 | AAG ACG CGC TGA CAA TAC |
| *pta deletion* | | | |
| CP16 | SpeI-gRNA-down-pta-f | 49 | ATC GAC TAG TAC GAT AGT CGT AGT CTG ATC GTT TTA GAG CTA GAA ATA G |
| CP17 | pta-L-up | 20 | ACT ACG CGA CGA AAG AAG AC |
| CP18 | pta-L-down | 39 | GTT AAC CGG CTT GCG CAT AAA CGC CTT TGC GTT CCA TTG |
| CP19 | pta-R-up | 39 | CAA TGG AAC GCA AAG GCG TTT ATG CGC AAG CCG GTT AAC |
| CP20 | pta-R-down | 20 | CAG AAT GCG AAA TGA GTG TG |
| *mgsA replacement, genomic $P_{tetO}$(LBL)–TetR* | | | |
| CP21 | mgsA-L-up | 18 | CAACACGCTGGCCGAAGT |
| CP22 | pteto(LBL)-mgsA-L-down | 54 | ATCACTGATAGGGAGGTCAGTGCGTCCTGCTGAAAAATCCAGTCGCCGCATTTC |
| CP23 | pteto(LBL)-mgsA-L-up | 53 | TCGTTGAAATGCGGCGACTGGATTTTTCAGCAGGACGCACTGACCTCCCTATC |
| CP24 | mgsA-R-down | 19 | CTCGCCATTACCTCAACTG |
| CP25 | donor-mgsA-R-up | 57 | tgttgtttgtcggtgaacgctctcctgagtaggacaaatCGTTCCACCCAGCTCATC |
| CP26 | donor-r | 46 | AATGCTGATGAGCTGGGTGGAACGatttgtcctactcaggagagcg |
| CP27 | SpeI-gRNA-down-mgsA-f | 50 | ATCGACTAGTAACGTCAACGCGATGTTGAGGTTTTAGAGCTAGAAATAGC |
| CP28 | mr387-hcn-r | 38 | GCTGATGAGCTGGGTGGAACGctcgccgcagccgaacg |
| CP29 | rightGenome-f | 46 | ctagacctaggcgttcggctgcggcgagCGTTCCACCCAGCTCATC |
| CP30 | L-large-f | 29 | CAACACGCTGGCCGAAGTTGCAAATCGAC |
| CP31 | R-large-r | 31 | CTCGCCATTACCTCAACTGCAAAAACGATTG |
| CP32 | TetR-right-r | 47 | CTGATGAGCTGGGTGGAACGttaggacccactttcacatttaagttg |
| CP33 | right-TetR-f | 49 | TTAAATGTGAAAGTGGGTCCTAACGTTCCACCCAGCTCATCAGCATTTG |

### Plasmid maps

#### Producer — BP Gen-1

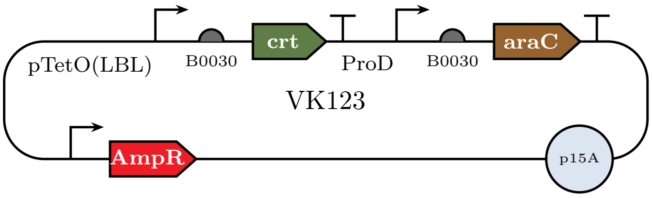


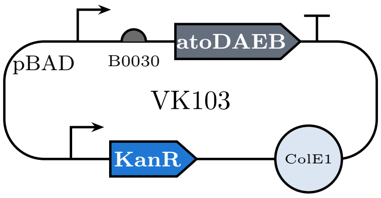


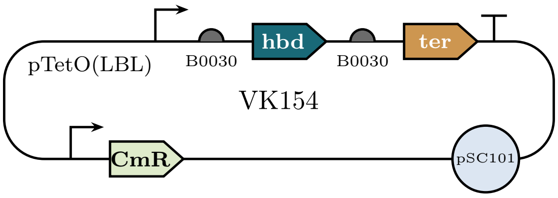


#### Producer — BP Gen-2

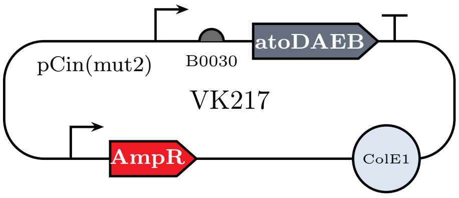


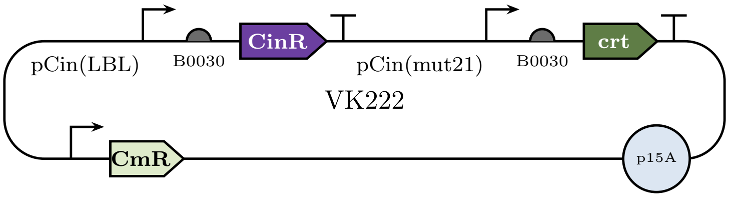


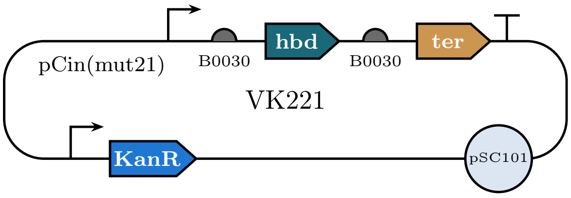


#### pCin promoter library

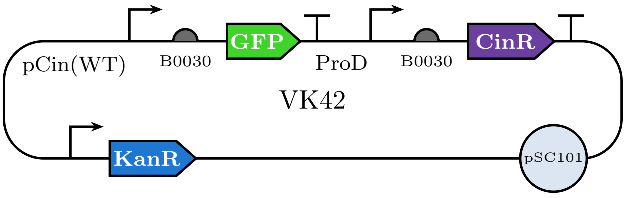


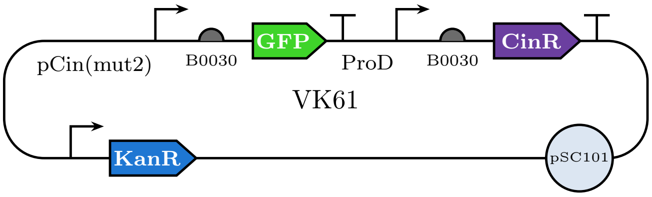


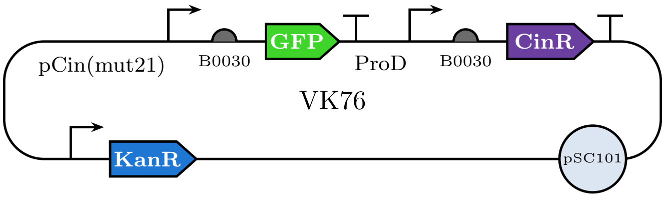

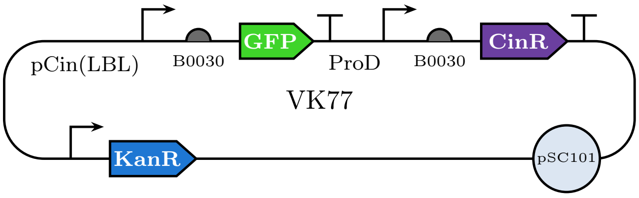


#### Butyrate sensor 1

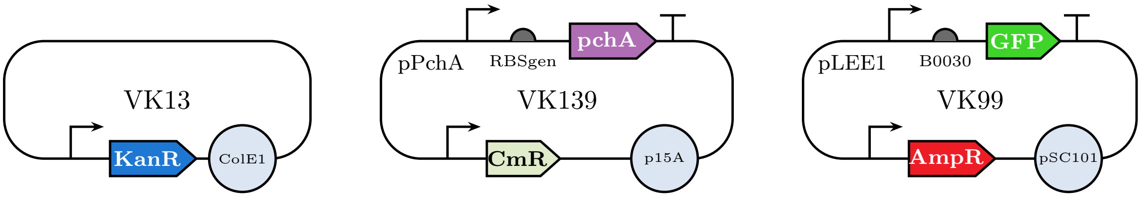


#### Butyrate sensor 2

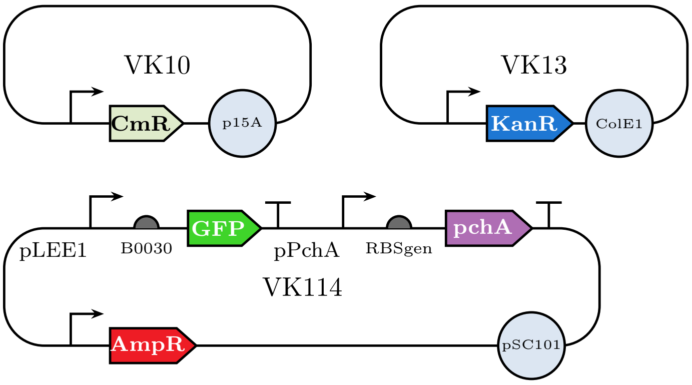


#### Heme sensor 1 (LBL)

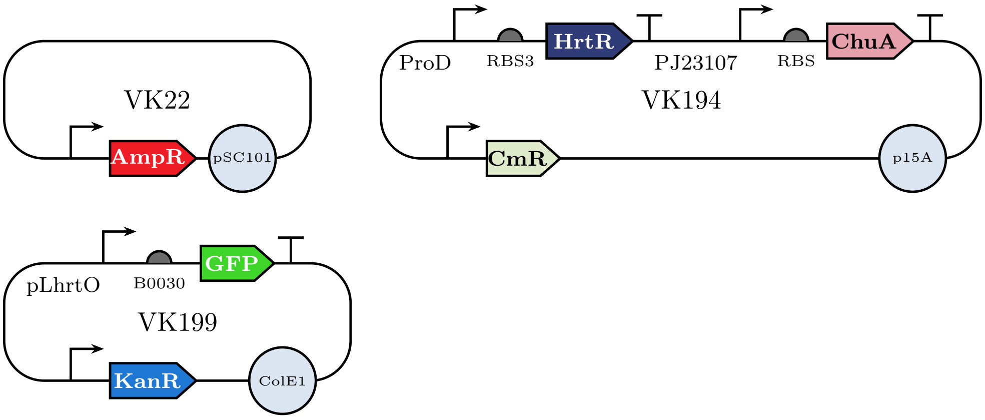


#### Heme sensor 2 (HBL)

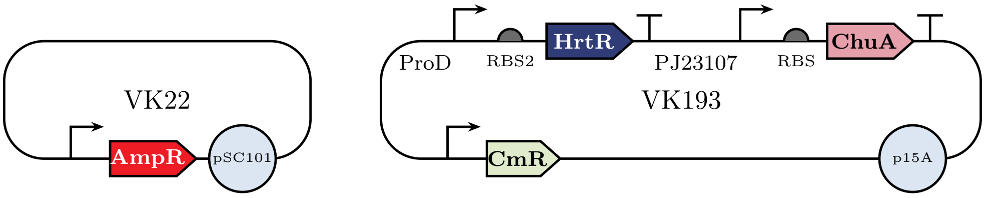

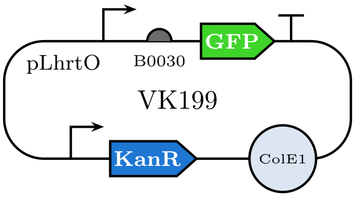


#### Assembled controller

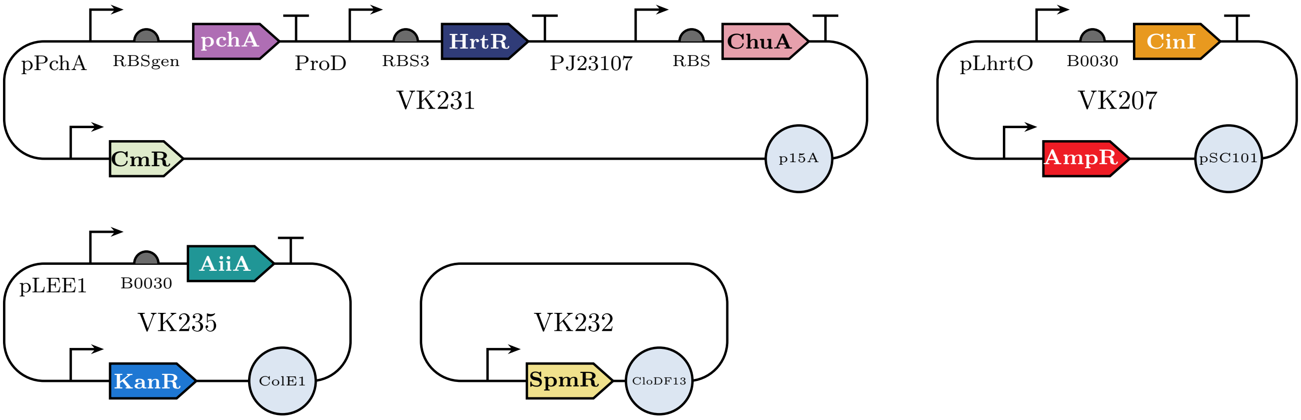


#### Branch strength 1 (heme)

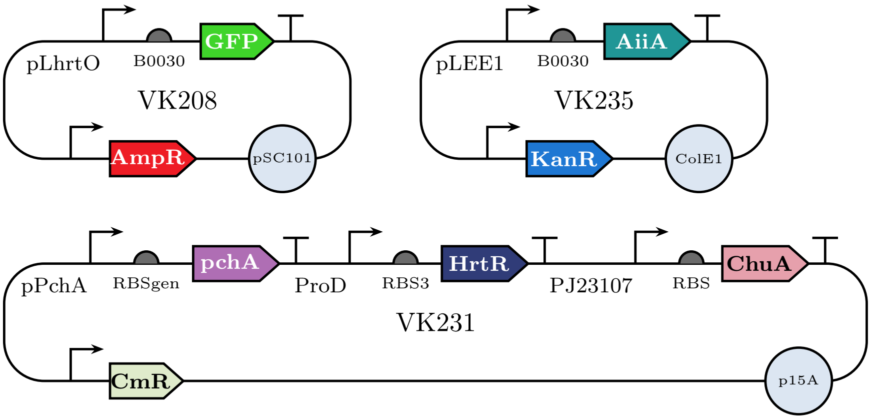


#### Branch strength 2 (butyrate)

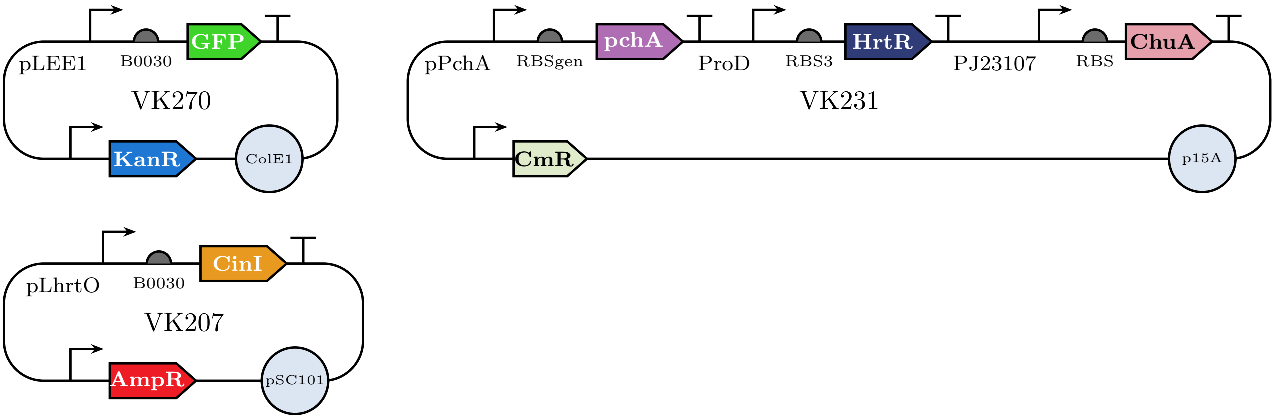

##### Receiver

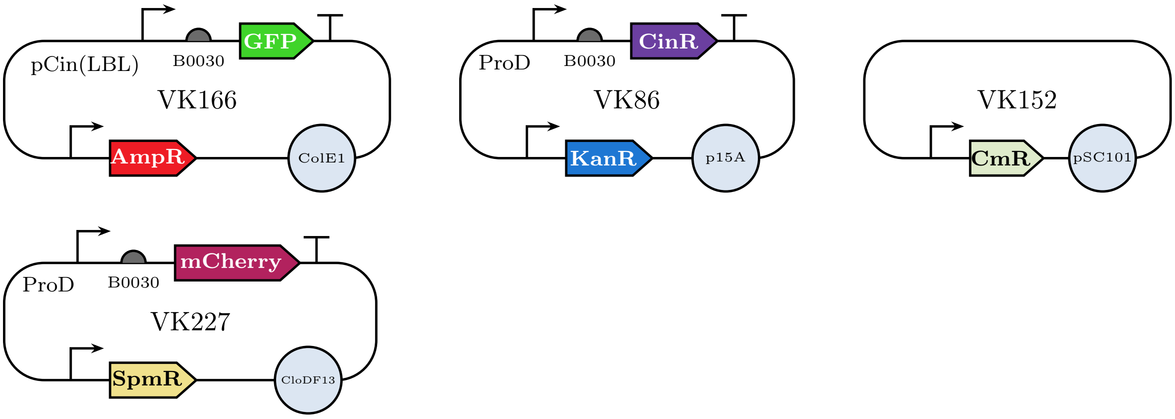


##### Genome editing

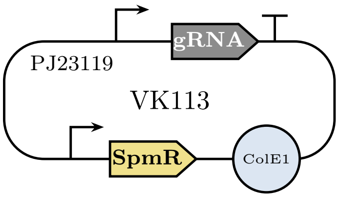


#### References


[1] Alon U. *An Introduction to Systems Biology: Design Principles of Biological Circuits*, 2nd ed. Chapman and Hall/CRC, 2019.

[2] Rosenfeld N, Elowitz MB, Alon U. Negative autoregulation speeds the response times of transcription networks. *J Mol Biol* 2002;323:785–793.

[3] Cunningham L, Gruer MJ, Guest JR. Transcriptional regulation of the aconitase genes (*acnA* and *acnB*) of *Escherichia coli*. *Microbiology* 1997;143:3795. doi:10.1099/00221287-143-12-3795

[4] Varghese S, Tang Y, Imlay JA. Contrasting sensitivities of *Escherichia coli* aconitases A and B to oxidation and iron depletion. *J Bacteriol* 2003;185:221–230.

[5] Wissenbach U, Six S, Bongaerts J, Ternes D, Steinwachs S, Unden G. A third periplasmic transport system for L-arginine in *Escherichia coli*: molecular characterization of the *artPIQMJ* genes, arginine binding and transport. *Mol Microbiol* 1995;17:675.

[6] Bervoets I, Van Brempt M, Van Nerom K, Van Hove B, Maertens J, De Mey M, Charlier D. Competitive repression of the *artPIQM* operon for arginine and ornithine transport by arginine repressor and leucine-responsive regulatory protein in *Escherichia coli*. *Front Microbiol* 2019;10:1563.

[7] Lin J, Smith MP, Chapin KC, Baik HS, Bennett GN, Foster JW. Mechanisms of acid resistance in enterohemorrhagic *Escherichia coli*. *Appl Environ Microbiol* 1996;62:3094–3100.

[8] Richard HT, Foster JW. Acid resistance in *Escherichia coli*. *Adv Appl Microbiol* 2003;52:167–186.

[9] Jovanovic G, Lloyd LJ, Stumpf MPH, Mayhew AJ, Buck M. Induction and function of the phage shock protein extracytoplasmic stress response in *Escherichia coli*. *J Biol Chem* 2006;281:21147.

[10] Zhang XS, García-Contreras R, Wood TK. YcfR (BhsA) influences *Escherichia coli* biofilm formation through stress response and surface hydrophobicity. *J Bacteriol* 2007;189:3051–3062.

[11] Pesavento C, Becker G, Sommerfeldt N, Possling A, Tschowri N, Mehlis A, Hengge R. Inverse regulatory coordination of motility and curli-mediated adhesion in *Escherichia coli*. *Genes Dev* 2008;22:2434–2446.

[12] Ogasawara H, Yamamoto K, Ishihama A. Role of the biofilm master regulator CsgD in cross-regulation between biofilm formation and flagellar synthesis. *J Bacteriol* 2011;193:2587–2597.

[13] Wada A, Yamazaki Y, Fujita N, Ishihama A. Structure and probable genetic location of a “ribosome modulation factor” associated with 100S ribosomes in stationary-phase *Escherichia coli* cells. *Proc Natl Acad Sci USA* 1990;87:2657.

[14] Polikanov YS, Blaha GM, Steitz TA. How hibernation factors RMF, HPF, and YfiA turn off protein synthesis. *Science* 2012;336. doi:10.1126/science.1218538

[15] Fitzgerald DM, Bonocora RP, Wade JT. Comprehensive mapping of the *Escherichia coli* flagellar regulatory network. *PLoS Genet* 2014;10:e1004649.

[16] Gegner JA, Graham DR, Roth AF, Dahlquist FW. Assembly of an MCP receptor, CheW, and kinase CheA complex in the bacterial chemotaxis signal transduction pathway. *Cell* 1992;70. doi:10.1016/0092-8674(92)90247-A

[17] Levit MN, Grebe TW, Stock JB. Organization of the receptor-kinase signaling array that regulates *Escherichia coli* chemotaxis. *J Biol Chem* 2002;277. doi:10.1074/jbc.M204317200

[18] Klemm P, Schembri MA. Type 1 fimbriae, curli, and antigen 43: adhesion, colonization, and biofilm formation. *EcoSal Plus* 2004;1. doi:10.1128/ecosalplus.8.3.2.6

[19] Li X, Rizik L, Kravchik V, Khoury M, Korin N, Daniel R. Synthetic neural-like computing in microbial consortia for pattern recognition. *Nat Commun* 2021;12:3139.

[20] Bai Y, Mansell TJ. Production and sensing of butyrate in a probiotic *Escherichia coli* strain. *Int J Mol Sci* 2020;21:3615.
